# Single-cell transcriptomics of stem cell-derived human neurons reveals critical developmental timepoints for brain diseases

**DOI:** 10.64898/2026.12.03.765567

**Authors:** Nour Assaf, Adithi Sundaresh, Riina Lampela, Zeinab Shadman, Sebastian S. Gerety, Pau Puigdevall, Helena Kilpinen

## Abstract

Neurons derived from induced pluripotent stem cells (iPSCs) are widely used to study genetic risk factors of brain disorders. However, protocols to differentiate them vary considerably, and it is not known which cell types and developmental stages of these models best capture the genetic risk of a particular trait. We performed a systematic benchmarking of cortical and midbrain neurons cultured in 2D and 3D against primary neurons from the fetal brain by constructing a transcriptomic atlas of 2.90 million uniformly processed single cells. The *in vitro*-derived cell types recapitulated fetal developmental trajectories and were most similar to the first-trimester fetal brain irrespective of 2D or 3D origin. No significant difference in transcriptomic fidelity was detected among age-matched cultures. Heritability partitioning of 29 common brain-related traits across the cell types in the atlas revealed comparable enrichment of genetic risk in neuronal cells *in vitro* and *in vivo*, with post-mitotic excitatory and inhibitory neurons in both 2D and 3D capturing most signal overall. By resolving heritability across the developmental trajectories of the cells, we identified specific timepoints and cellular states across multiple *in vitro* differentiation systems where genetic risk of brain disorders is most likely to have an effect. Together, these results highlight that the genetic risk of brain disorders is dynamic and context-specific and confirm the ability of both 2D and 3D differentiation systems to produce these dynamic cellular states.

## Introduction

Understanding the cellular basis of brain diseases requires experimental models that faithfully recapitulate the cell type diversity, developmental trajectories, and gene-regulatory programs of the developing brain. Human induced pluripotent stem cells (iPSCs) have made it possible to generate neural-like cells that retain the genetic background of the donor [1], enabling the study of neurodevelopment and disease-associated variants in controlled settings. Differentiation protocols can now produce a range of neuronal subtypes [2], in formats ranging from 2D cultures to 3D organoids [3] and assembloids [4]. For disease modelling, however, the key question is when 2D cultures are enough to capture disease-relevant biology, and when the added complexity of 3D systems becomes necessary [5].

Two-dimensional monolayers (2D) and three-dimensional organoids (3D) represent the two main culture systems in iPSC-based neural modeling, each with distinct strengths and constraints. Monolayer protocols efficiently generate target populations such as cortical excitatory neurons offering scalability and high purity. Yet they lack the spatial organization of the developing brain [6]. Organoids self-organize into layered structures, support a broader diversity of cell types, and can exhibit functional properties such as oscillatory network activity [7], [8]. However, organoids are also variable across and within protocols, and can show impaired molecular subtype specification and ectopic stress pathway activation relative to primary fetal tissue [9], [10]. Critically, many of these limitations including variable cell fate output, incomplete maturation, and sensitivity to endogenous signaling differences between cell lines [11] are not specific to 3D systems but are shared across culture formats. Whether the added structural complexity of 3D systems justifies the increased variability and technical burden, or whether 2D models, when well annotated and temporally resolved, offer a more interpretable and scalable platform for developmental and disease modeling, remains an open question.

Single-cell transcriptomics has enabled increasingly detailed benchmarking of *in vitro* models against the developing human brain. Comparative studies have shown that organoids recapitulate broad cortical cell classes and conserved gene coexpression programs, while also revealing protocol-specific divergences in developmental timing and cellular fidelity [10], [12], [13], [14]. It is also clear that iPSC-derived neuronal cells correspond to immature, prenatal-like stages as 2D cultures generally resemble first-trimester fetal brain [11], whereas organoids cultured long-term can reach mid-fetal transcriptomic profiles [15], [16]. These studies have established how individual protocols recapitulate fetal development, but do not resolve when 2D cultures capture the same disease-relevant cell types and developmental states as 3D organoids. Addressing this question requires a unified comparison of both culture formats against a shared fetal reference.

An additional unresolved question is whether *in vitro* culture format affects the extent to which disease-relevant biology is captured. Genome-wide association studies (GWAS) have linked hundreds of genomic loci to brain-related disorders, including schizophrenia, bipolar disorder, and insomnia [17], [18], [19], and integrative methods can connect these signals to cell type-specific transcriptomic programs. Stratified LD score regression (S-LDSC) tests whether genes specifically expressed in a cell type are enriched for disease heritability [20], whereas single-cell disease relevance score (scDRS) assesses disease association in individual cells, capturing heterogeneity within and across annotated cell types [21]. These approaches have been applied to primary brain tissue to prioritize disease-relevant cell types [22], [23], and more recently to iPSC-derived neurons and brain organoids[24], [25], [26]. These studies examined a single model system; fetal brain, 2D cultures, and 3D organoids have not been compared systematically in one framework. It therefore remains unclear to what extent 2D and 3D models capture disease-associated cell states or whether genetic risk is concentrated within specific developmental windows.

Here, we constructed a unified single-cell atlas of 2.90 million cells spanning 2D iPSC-derived neuronal cultures, 3D brain organoids, and primary fetal brain tissue, focused on the cortex and midbrain (**Fig. 1a, Supplementary Table 1)**. We systematically compare cell type composition, developmental trajectories, and transcriptomic fidelity across culture systems, and benchmark both *in vitro* systems against the developing human cortex. By integrating GWAS data for brain-related traits using S-LDSC and scDRS, we identify cell types and developmental stages enriched for disease heritability. We show that when matched for culture duration, 2D and 3D systems produce the same broad cell classes, with fewer neurons in 2D, and that across all culture days they show no detectable difference in global transcriptomic similarity to first-trimester fetal cortex. Still, the two formats diverge on a shared excitatory neuron population, with 3D neurons associated with stronger synaptic and hypoxia-associated programs, whereas 2D neurons retain stronger developmental patterning and more upregulated cholesterol biosynthetic programs. We further show that disease-associated genetic risk is unevenly distributed across cell type identities and hence, across the developmental window.

**Figure 1.**
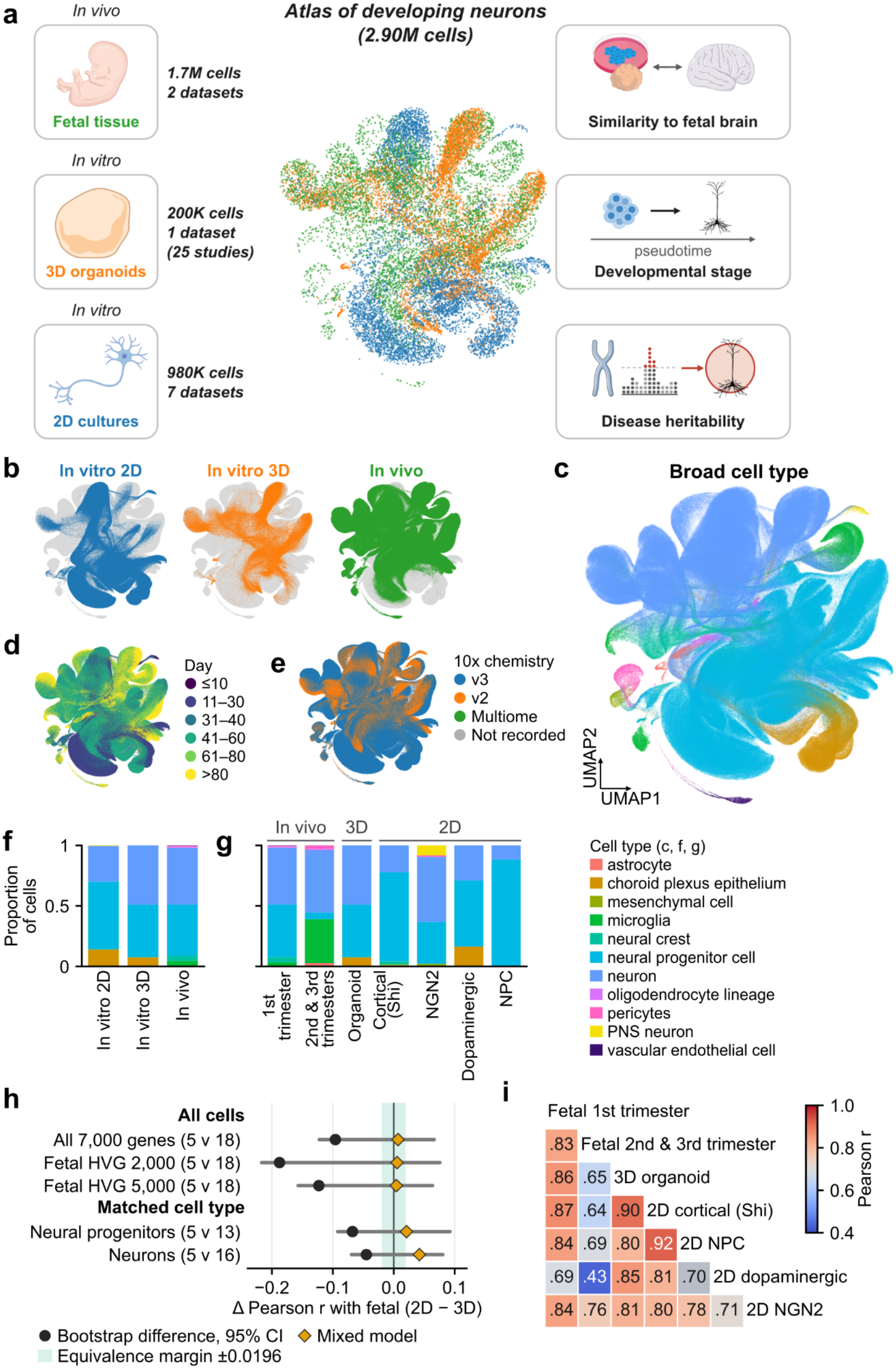
An integrated single-cell atlas of iPSC-derived neuronal cultures and fetal brain. **a,** Overview of the datasets included in the atlas. The *in vivo* reference comprised first-trimester fetal brain (Braun *et al.*) together with second- and third-trimester fetal cortex (Velmeshev *et al.*), totalling 1,718,230 cells. The 3D *in vitro* component comprised cortical, midbrain, and other regionally patterned organoids from 25 published studies (He *et al*., HNOCA). The 2D *in vitro* component comprised seven datasets: two cortical (Sundaresh *et al.* and newly generated data), three of NGN2-induced neurons (Lin et al., Schörnig et al. and Liang et al.; shown as one), midbrain dopaminergic (Jerber et al.) and neural progenitor cells (newly generated), together comprising 982,456 cells. The atlas comprises 2,900,686 cells integrated with scPoli. *Created in BioRender. Assaf, N. (2026)* https://BioRender.com/jdc1z6s. **b,** UMAP of the scPoli latent space, showing cells from 2D *in vitro* cultures (blue), 3D organoids (orange) and fetal tissue (green) **c,** UMAP coloured by broad cell type (marker-based annotation, Snapseed level 1) **d,** UMAP coloured by age, grouped into day bins. Fetal ages are post-conception days; *in vitro* ages are days in culture. **e,** UMAP coloured by 10x chemistry (v2, v3, Multiome; grey, not recorded). **f,** Broad cell type composition of 2D, 3D and fetal cells, as the fraction of all cells in each system. **g,** Broad cell type composition of each dataset; the two cortical datasets differentiated with the Shi et al. protocol are shown together. **h,** Difference in transcriptomic similarity to the first-trimester fetal reference between 2D and 3D cultures. For each *in vitro* sample with at least 50 cells (156 2D and 303 3D), the average expression profile was correlated with the fetal reference (Pearson r). ‘Matched cell type’ rows compare progenitors or neurons of each sample with the same fetal cell type. Filled circles, difference in median r (2D – 3D); bars, 95% cluster-bootstrap intervals. Diamonds, format effect (2D − 3D) from a linear mixed model with dataset as a random intercept; the NGN2 samples of the three studies count as one dataset. The text quotes the mixed-model estimate; both intervals include zero (bootstrap, all 7,000 genes: −0.122 to 0.066). Shaded band, equivalence margin (Methods). **i,** Pearson correlation between datasets (summed expression, 7,000 genes).

Integrating cell type-level (S-LDSC) and single-cell (scDRS) analyses, we provide a trait-by-trait guide for disease modelling of cortical and midbrain cultures that specifies the cell types, differentiation protocols and culture windows that best capture each disorder’s genetic risk, together with recommendations on how to stratify single-cell data to maximize disease signal (**Supplementary Data 1**). Together, these findings establish when 2D cultures are sufficient to model disease-relevant cellular states, and provide a framework for selecting the most appropriate *in vitro* model for each disorder.

## Results

### An integrated atlas of human neurodevelopment *in vitro* and *in vivo*

We systematically compared the developmental fidelity of *in vitro* neuronal models by assembling a single-cell transcriptomic atlas comprising 2,900,686 cells from 916 samples (**Fig. 1a; Supplementary Table 1)**. The atlas spans three major human neurodevelopmental systems, including *in vivo* fetal data, 3D organoids and 2D cultures *in vitro*. For the *in vivo* reference, we included previously published primary fetal brain tissue from the first trimester [27] and from the second and third trimesters [28], comprising 1,718,230 cells sampled between 5 and 39 post-conception weeks. For 3D *in vitro* models, we included cortical and midbrain organoids spanning 24 differentiation protocols from 25 independent publications (**Supplementary Table 2**) [12], sampled across a wide range of days in culture (9-450 days). To ensure computational tractability while preserving biological diversity, 200,000 cells out of the 1.7 million were subsampled, preserving the cell type proportions of the original atlas (**Methods**, per-study composition in **Supplementary Table 1**). For 2D *in vitro* models, we included seven datasets spanning four differentiation protocols with distinct patterning strategies. These comprised two independent implementations of a morphogen-based cortical differentiation protocol (henceforth, ‘Shi’ protocol) [29], [30], an NGN2-overexpression-based rapid neuronal induction protocol (‘NGN2’)[31], used in three studies [32], [33], [34], a midbrain dopaminergic neuron protocol[35] (‘Dopaminergic’, Kriks *et al.*) [36], [37], and a neural progenitor cell expansion protocol (‘NPC’, Neaverson *et al.*) [38], together comprising 982,456 cells from cultures sampled between differentiation days 0 and 70 (**Fig. 1a)**. These protocols differ substantially in their patterning cues, differentiation timelines, and intended cell type outputs **(Supplementary Table 1)**, and were selected to represent the range of commonly used 2D approaches.

After harmonized processing and quality control (**Methods**), we integrated all datasets using a multi-stage framework. We first generated preliminary cell type annotations with Snapseed, a marker-based hierarchical classifier, using a modified version of the marker gene list from He *et al.* [12] **(Supplementary Fig. 1a)**. Then, we refined these through label-aware integration with scPoli [39], which aligns transcriptomes across batches while preserving discrete cell identity boundaries **(Supplementary Fig. 1b)**. In the joint embedding, cells grouped by cell type rather than by study of origin: progenitors, neurons and non-neural populations from different datasets and systems occupied shared regions (**Fig. 1b, c; Supplementary Fig. 1c)**. Because scPoli uses cell type labels during training, we tested whether this structure depended on label supervision. Unsupervised integration of a 300,000-cell subset with scVI [40] preserved most of the biological structure (bio-conservation score 0.58, against 0.65 for scPoli; **Supplementary Fig. 1e, f)**.

Each dataset was plotted on the shared embedding, highlighted over all other cells in grey, so that their positions can be compared directly **(Supplementary Fig. 1c)**. Cells sequenced with different 10x chemistries occupied the same regions of the embedding (**Fig. 1e).** Integration quality was assessed in three ways. First, cells of the same type from different datasets occupied the same regions (cLISI 1.0, isolated-label score 0.94), while datasets mixed only partially within those regions (kBET 0.29), as expected for datasets that differ in regional identity and developmental stage. Second, principal component analysis of averaged batch-transformed expression profiles showed all datasets falling along a continuous distribution with no isolated outliers (**Supplementary Fig. 1d)**. Third, single-cell integration benchmarking (scIB) [41] showed that scPoli achieved a batch correction score of 0.46, a biological conservation score of 0.65 and an overall score of 0.57, ranking the highest among the seven integration methods tested **(Supplementary Fig. 1e)**.

To independently validate our annotations, we compared the cell type agreement between scPoli and scVI-scANVI label transfer, using a first-trimester fetal brain reference [27] **(Supplementary Fig. 1a)**. Cell type and brain region labels were both transferred and are reported separately, since they differ in both agreement and coverage. Cell type labels agreed for 81.6% of *in vitro* cells (74.0–96.4% per dataset) and brain region labels for 95.2% (Methods).

Neurons and progenitors made up 976,507 of the 981,137 scored *in vitro* cells, and agreement was 90.6% for neurons and 76.8% for progenitors. The remaining 4,630 cells were spread over five small classes. Agreement was low for neural crest (0.1% of 2,481 cells) and astrocytes (15.2% of 1,239) and high for mesenchymal cells (83.3% of 510). Microglia and pericytes, which typically do not arise in neural differentiation, were assigned to 400 cells by the marker annotation and never by the reference; excluding them did not change overall agreement (81.6%). Cell type proportions differed across systems, partly reflecting differences in culture duration. Most 2D cortical protocols were sampled between day 20 and day 70, whereas organoids were cultured for up to 450 days (**Fig. 1d)**. Reflective of this, progenitors comprised 55.9% of all 2D cells and 43.3% of organoid cells, whereas neurons comprised 29.4% and 49.0%, respectively (**Fig. 1f, g)**. The 2D cells are dominated by the dopaminergic dataset, which have no counterpart among the organoids, as the only midbrain-protocol organoids in the atlas lack midbrain and dopaminergic markers **(Supplementary Fig. 2b)**. Glial cells were rarely observed *in vitro*: astrocytes and oligodendrocyte-lineage cells comprised under 1% of both 2D and 3D cells, and were absent from the 2D cortical datasets, as expected from the later developmental timing of glia. Radial glia, including outer radial glia, were classified as progenitors throughout and are counted in that class.

Transcriptomic similarity to first-trimester fetal brain did not differ detectably between 2D and 3D differentiation systems (difference 0.007, 95% CI −0.053 to 0.067, with dataset as a random effect) (Fig. 1h; per cell class, Supplementary Fig. 8a), and regional identity separated samples more than culture format did. All *in vitro* datasets resembled first-trimester more than later fetal tissue (**Fig. 1i)**. 2D and 3D cortical cultures therefore model the same early developmental window with similar fidelity.

### 2D cultures map to early first-trimester brain and age with time in culture

To place the 2D cultures (**Fig. 2a**) on the *in vivo* developmental timeline, we mapped each *in vitro* cell to the first-trimester fetal reference [27] **(Methods; Supplementary Fig. 3a)**. Cells were projected into a principal component space built from fetal cells only, and each cell was assigned the median age of its 20 nearest fetal cells of the same class (progenitor or neuron) and region (forebrain for cortical cultures, midbrain for floor-plate cultures). Matching progenitors and neurons to their own fetal counterparts avoids an artefact of whole-tissue references, in which older fetal samples contain more neurons. Against whole-tissue profiles, neurons appeared 4–9 days older than progenitors from the same sample, whereas against matched references they mapped to the same fetal age (cortical, +0.4 days, 14 samples, P = 0.59; floor plate, +1.0 days, 73 samples, P = 0.063; **Supplementary Fig. 3d**). We validated the method by applying it to held-out fetal donors, and recovered the true age with a mean absolute error of 3.8–7.0 days, depending on the reference **(Supplementary Fig. 3b)**.

**Figure 2.**
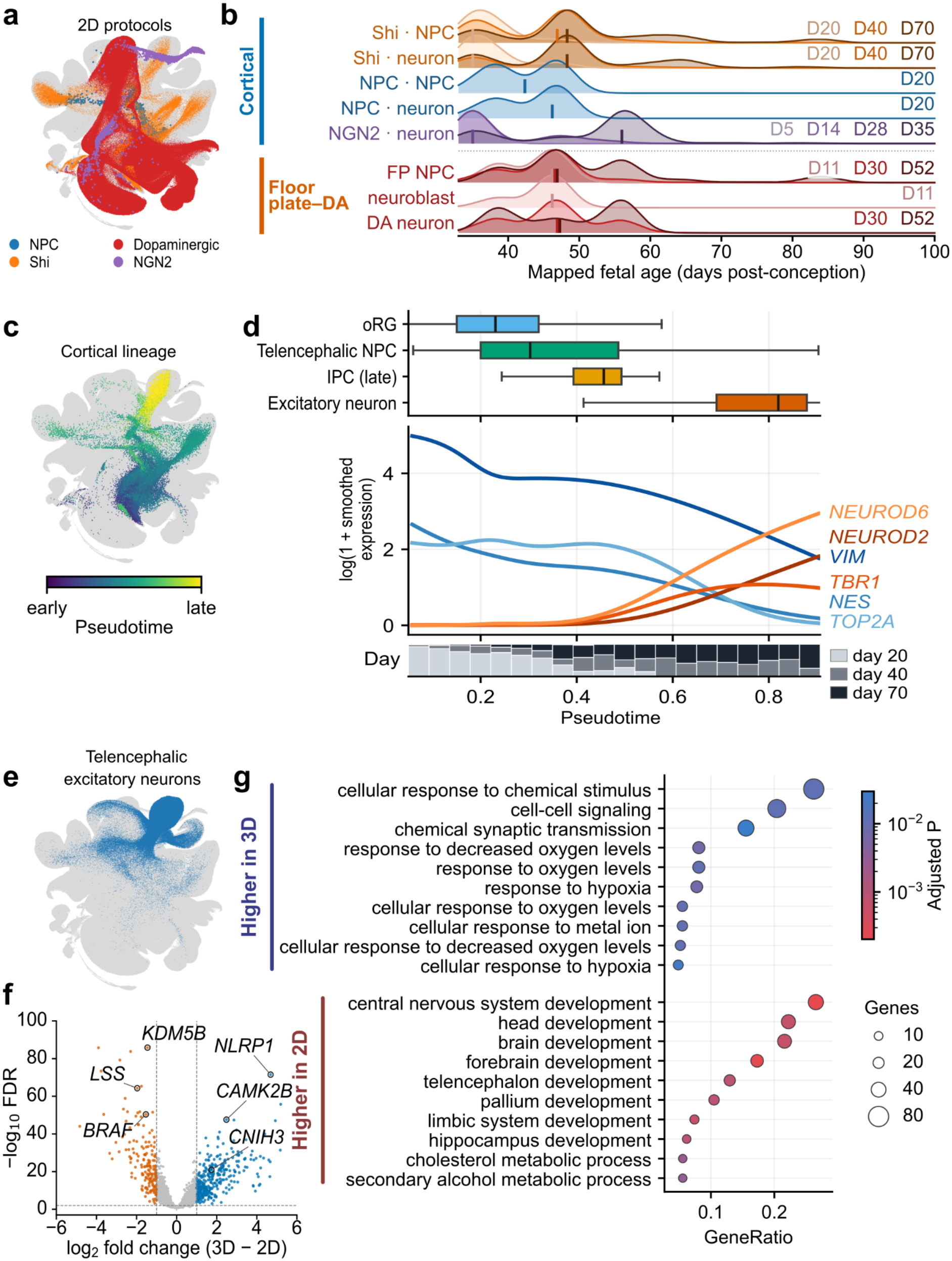
2D cultures resemble early first-trimester brain and follow fetal differentiation programmes. **a,** UMAP of the integrated atlas with cells of each 2D protocol highlighted over all other cells (grey); Shi combines the pooled-donor dataset of this study and the individual lines of Sundaresh et al. **b,** Mapped fetal age of 2D cells by protocol, cell class and culture day (shading, early to late). Cells were projected into a principal component space of first-trimester fetal cells (Braun et al.) and given the median post-conception age of their 20 nearest fetal neighbours of the same class and region; ticks, medians; mean absolute error on held-out fetal donors, 3.8–7.0 days depending on the reference (Supplementary Fig. 3b). NGN2 neurons are pooled from Lin et al., Schörnig et al. and Liang et al. (by source in **Supplementary** Fig. 3g). **c,** UMAP of the 2D cortical excitatory lineage coloured by pseudotime. **d,** Pseudotime of each cell state, smoothed expression of progenitor and neuronal markers, and culture day of the cells along pseudotime. **e,** UMAP highlighting telencephalic excitatory neurons in 2D and 3D cultures. **f,** Differential expression between 2D and 3D telencephalic excitatory neurons (edgeR quasi-likelihood test, pseudotime bin as covariate); x axis, log2 fold change (3D − 2D); dashed lines, |log2 fold change| = 1 and FDR = 0.01; 328 genes higher in 3D and 167 higher in 2D. **g,** Gene Ontology biological processes enriched among genes higher in 3D and among genes higher in 2D (10 terms with the lowest adjusted P each; clusterProfiler, all tested genes as background).

Most 2D cultures mapped to post-conception days 35–48 (5–7 post-conception weeks) (**Fig. 2b**). Within the cortical datasets, later culture days mapped to older fetal ages (2.6 fetal days per 10 culture days, 95% CI 1.5–3.8; permutation P = 0.001). Cells of the Shi protocol moved from day 35 at culture day 20 to day 48 at culture day 70, whereas NGN2-induced neurons, which lacked forebrain markers (*FOXG1*, *EMX1* and *TBR1* in under 1% of cells) and expressed sensory neuron genes (*PRPH* 38%, *ISL1* 36%, *POU4F1* 21%; **Supplementary Fig. 3e**), matched the youngest reference age from day 5 to day 28 (**Fig. 2b**). That age is represented mainly by non-cortical neurons in the forebrain reference, so this could reflect their non-cortical identity rather than their maturity; excluding NGN2 did not change the cortical estimate (2.1 fetal days per 10 culture days, permutation P = 0.006; **Supplementary Fig. 3d).** At day 35, NGN2 neurons mapped to later timepoints (median 56.0 days, with 17.5% at the youngest reference age), which was driven by a single dataset (**Supplementary Fig. 3g**). Floor-plate and dopaminergic cells mapped to days 46–47 and showed little change with culture time (0.8 fetal days per 10 culture days, 95% CI 0.5–1.2).

### Cortical excitatory differentiation in 2D follows fetal gene expression dynamics

Cortical excitatory glutamatergic neurons are the major output of dorsal telencephalic differentiation and the population that most iPSC cortical protocols aim to produce. We therefore focused on their developmental trajectory to better understand the gene expression changes associated with successful differentiation. We computed diffusion pseudotime [42] on 2D iPSC-derived cells, restricted to cells annotated to the cortical excitatory lineage (**Methods**). Pseudotime ordering of the cells recovered their expected developmental sequence, with oRG (median pseudotime 0.23) and telencephalic NPCs (0.30) occupying the earliest positions, followed by late intermediate progenitor cells (IPC_late, 0.46), and finally excitatory neurons (0.82) [43] (**Fig. 2c, d)**. We then applied tradeSeq [44] to identify genes dynamically regulated along this trajectory (**Methods**). Of 2,444 tested genes, 2,196 changed along pseudotime (association test, FDR < 0.05), and 1,522 differed between the start and end of the trajectory (1,127 higher early, 395 higher late; **Supplementary Data 2)**. The 30 most strongly associated genes separated into an early group that included *VIM* and *CCND1* together with cytoskeletal, extracellular-matrix and glycolytic genes, and a late group of neuronal genes including *NEUROD6*, *NFIB*, *BCL11A* and *GPM6A* **(Supplementary Fig. 4d)**. To illustrate the two programs, **Fig. 2d** shows the smoothed expression of known progenitor and cortical neuron markers which were among the significant genes. Progenitor markers declined along pseudotime including *VIM* and *NES*, intermediate filament proteins of neural progenitors, and *TOP2A*, which marks dividing cells. Cortical neuron markers rose in a coordinated manner such as *NEUROD2* which drives neuronal fate consolidation in pyramidal neurons, *TBR1* which specifies deep-layer glutamatergic identity, and *NEUROD6* which supports cortical neuron differentiation and commissural axon development [45], [46], [47]. These gene expression patterns recapitulate the expected transcriptional variation in fetal cortical neurogenesis, in which progenitor programs are progressively replaced by postmitotic neuronal identity programs, validating the ability of *in vitro* models to faithfully capture not only fetal cell types but their developmental trajectories [48]. Projection of pseudotime bins (20 bins) onto a fetal corticogenesis reference graph using NeuRoDev [49] further confirmed these dynamics, with early and mid bins (1 to 17) mapping to radial glia and progenitor neighbourhoods and late bins (18 to 20) mapping to intermediate progenitor and early excitatory neuron states, and neuronal bins to layer-resolved identities **(Supplementary Fig. 5a–c)**; as also seen by cell subtype composition in pseudotime, transitioning from radial-glia in early bins to intermediate-progenitor and excitatory-neuron subclasses in later bins **(Supplementary Fig. 5d).**

To test whether the order of cortical development predicted by our pseudotime trajectories reflects coordinated, biologically meaningful gene programs, we scored an independent set of gene co-expression meta-modules derived from a meta-atlas of the developing human neocortex [50]. The modules were scored across 20 pseudotime bins computed independently in both 2D cortical cultures and 3D cortical organoids (**Supplementary Fig. 6**). In both systems, early pseudotime was dominated by cell-division, radial-glia and transcriptional-control meta-modules, and late pseudotime by neuronal-, axon- and synapse-function meta-modules. Across the 20 bins, 77 of 121 meta-modules had positively correlated 2D and 3D profiles (Spearman ρ, FDR < 0.05; median ρ = 0.60; 3 were negatively correlated), and 12 of 18 biological processes did so at the process level, including axon function (ρ = 0.86), synapse function (0.76) and radial glia function (0.75) (**Supplementary Fig. 6c**).

### 2D midbrain cultures recapitulate dopaminergic neurogenesis

To determine whether midbrain-directed 2D cultures similarly recapitulate *in vivo* dopaminergic differentiation, we performed analogous trajectory inference along the midbrain neuronal lineage. For this dataset we used the original cell-type annotation [37] that resolves the floor-plate lineage including proliferating floor-plate progenitors, floor-plate progenitors, neuroblasts and dopaminergic neurons **(Methods)**. Pseudotime ordered the cell types as expected: proliferating floor-plate progenitors (median 0.17), floor-plate progenitors (0.52), neuroblasts (0.74) and dopaminergic neurons (0.88; **Supplementary Fig. 7a–d**). As in the cortical lineage, the pseudotime axis separated day-11 cells from day-30 and day-52 cells rather than forming a gradient, perhaps due to large intervals between them **(Supplementary Fig. 7e, f)**. Marker analysis supported this ordering: proliferating floor-plate progenitors expressed *TOP2A*, *MKI67* and *AURKB* together with the floor-plate genes *FOXA2, LMX1A* and *CORIN*, and dopaminergic neurons expressed *TH*, *DDC* and *NR4A2* (**Supplementary Fig. 7h, i**). Cortical transcription factors were largely unexpressed in any cell type, consistent with a distinct regional programme **(Supplementary Fig. 7i).**

Using tradeSeq [44], 1,401 of 2,007 tested genes differed between the start and end of the trajectory (FDR < 0.05; **Supplementary Data 3**). Proliferation-associated genes including *TOP2A*, *AURKB* and *MKI67* were highest at the start of the trajectory, while neuronal maturation genes including the transcription factor *ONECUT2*, the structural protein *NEFM* and the calcium-dependent kinase *CAMK2B* were highest toward the end **(*TOP2A* and *MKI67* in Supplementary Fig. 7h, *ONECUT2* in Supplementary Fig. 7g)**. The dataset also contained populations outside this lineage: 26.3% of its cells were serotonergic (12.0%), ependymal (9.1%) or astrocytic (5.2%), none of them present at day 11 **(Supplementary Fig. 7j–m)**. Together, these analyses indicate that 2D midbrain-directed protocols, like their cortical counterparts, traverse a recognizable developmental trajectory that captures key transcriptional features of *in vivo* dopaminergic neurogenesis [51].

### Excitatory neurons grown in 2D and 3D diverge in synaptic and stress programs

We next asked how 2D and 3D excitatory neurons compare at the molecular level. We performed differential gene expression analysis between 2D and 3D telencephalic excitatory neurons (**Fig. 2e; Supplementary Fig. 4a)**. Counts were summed per sample and pseudotime bin, giving 382 pseudobulk profiles from six 2D samples (two datasets) and 88 organoid samples, and tested with edgeR quasi-likelihood models with bins as a covariate (**Methods**). We found 328 genes upregulated in 3D and 167 in 2D (FDR < 0.01 and |log2 fold change| ≥ 1) (**Fig. 2f; Supplementary Data 4**). Among the genes upregulated in 3D were *NLRP1*, an inflammasome component (log2 fold change 3D − 2D, 4.7), alongside *CAMK2B* (2.5) and *CNIH3* (1.7), which are involved in synaptic signalling and glutamate receptor trafficking, respectively. Genes upregulated in 2D included *KDM5B*, a histone demethylase involved in transcriptional regulation (−1.5), *LSS*, a key enzyme in cholesterol biosynthesis (−2.0), and *BRAF*, a kinase in the MAPK signalling pathway (−1.5).

Gene Ontology enrichment analysis (**Methods**) of 3D-upregulated genes revealed enrichment for synaptic processes including chemical synaptic transmission and cell–cell signalling, as well as for responses to decreased oxygen levels and hypoxia (**Fig. 2g**). In contrast, genes upregulated in 2D were enriched for central nervous system, forebrain, telencephalon and pallium development, and cholesterol metabolic processes (**Fig. 2g**). Overall, 3D excitatory neurons expressed higher levels of synaptic and activity-related programs, but also showed signatures of hypoxic and metabolic stress with the enrichment of oxygen-response genes. The hypoxia signal was not explained by dissociation stress: the glycolysis genes driving it contained no immediate-early or heat-shock genes, and HIF target genes remained higher in organoids after adjustment **(Supplementary Fig. 8d, e).** This is consistent with the metabolic stress previously reported in organoids [9]. 2D excitatory neurons, by contrast, retain stronger early developmental patterning programs and active cholesterol biosynthesis, a pathway essential for membrane organisation during progenitor expansion, neuronal differentiation, and synaptogenesis [52].

To determine whether these differences between 3D and 2D were stable across differentiation or emerged at specific stages, we repeated the differential expression analysis and functional enrichment within early, intermediate and late stages, separately for the cortical and midbrain lineages (**Supplementary Figs 4c** and **2c**). For the cortical lineage, stages were defined by pseudotime within the excitatory neurons, so each stage groups neurons by transcriptional maturity rather than by days *in vitro* (**Methods**). In the cortical lineage, TNFα signalling via NF-κB was higher in 3D at all three stages, hypoxia at early and intermediate stages, and glycolysis at the intermediate stage only, whereas cholesterol homeostasis was higher in 2D at every stage (**Supplementary Fig. 4c; Supplementary Data 4**). Because this analysis was restricted to excitatory neurons, the stress signature in organoids is not explained by off-target or progenitor populations. This is in line with previous studies highlighting metabolic and cellular stress as a broad feature of organoid cultures [53].

For the midbrain lineage, stages were matched on days *in vitro* (2D days 11, 30 and 52; organoids days 15, 30 and 60, restricted to ≤ 80 days), comparing the 2D dopaminergic lineage with the midbrain-protocol organoids in the atlas. These organoid cells lacked midbrain and dopaminergic markers **(Supplementary Fig. 2b)**, so this comparison contrasts protocols rather than matched cell populations. It is restricted to the intermediate and late stages, because the early stage has only two organoid pseudobulk samples. Hypoxia was higher in organoids at the intermediate and late stages and TNFα signalling at the intermediate stage, as in the cortical lineage, whereas E2F targets and the G2M checkpoint were higher in 2D at both stages, and epithelial–mesenchymal transition only at the late stage **(Supplementary Fig. 2c).** In both the cortical and midbrain lineages, hypoxia and TNFα signalling were higher in organoids, which suggests a shared feature of the 3D culture environment, whereas the programmes higher in 2D differed between lineages (cholesterol homeostasis in the cortical lineage, cell cycle in the midbrain lineage) and may reflect regional identity.

### Protocol-specific patterning and regional identity biases in 2D differentiation systems

A central challenge in iPSC-based neural modeling is that differentiation protocols are designed to commit to specific regional identities, yet the degree to which they achieve their intended fate, and the extent to which off-target identities emerge, is rarely quantified systematically across protocols within a common framework. Prior studies have shown that even small differences in morphogen timing or concentration can shift cell fate along dorsoventral and anteroposterior axes [54], [55], [56], but whether distinct protocols converge on shared transcriptional trajectories or follow fundamentally divergent paths remains unclear. To address this we compared four protocols: a morphogen-based cortical protocol (Shi *et al.* [30], used for the Sundaresh *et al.* and the newly generated datasets), a cortical progenitor expansion protocol (Neaverson et al. [38], used for the newly generated NPC dataset), a midbrain dopaminergic protocol (Kriks *et al*. [*35*], used for the Jerber *et al.* dataset) and NGN2 induction (Frega *et al.* [31], used by Lin *et al.*, Schörnig *et al.* and Liang *et al.*), which drives neuronal fate by forced NGN2 expression without regional patterning cues. Cells were grouped into early, mid and late pseudotime bins, computed within each lineage **(Methods)**. For regional identity and neuronal maturation we used gene modules from published studies of the developing brain and peripheral nervous system **(Supplementary Data 5)**. Each module was first tested on the fetal reference, and every module used was highest in the matching fetal region or cell class (AUROC 0.74–1.00; **Supplementary Fig. 9a, b**).

To test whether the protocols converge or diverge as the cells differentiate, we compared aggregated profiles per protocol in latent space, built either from regional module genes or neuronal maturation module genes (**Fig. 3a; Methods)**. On regional genes, the four protocols occupied separate positions across pseudotime: the mean distance between protocols increased from 1.66 to 2.04 between early and late bins whereas it did not change for random genes matched for expression level (P = 0.002 for the increase). On maturation genes, however, all four protocols moved in the same direction along the first axis, and the mean distance between them fell from 1.16 to 0.80 (P = 0.013). The protocols therefore keep distinct regional identities while their neurons mature along a shared programme.

**Figure 3.**
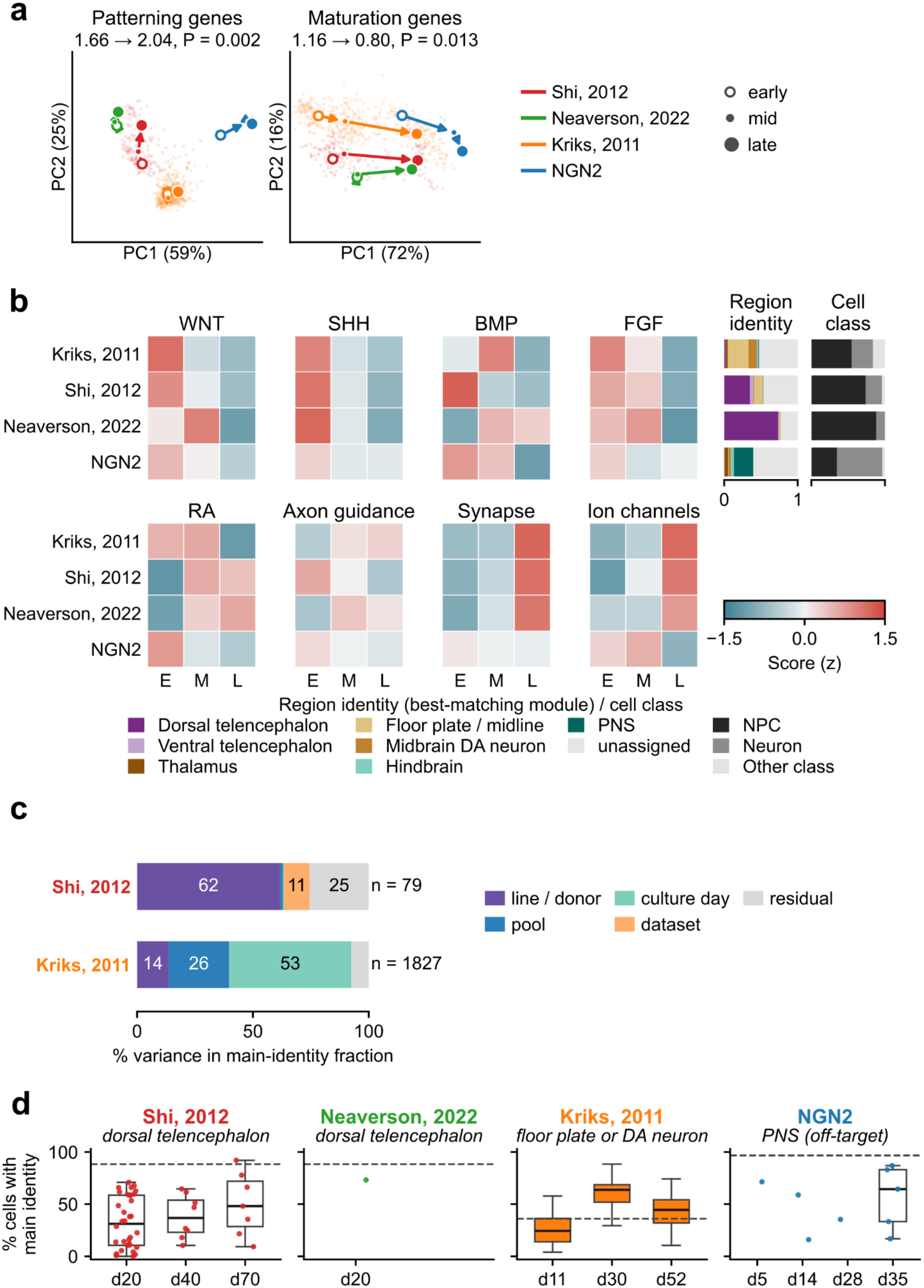
Regional identity and maturation across 2D differentiation protocols. **a,** Each protocol (colours) as a path from early (unfilled circle) through mid (small circle) to late (filled circle) bins on maps built from regional patterning genes (left) and neuronal maturation genes (right) of the gene modules in **Supplementary Data 5**. Counts were summed per protocol, bin, pool and donor (light points), genes were z-scored, and principal components were computed on the mean profile of each protocol and bin. Distances above each map are the mean Euclidean distance between protocols divided by the square root of the number of genes; P, change from early to late compared with 1,000 random gene sets matched for expression. In a and b, bins are tertiles of diffusion pseudotime within the cortical lineage (Shi and Neaverson) and within the Kriks protocol, and culture days 0–5, 14 and 28–35 for NGN2 (all three studies). **b,** Developmental pathway and neuronal feature scores per protocol and bin, z-scored within each protocol (left), and regional identity (best-matching fetal-validated module; grey, unassigned) and cell class (right). **c,** Share of variance in the fraction of cells with the main identity of the protocol (logit scale) explained by cell line or donor, pool, culture day and dataset, from a linear mixed model with crossed random effects; n, samples (pool × donor × culture day with at least 30 cells). **d,** Percentage of cells with the main identity of each protocol (label above each panel) per donor and culture day (samples with at least 50 cells). Boxes show the median and interquartile range, and whiskers extend to 1.5 times the interquartile range; Kriks points are not shown (171–198 per day). Dashed lines, percentage of fetal reference cells of the matching region assigned the same identity (dorsal telencephalon, 88%; midbrain, including dopaminergic neurons, 36%; peripheral nervous system, 97%). Neaverson comes from one donor; NGN2 points are lines per source and day (Liang *et al.*, one point for the pooled lines).

To link this distinct regional diversification per protocol to underlying signalling, we scored five developmental pathways (WNT, SHH, BMP, FGF, and retinoic acid) across pseudotime bins for each protocol (**Fig. 3b, left).** WNT activity was highest at early pseudotime and declined in all protocols except Neaverson, where it peaked at mid pseudotime, consistent with early NPC expansion. BMP declined along pseudotime in the Shi protocol and peaked at the mid bin in the Kriks and Neaverson protocols and declined along pseudotime in NGN2. SHH was highest at early pseudotime in the Kriks, Shi and Neaverson protocols; in the Kriks protocol, SHH agonists are required to promote ventral midbrain identity. FGF was highest at early pseudotime in the Kriks and Shi protocols and at mid pseudotime in Neaverson, and declined thereafter. Retinoic acid signalling was high at early and mid pseudotime in the Kriks protocol and fell at late pseudotime, whereas it rose after early pseudotime in the Shi protocol and along pseudotime in Neaverson. Given the convergence between protocols on the maturation axis (**Fig. 3a**), we additionally scored three neuronal features (axon guidance, synapse, and ion channels). Synapse and ion-channel scores increased at late pseudotime in all but the NGN2 protocol, whereas axon guidance was more variable. These results corroborate the common maturation axis (**Fig. 3a)**, suggesting that some aspects of neuronal maturation proceed similarly regardless of regional fate, a pattern also observed *in vivo* where generic neuronal maturation programs are shared across regions before area-specific refinement [57], [58].

We then assigned each cell the regional identity whose fetal-validated module it matched best; cells that matched no module above its fetal threshold were left unassigned (**Fig. 3b; Supplementary Fig. 9d; Methods)**. Neaverson cells were mostly dorsal telencephalic (73%), and Shi cells increasingly so along pseudotime (14% early, 46% late; **Supplementary Fig. 9d**). Kriks cells had floor plate or midline (28%) or midbrain dopaminergic (11%) identity. NGN2 cells were mostly unassigned (60%), and peripheral nervous system identity was the largest assigned class (26%). This is consistent with single-cell studies demonstrating that NGN2 induction alone generates heterogeneous populations including peripheral-like neurons [32]. Although the Shi protocol generated lower total neuron proportions than NGN2-based methods (**Fig. 1g)**, the Shi and Neaverson protocols yielded the most dorsal telencephalic cells, indicating that both neuronal yield and regional accuracy need to be considered in a differentiation protocol.

We next asked how reproducible regional identity is between cell lines, since disease modelling relies on comparing lines. For every donor and culture day we computed the fraction of cells with the main identity of the protocol (**Fig. 3c, d)**. In midbrain dopaminergic (Kriks) cultures [35] this fraction was explained mostly by culture day (53% of the variance) and pool (26%), and the donor explained 14% (**Fig. 3c)**; at day 30 a median of 64% of cells had floor plate or dopaminergic neuron identity (interquartile range 52–69%, 183 donors). In Shi cultures the cell line explained 62% of the variance, the dataset 11%, and culture day and pool together less than 2% (**Fig. 3c)**. The fraction of dorsal telencephalic cells ranged from 0% to 71% between lines at day 20 and from 9% to 92% at day 70 (**Fig. 3d**; fetal dorsal telencephalon, 88%) as some lines produced 70–94% dorsal telencephalic cells, close to the fetal reference, whereas others produced many LMX1A- and MSX1-positive dorsal-midline-like progenitors at day 20 (up to 57% per line) or a mixture including ventral telencephalic cells at day 40 (about 25%; **Supplementary Fig. 9e)**. Cortical NPCs [38] came from a single donor (Fig. 3d). From day 5 onwards, 16–87% of NGN2 cells per line and day had peripheral nervous system identity (fetal peripheral neurons, 97%), many of the remaining cells were unassigned, and dorsal telencephalic cells were almost absent, consistent with the known tendency of unguided NGN2 induction to produce peripheral-like neurons [32] (**Fig. 3d; Supplementary Fig. 10)**. Differentiation-stage modules showed the expected progression in all patterned protocols, with cycling and radial glia signatures declining and neuronal and synaptic signatures rising along pseudotime **(Supplementary Fig. 9c)**.

### Disease heritability maps to specific cell types and developmental stages across *in vitro* models

For *in vitro* neurons to be a suitable model for brain-related traits, the culture system needs to capture the specific cell types and developmental stages through which genetic risk influences a particular disorder. Heritability partitioning studies using primary adult brain tissue have consistently identified cortical excitatory and inhibitory neurons as the primary mediators of common genetic risk for schizophrenia, bipolar disorder, and other psychiatric traits [22], [23]. Recent studies using prenatal tissue have identified similar enrichments in fetal neuronal populations, highlighting the possible role of neurodevelopmental processes in disease risk [59]. *In vitro* models have also been used for heritability partitioning. For example, regulatory elements of iPSC-derived neurons are enriched for psychiatric disorder heritability [25], [26]. However, it has not been established how consistently these enrichments are captured by cell types derived across differentiation protocols and culture formats. In particular, it remains unknown how 2D and 3D systems compare with one another and with primary fetal tissue, and at which point along a differentiation trajectory enrichment of disease heritability becomes detectable. To address this, we performed stratified linkage disequilibrium score regression (S-LDSC) [60] across cell types, model systems, and pseudotime stages for 29 GWAS traits: 17 psychiatric, substance-use, neurodevelopmental, and cognitive traits, nine neurological traits, and three brain-imaging traits, with height, coronary artery disease, inflammatory bowel disease and heel bone mineral density as non-brain negative controls **(Supplementary Table 3; Methods)**. The same cell types and bins were also tested with scDRS [21], which works from a gene-level summary of each GWAS; MAGMA [61] combines the associations of all SNPs within 10 kb of a gene into a gene score, and the 1,000 highest-scoring genes form the trait’s gene set. Each cell is then scored for expression of this gene set against matched control gene sets (**Methods**). For both methods, each *in vitro* and fetal dataset was split into its cortical and midbrain lineages **(Supplementary Fig. 11a).** The two methods ask different questions of the same GWAS. S-LDSC estimates whether SNP heritability is enriched near the genes specifically expressed by a group, using all common SNPs and their linkage disequilibrium; scDRS scores each cell for expression of the top MAGMA genes of a trait against matched control gene sets, which gives cell-level resolution but also reflects how broadly a gene set is expressed.

We first compared the global distribution of heritability contributions (S-LDSC regression coefficients) across cell types within each system and lineage for 29 GWAS traits **(Supplementary Fig. 11c)**. For most brain-traits, including schizophrenia, bipolar disorder, major depressive disorder, ADHD, and educational attainment, coefficient distributions were similar across fetal brain, 3D organoids and 2D cultures, with the highest values typically in neuronal rather than progenitor or glial cell types. Excitatory-neuron coefficients did not differ between 2D and 3D cultures (Wilcoxon signed-rank test paired by trait over 14 disease traits, P = 0.81) or between 2D cultures and fetal brain (P = 0.81) **(Supplementary Fig. 12a; Supplementary Data 6)**. Within traits, 2D cultures ranked cell type contributions about as similarly to the fetal brain as organoids did (median Spearman ρ 0.57 for 2D cultures and 0.63 for organoids; **Supplementary Data 6**). Coefficients of matched cell classes did not differ between 2D cultures and fetal brain (Wilcoxon signed-rank test over 84 class × trait pairs, P = 0.41), whereas organoid coefficients differed from both 2D cultures (P = 0.036) and fetal brain (P = 0.0055) (Supplementary Fig. 12b). These results indicate that heritability of the tested traits is enriched in neuronal cell types that are captured by 2D cultures at least as faithfully as by organoids.

Telencephalic excitatory neurons (TelEN) in 2D cortical cultures were the cell type most broadly implicated for disease risk, with enrichment for schizophrenia, bipolar disorder, MDD, PTSD, ADHD, educational attainment, intelligence, neuroticism and smoking initiation (q < 0.05 within trait) (**Fig. 4a**). Telencephalic inhibitory neurons (TelIN) carried additional risk for schizophrenia, bipolar disorder, intelligence, smoking initiation and anorexia nervosa, and non-telencephalic inhibitory neurons for schizophrenia, MDD, and neuroticism. scDRS largely replicated these results, while finding additional enrichment signals for autism, generalised epilepsy, restless legs syndrome, and cortical thickness (**Fig. 4a)**.

**Figure 4.**
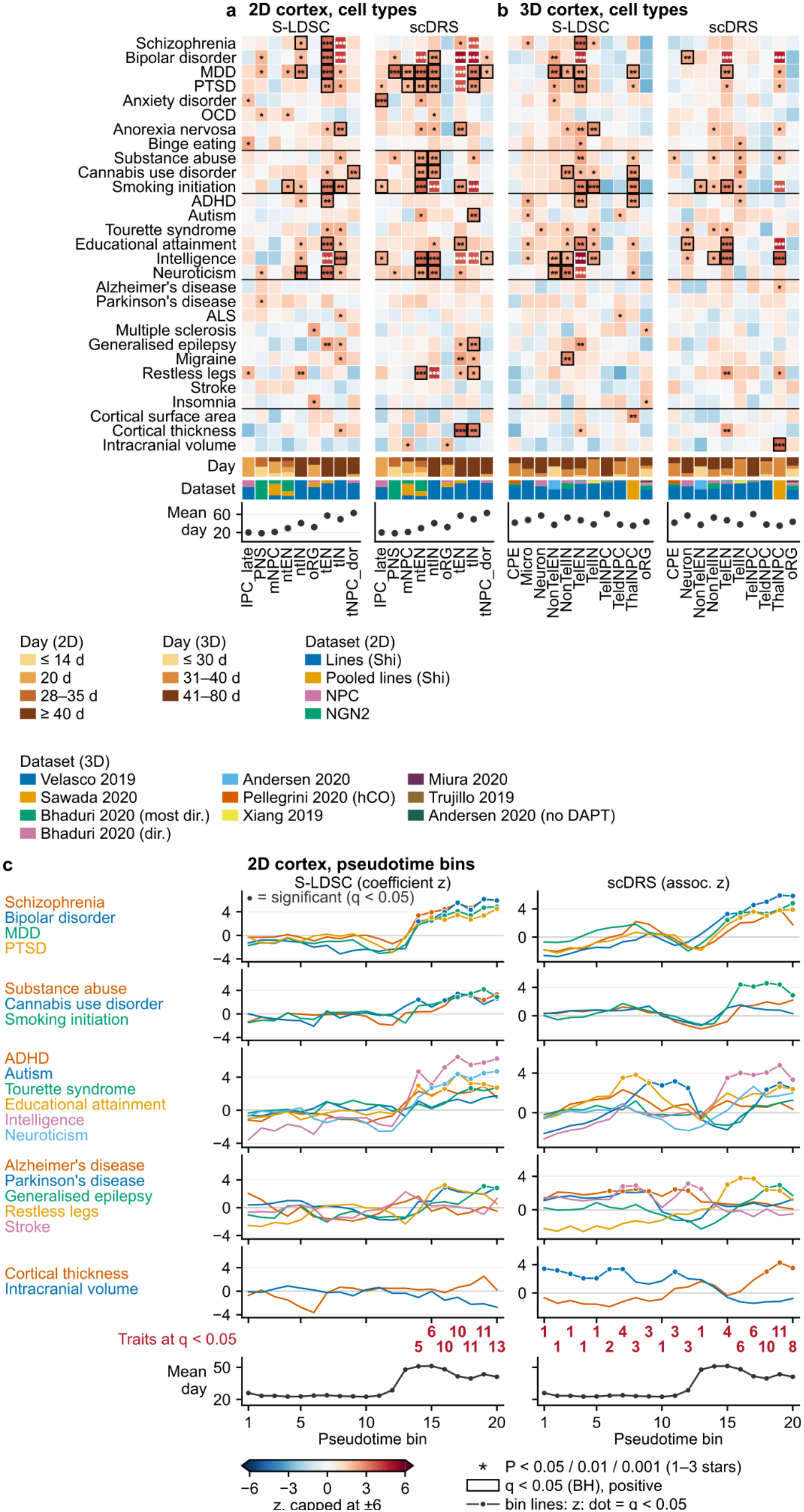
Common-variant heritability in 2D and 3D cortical cultures. **a, b**, S-LDSC and scDRS of cell types in 2D cortical cultures (**a**) and 3D cortical organoids (**b**) for 29 GWAS traits (**Supplementary Table 3**). Colour, z-score (S-LDSC coefficient z; scDRS association z); asterisks, uncorrected P < 0.05, < 0.01 and < 0.001; boxes, q < 0.05 (Benjamini–Hochberg within trait and system for S-LDSC; within trait, panel and grouping for scDRS) with a positive effect (white on dark cells). Bars below each heatmap show the culture-day and dataset composition of each cell type, and dots its mean culture day. **c,** Pseudotime-resolved S-LDSC (left) and scDRS (right) in 2D cortical cultures (109,160 cells, 20 bins of equal size). Lines, z-score of each trait per bin, grouped by trait class; filled circles, q < 0.05 within trait across bins. Only traits with at least one significant bin in either method are shown; all traits are in **Supplementary** Fig. 13. Below: the number of traits with q < 0.05 per bin and the mean culture day of each bin. Negative controls are shown in **Supplementary** Fig. 18. *Abbreviations:* TelEN/tEN, telencephalic excitatory neurons; TelIN/tIN, telencephalic inhibitory neurons; ntEN/ntIN, non-telencephalic excitatory/inhibitory neurons; oRG, outer radial glia; IPC, intermediate progenitor cells; NPC, neural progenitor cells; tNPC_dor/TeldNPC, dorsal telencephalic NPC; ThalNPC, thalamic NPC; PNS, peripheral nervous system neurons; CPE, choroid plexus epithelium; NonTelEN/NonTelIN, non-telencephalic excitatory/inhibitory neurons; TelNPC, telencephalic NPC; mNPC, mesencephalic NPC; Micro, microglia. Trait abbreviations as in Supplementary Table 3.

In cortical organoids, telencephalic excitatory neurons again carried the strongest neuronal signal, significant by S-LDSC for the same nine traits as in 2D cultures and by scDRS for bipolar disorder, MDD, educational attainment, intelligence and smoking initiation (**Fig. 4b**). Thalamic NPCs (ADHD, MDD, cannabis use disorder, and smoking initiation) and non-telencephalic neurons (MDD, intelligence, and neuroticism) also captured disease risk. Of the neurological traits, only migraine (3D non-telencephalic inhibitory neurons, S-LDSC) and generalised epilepsy and restless legs syndrome (2D neurons, scDRS) were captured by the 2D and 3D cortical cell types (**Fig. 4a, b)**. Interestingly, among brain-imaging traits, cortical thickness was enriched in 2D telencephalic neurons (scDRS), whereas intracranial volume was only in 3D thalamic progenitors (scDRS, 144 cells), and cortical surface area in none. Across culture formats, postmitotic neurons were the principal carriers of common psychiatric, substance-use and cognitive heritability (**Fig. 4a, b)**.

To determine whether disease heritability is enriched at specific developmental stages, we performed pseudotime-resolved S-LDSC and scDRS on the 2D cortical cultures. Pseudotime was re-computed on the 109,160 cells of the 2D cortical datasets (Shi, NGN2, NPC) and divided into 20 bins of equal cell number (5,458 cells each). We found that heritability enrichment was not uniformly distributed across the bins. Instead, we observed a significant increase in the signal by S-LDSC from bin 14 onwards including for traits such as schizophrenia, educational attainment and substance abuse (**Fig. 4c**; **Supplementary Fig. 13; Supplementary Data 6, 7)**. scDRS also found earlier signals, for intracranial volume (bins 1–7 and 11; by scDRS only) and for Alzheimer’s disease, autism, educational attainment and stroke (bins 6–13). The late bins (from bin 14) contain excitatory and inhibitory neurons as well as progenitors, and correspond on average to 40-51 days in culture (**Fig. 4c)**. To relate these results to individual genes, we prioritised schizophrenia risk genes with MAGMA [61], which combines the GWAS associations of all SNPs within 10 kb of a gene into a gene-level association (Methods), and followed the expression of 49 of them along the cortical excitatory lineage **(Supplementary Fig. 14c).**

The same late neuronal enrichment pattern was observed also in the other systems. In 2D midbrain cultures, dopaminergic neurons were enriched for multiple brain related traits including schizophrenia, intelligence and bipolar disorder; along the dopaminergic lineage, these traits were significant in the late bins 16–20 by S-LDSC, and intelligence and bipolar disorder also by scDRS **(Supplementary Fig. 15)**, and cortical thickness by scDRS alone, at the threshold (q = 0.0495), in bins 16–18. Parkinson’s disease showed enrichment in late, dopaminergic stages of the 2D midbrain trajectory (S-LDSC). In the first-trimester fetal brain, most enrichment was seen in excitatory neurons, with psychiatric traits being associated with both excitatory and inhibitory neuron classes, and Parkinson’s disease (scDRS, by region) with the midbrain neurons that include the dopaminergic neurons **(Supplementary Fig. 16)**. Sensitivity analyses supported these results (**Methods; Supplementary Fig. 17**). None of the non-brain negative controls had a significant cell type or bin by S-LDSC or scDRS in any system **(Supplementary Fig. 18)**. Across all disease-trait × group pairs, scDRS and S-LDSC z-scores agreed (Spearman ρ = 0.53, 2,362 pairs), and no control was significant in both methods **(Supplementary Fig. 19).**

We also tested whether genes implicated in rare developmental disorders (Gene2Phenotype definitive genes, n = 607) were cell type-specific **(Supplementary Data 8)**. Enrichment was significant in all 2D datasets and across organoid datasets (FDR < 0.05; **Supplementary Fig. 14a**), and no cell type separated clearly from the others. Outer radial glia showed most significant enrichment in two of the six datasets tested (Shi, pooled and Neaverson NPCs; **Supplementary Data 8**) and by fold enrichment in one. Across cell types, the enrichment significance tracked the number of genes each cell type expressed rather than the fraction of developmental disorder genes with no change upon restriction to loss-of-function-intolerant genes (LOEUF < 0.3, gnomAD v4.1, n = 64) **(Supplementary Fig. 14b)**. Rare developmental disorder genes are therefore broadly expressed across progenitors and neurons in these cultures, whereas common-variant heritability of brain-related traits is cell type- and developmental stage-specific. scDRS results for the rare-variant gene sets (SFARI, Fu et al., Kaplanis et al., DDG2P and SCHEMA) are given in Supplementary Data 7. For each trait, the cell types and stages supported by both methods are summarised as recommendations for disease modelling in **Supplementary Data 1**.

## Discussion

iPSC-derived neuronal models have become central tools for investigating human brain development and for mapping genetic risk to molecular and cellular phenotypes. However, systematic benchmarking across culture formats, even from publicly available datasets, remains limited. Here, we constructed a single-cell atlas of 2.90 million human cells by integrating transcriptomic data from newly generated and previously published 2D neuronal models with 3D brain organoids and fetal brain, primarily representing the cortex and the midbrain. This allowed us to compare cell type composition, developmental fidelity and the capacity of each system to capture disease heritability.

Our findings show that common-variant risk for brain-related traits is specific to both cell type and developmental stage, and that short-term 2D cultures produce these disease-relevant cells and stages as well as time-matched 3D cultures. Heritability for schizophrenia, bipolar disorder, major depressive disorder, ADHD, PTSD, educational attainment, intelligence, neuroticism, and smoking initiation was concentrated in telencephalic excitatory neurons both in 2D cultures and organoids (**Fig. 4a, b)**, and excitatory-neuron estimates did not differ between 2D cultures, organoids, and fetal brain (**Supplementary Fig. 12**).

Our integration and annotation strategy showed that both 2D and 3D models generate the major neurodevelopmental lineages, with transcriptional profiles most closely aligned to the first-trimester fetal brain, as previously reported for organoids [10] (**Fig. 1i)**. Regional identity separated samples more than culture format did (Fig. 1i). This extends previous observations that organoids broadly recapitulate fetal gene expression programs [7], [10], [12] and finds no detectable difference in fidelity between 2D cultures and organoids. Mapped to fetal developmental time, 2D cultures mostly resembled post-conception days 35–48 (**Fig. 2b)**.

Beyond static composition, 2D cultures followed developmental trajectories in both cortical and midbrain lineages and projection onto a fetal corticogenesis reference graph was consistent with alignment to *in vivo* developmental neighbourhoods **(Supplementary Fig. 5),** mirroring the transcriptional dynamics of fetal neurogenesis [57]. The midbrain cultures also produced a substantial serotonergic, ependymal, and astrocytic population **(Supplementary Fig. 7j–m)**, and NGN2-induced neurons had a peripheral rather than a central nervous system identity where an identity could be assigned (**Fig. 3; Supplementary Fig. 10)**. NGN2-based systems need additional patterning, such as co-expression of *EMX1* or *FOXG1* or combined SMAD and WNT inhibition, to produce cortical neurons [62]. This bears on how each protocol is used for disease modelling.

Direct molecular comparison between 2D and 3D excitatory neurons within the same atlas revealed a consistent functional divergence (**Fig. 2f, g)**. Neurons from organoids showed enrichment for synaptic signalling and activity-related programs, but also for hypoxia, TNFα signalling, and glycolysis signatures of metabolic stress that have been reported at the whole-organoid level [9], [53]. Organoid dissociation takes longer than monolayer harvest and can itself induce stress genes, and the two sources of stress contributed to different terms **(Supplementary Fig. 8d, e)**: the TNFα term was carried by immediate-early genes, as expected for a dissociation response, whereas the glycolysis term was carried by targets of hypoxia-inducible factors (HIF) and contained no immediate-early or heat-shock genes. Some of the apparent stress biology is therefore a dissociation artefact, but the glycolytic programme is consistent with genuine hypoxia in the 3D microenvironment. Hypoxia was higher in organoid neurons at early and intermediate stages of the cortical lineage (**Supplementary Fig. 4c**) and in both the cortical and the midbrain comparisons **(Supplementary Fig. 2c)**, indicating a general property of the three-dimensional culture environment rather than a lineage-specific effect. Neurons from 2D cultures, by contrast, retained stronger activation of developmental patterning and cholesterol biosynthesis programs, a pathway required for membrane expansion during neuronal growth [52].

A central finding of this study is that disease heritability is not uniformly distributed across cell types or differentiation states *in vitro*. Using two complementary methods, S-LDSC and scDRS, we identified telencephalic excitatory neurons as the most consistently enriched cell type for bipolar disorder, major depressive disorder and educational attainment across 2D, 3D and fetal systems, and by S-LDSC also for schizophrenia (**Fig. 4a, b; Supplementary Figs 11c and 16a**). This is consistent with findings from primary brain tissue demonstrating that schizophrenia heritability is concentrated in cortical excitatory and inhibitory neurons [17], [22], [23] and extends them to iPSC-derived models across both culture formats within a single harmonised atlas. Single-cell disease-relevance scores were in agreement **(Supplementary Figs 13 and 19)**.

Pseudotime-resolved S-LDSC indicated that disease heritability is structured along differentiation, with no significant enrichment in the bins dominated by day-20 progenitors and enrichment for brain-related traits such as schizophrenia, educational attainment, and substance use in the later bins, which contain neurons as well as progenitors (**Fig. 4c)**. These findings align with stage-resolved analyses of primary fetal tissue implicating developing neuronal populations in schizophrenia risk [59]. Cultures sampled only at early, progenitor-dominated stages may therefore not capture the full extent of common-variant polygenic risk for these traits.

Rare and common genetic risk showed different patterns. Genes implicated in developmental disorders by rare, high-impact variants were expressed broadly across progenitors and neurons **(Supplementary Fig. 14a, b)**, whereas common-variant heritability for brain-related traits was concentrated in excitatory neurons. Among genes prioritised for schizophrenia, some were highest in early, progenitor-rich pseudotime but most were highest late **(Supplementary Fig. 14c)**, consistent with reports that genes carrying rare *de novo* mutations in schizophrenia are expressed earlier in development, in proliferating cells, than genes implicated by common variants [63].

Associations found by both methods, such as those of bipolar disorder, major depression, educational attainment, intelligence, and smoking initiation in cortical excitatory neurons, are the most robust, and the recommendations for disease modelling (**Supplementary Data 1**) are based on this agreement. In practice, how cells were grouped determined how clear the signal was. For heritability mapping in *in vitro* data, we therefore recommend analysing each lineage separately, annotating cell types finely enough to separate progenitors from neurons, and ordering cells by both pseudotime and culture age, so that enrichment can be placed at a differentiation stage rather than averaged across a mixed population (**Fig. 4c; Supplementary Fig. 15**). Negative-control traits should be tested in the same groups (**Supplementary Fig. 18**), and results confirmed by two methods.

Several limitations constrain the interpretation of these results. Culture format cannot be fully separated from the harvest and processing differences intrinsic to each geometry, since organoid dissociation is necessarily more prolonged than monolayer harvest and the organoid datasets used different dissociation protocols. The 2D arm rests on few independent datasets: the cortical comparison of 2D and 3D neurons drew on six 2D samples from two datasets, and the dopaminergic dataset contributes most 2D cells and has no counterpart among the organoids, so regional identity and format could not be separated for the midbrain lineage. Compositional comparisons used broad cell classes. Pseudotime bins separated culture days in increments, and the number of bins was chosen per analysis. The atlas analysis is restricted to 7,000 highly variable genes, so some canonical markers could only be examined in the source data. All GWAS summary statistics were of European ancestry, which limits generalisability. Finally, both *in vitro* systems lack key physiological components present in the developing brain, including vasculature, microglia, and cerebrospinal fluid signalling, which limits their capacity to model later-stage or non-neuronal aspects of neurodevelopment.

More broadly, the disease-relevant biology that can be captured *in vitro* depends on the developmental stage that is sampled, the resolution of the cell type annotation, and the analysis applied to it. This atlas shows that 2D iPSC-derived neuronal cultures capture core developmental programmes and are able to produce the specific cell types that carry common-variant risk for brain-related traits. Comparative analyses between 2D and 3D systems show high transcriptomic similarity and similar enrichment for disease risk, with the caveat that the heritability comparisons used organoids of 80 days or younger to match the 2D culture window. However, while organoids can be maintained for protracted times in culture, this comes at the cost of increased intrinsic variation and lowered scalability. Therefore, future studies will need to balance the trade-off between power or scalability (number of donors or genetic perturbations to map common-variant risk) and maturity and diversity of cell types produced. While organoids may be needed for modelling later developmental stages or tissue architecture, we have shown that for many brain-related traits, short-term 2D cultures are a developmentally faithful and viable model.

## Methods

### Data and study design

We assembled a single-cell transcriptomic atlas of 2,900,686 cells from 916 samples and 363 donors, spanning *in vivo* fetal brain, *in vitro* 3D organoids, and *in vitro* 2D iPSC-derived cultures (**Supplementary Table 1**). The atlas combines published data with data generated as part of this study. After integration, cells were assigned to eight batches: fetal first trimester (1,658,580 cells), dopaminergic midbrain 2D (828,592), organoids (200,000, subsampled from ∼1.7 million), cortical 2D (63,067), fetal second and third trimester (59,650), cortical 2D new (OT; 29,248), cortical 2D NPC new (10,069), and NGN2 2D (51,480).

### Fetal data (*in vivo*)

Braun *et al.* 2023 (first trimester) [27]: Our principal *in vivo* reference (DOI: *10.1126/science.adf1226*; data: Processed data, CZ CELLxGENE Discover collection *4d8fed08-2d6d-4692-b5ea-464f1d072077*; Raw sequencing, EGA *EGAS00001004107* (managed access)). The published resource comprises 26 brain specimens collected between 5 and 14 post-conception weeks, spanning 340 unique samples. We converted post-conception weeks to days, excluded cells and genes with fewer than three observations, and retained 1,658,580 cells spanning 18 timepoints. The original 12 cell-type annotations (Neuron, Neuroblast, Neuronal IPC, Radial Glia, Glioblast, Oligodendrocyte, Fibroblast, Neural Crest, Placode, Immune Cell, Vascular Cell, Erythrocyte) and 10 region annotations (Head, Brain, Forebrain, Telencephalon, Diencephalon, Midbrain, Hindbrain, Pons, Cerebellum, Medulla) were retained, and label transfer from this dataset was used to validate annotations across the atlas (batch key “fetal”).

Velmeshev *et al.* 2023 (second and third trimester) [28]: Cortical scRNA-seq spanning second trimester to adulthood (DOI: 10.1126/science.adf0834; data: Raw, NeMO Archive *nemo:dat-3ah9h9x*; Processed: CELLxGENE collection bacccb91-066d-4453-b70e-59de0b4598cd, and UCSC Cell Browser “Human Cortical Development” pre*-postnatal-cortex.cells.ucsc.edu)*. From the >700,000 published cells, we retained the 59,650 cells from second- and third-trimester specimens (85 samples, 43 donors). Original labels were used for validation only (batch key “Velmeshev”; assays 10x 3′ v2, v3 and multiome).

### Organoid data (*in vitro,* 3D)

He *et al.* 2024 (integrated organoid atlas) [12]: A harmonised atlas of ∼1.7 million cells spanning 24 guided and unguided protocols sampled between days 9 and 450 (DOI: *10.1038/s41586-024-08172-8*; data: Zenodo *10.5281/zenodo.14160929* (full) and *10.5281/zenodo.14161275* (cleaned per-dataset)). We subsampled to 200,000 cells while preserving the original atlas cell-type proportions (335 samples and 60 culture days; 40 named cell lines from 35–37 donors, and 14,923 cells from two studies that do not record the line). Harmonised cell-type and brain-region annotations (mapped in the original study to the Linnarsson developing-brain reference) were retained for validation but not used for our own annotation. A cortical/midbrain/other compartment column was added for compartment-specific analyses. Non–wild-type specimens (Rett syndrome) were removed, leaving wild-type cells only (batch key “Organoid”). The full list of constituent organoid protocols is provided in **Supplementary Table 2**.

#### Robustness to organoid subsampling

The atlas contains 200,000 of the 1,770,578 cells in the Human Neural Organoid Cell Atlas. To test whether this subsample affected the 3D results, we drew random subsets of the 1,586,886 HNOCA cells with integer counts (three draws of 200,000 cells, and one each of 500,000, 1,000,000 and all cells). Each draw was annotated with Snapseed, restricted to cortex-fate cells of up to 80 days of culture, and analysed with the same S-LDSC settings as above, with marker sets defined as the top 10% of significant genes per cell group (a separate comparison; the primary analysis uses the top 30%). Enrichment for schizophrenia, bipolar disorder and major depression in telencephalic excitatory neurons remained significant in every draw (q < 0.05), and none of the four control traits was enriched in any draw **(Supplementary Fig. 20)**. PTSD was significant in two of the three 200,000-cell draws and when all cells were used, and 16 of the 24 published 3D associations met the pre-specified replication rule; migraine in non-telencephalic inhibitory neurons did not replicate (**Supplementary Fig. 20c**). In the same draws, transcriptomic similarity of 3D samples to first-trimester fetal brain did not change (median r 0.773–0.782), the 2D − 3D difference (2D samples of the integrated atlas) stayed undetectable (coefficients −0.006 to 0.004, all 95% CIs including 0), and 3D cultures contained more neurons than progenitors in every draw.

### 2D culture data (*in vitro*)

The 2D component comprises five published datasets and two datasets generated as part of this study.

<u>Cortical neurons, Shi protocol (Sundaresh *et al.* 2025</u> [29]). 63,067 cells from six iPSC lines of four donors (24 clone labels; 7 samples) differentiated with the Shi et al. 2012 cortical protocol [30] and sampled at days 20, 40 and 70 (DOI: 10.7554/eLife.102578, Data: *<u>zenodo.13365036</u>*). Original cell-type labels were withheld from analysis and used only for validation (batch key “Shi lines”).

<u>NGN2 rapid induction, Frega protocol (Lin *et al.* 2021)</u> [32]. 32,418 cells generated by NGN2-driven rapid neuronal induction (induction protocol: Frega *et al.* 2017 [31]; data: Lin *et al.* 2021, DOI: 10.1016/j.stemcr.2021.07.006, Data: *ArrayExpress E-MTAB-10632*; multi-line data: Mendeley Data 10.17632/y3s4hnyvg6.1). The time course spans 11 samples (h0, h6/12, d1, d2, d5, w2, w4, w5) of the 409B2 iPSC line. The multi-line data add day-35 cells of a 409B2 clone (1,651) and of the SC102A1 line (1,213); a second 409B2 library that duplicated the day-35 time-course sample was not used (batch key “ngn2”; 10x 3′ v2).

<u>NGN2 rapid induction (Schörnig *et al.* 2021)</u>[33] 4,062 cells of NGN2-induced neurons of the SC102A1 iPSC line, sampled at days 14 and 35 (Data: ArrayExpress E-MTAB-9233) [33]. The deposit shares sequencing runs with Lin *et al.* 2021; cells present in both were matched by barcode and kept from Lin *et al.*, and cells of chimpanzee, bonobo and the H9 embryonic stem cell line were not used. The cells were added to batch “ngn2” after integration.

<u>NGN2 rapid induction (Liang *et al.* 2026)</u> [34] 15,000 nuclei of day-35 NGN2-induced neurons from 31 control iPSC lines [34] (Data: GEO GSE286488 (SuperSeries; libraries from sub-series GSE289515, GSE289518, GSE289522 and GSE289956)). We used the eight unstimulated libraries whose pools contain only control lines. Glutamatergic nuclei were identified from marker genes (SLC17A6 and SLC17A7, against GAD1, GAD2, DLX genes and astrocyte genes), and 15,000 of them were drawn at random (seed 0) so that this single-time-point dataset did not dominate the NGN2 group. The nuclei were added to batch “ngn2” after integration.

<u>Midbrain dopaminergic neurons, Kriks protocol (Jerber *et al.* 2021)</u> [36] 828,592 cells from population-scale dopaminergic differentiation (228 donors, 115 samples; DOI: *10.1038/s41588-021-00801-6*, Processed counts, Zenodo 10.5281/zenodo.4651413, Managed access, EGA study *EGAS00001002885, dataset EGAD00001006157*), following a floor-plate ventral-midbrain protocol derived from Kriks *et al.* 2011. Cells were sampled at days 11, 30 and 52 (batch key “dopaminergic”; midbrain).

<u>Cortical neurons, Shi protocol — new data (“OT”).</u> 29,248 cells from 18 donors (10 samples) differentiated with the Shi *et al.* 2012 cortical protocol [30] and sampled at days 20, 38 and 67 (grouped with days 40 and 70 in the analyses). Pooled 10x libraries from multiple donors were demultiplexed and doublets/multiplets removed by donor deconvolution with demuxlet using previously generated HipSci SNP-genotyping arrays and whole-exome sequencing. Experimental methods are described under Experimental methods for newly generated datasets (batch key “Shi Pooled”).

<u>Cortical NPC, Neaverson protocol — new data (“NPC_COR”)</u>. 10,069 cells generated with a neural progenitor cell expansion protocol (Neaverson et al. 2022 [38]; DOI: 10.3389/fcell.2022.1023340), from the kolf_2 (ARID2-corrected) line and CRISPR-edited wild-type clones (two parental and four edited clones of one donor), collected at day 20 as a single CellPlex-multiplexed sample. Experimental methods are described under Experimental methods for newly generated datasets (batch key “NPC_COR”).

### Experimental methods for newly generated datasets

#### Human iPSC culture

In total, 18 wild-type iPSC lines from the HipSci Consortium[1], [64] were used in this study (**Supplementary Table 4**). The cell lines were acquired from the European Collection of Authenticated Cell Cultures (ECACC, UK) and the Wellcome Trust Sanger Institute (Hinxton, UK). The iPSCs were cultured antibiotic-free in feeder-free conditions (E8 media) in line with best practices from HipSci [65] and as described in Sundaresh et al. [29].

#### iPSC pool establishment and culture

Samples ‘Shi, pooled D20’ were differentiated as cell villages (referenced as ‘pools’, pool composition in **Supplementary Table 4**). Confluent iPSCs (60–70%) were washed with DPBS−/−, dissociated in Accutase (5 min, 37 °C), resuspended in Essential 8 with Y-27632 (10 µM), and counted with Trypan Blue or AO/PI. Equal numbers of cells per line were combined, and 30,000 cells/cm² were plated onto vitronectin-coated plates (1:100 in DPBS−/−) in E8 with Y-27632 (10 µM) for the first 16–24 h, then in E8/E8 Flex. Pools were maintained as three technical replicate wells, recombined and re-split at each passage to minimise well-specific effects.

#### Neuronal differentiation

For NPC inductions, the kolf_2 (ARID2-corrected) line and its sub-clones (n=4, kolf_2_WT1-4) were differentiated using the Neaverson et al. protocol: induced, frozen (d14), thawed, maintained and passaged (d18), and collected at d20. For cortical neuron inductions ‘Shi, pooled D20’ we followed the Shi *et al.* protocol as in Sundaresh *et al.*, with modifications: samples ‘Shi, pooled D40-70’ (**Supplementary Table 4**) were cultured on Geltrex until d17 then passaged onto laminin, with dual-SMAD inhibition by SB431542 (10 µM) and dorsomorphin (1 µM); passaged on d12, d17, d21 (Dispase II) and d26 (Accutase); frozen at d29, thawed, and 10⁶ cells plated per 12-well; processed for scRNA-seq at d38 and d67. Remaining samples used SB431542 (10 µM) and LDN-193189 (200 nM) for dual-SMAD inhibition; Pool10 was passaged at d11 by scraping rather than Dispase II.

#### Single-cell RNA-sequencing

Libraries were prepared as in Sundaresh *et al.* Individually differentiated lines were pooled in equal proportions at the time of library preparation; all samples targeted 10,000 recovered cells.

Gene expression was profiled on the 10x Genomics Chromium Single Cell 3′ platform (Next GEM v3.1 Dual Index). Sample ‘Kolf2_CellPlex’ (**Supplementary Table 4**) used the 3′ CellPlex kit since it contained clonal lines with the same genetic background. Libraries were sequenced on Illumina NovaSeq 6000 (28 bp Read 1, 10 bp i7, 10 bp i5, 90 bp Read 2). Reads were processed with Cell Ranger v7.2.0 (mkfastq with bcl2fastq v2.2.0; count; aggr), aligned to GRCh38; CellPlex samples were demultiplexed with cellranger multi.

#### Data preprocessing and integration

To enhance data quality and consistency across the datasets, we implemented several preprocessing steps using python v3.13.2 and scanpy v1.10.4. We removed cells expressing fewer than 100 genes to eliminate insufficiently captured profiles. Similarly, we excluded genes detected in fewer than three cells. We identified and removed outlier cells based on quality control metrics, specifically those related to the distribution of mRNA content and mitochondrial DNA. We excluded cells exhibiting abnormally low (<1,500) or high (>6,000) feature counts as potential doublets. Additionally, cells with an excess of mitochondrial reads (>15%) were considered compromised and we also removed them.

For each dataset separately, we log-normalized the counts and stored them in a designated ‘log_norm’ layer. We then computed a 50-dimensional representation and performed principal component analysis (PCA) to reduce the dimensionality. Following PCA, we applied the Leiden clustering algorithm with a resolution of 1.1 across all datasets to identify distinct cellular populations.

The raw count matrices from the various datasets were merged using Scanpy 1.10.4 into a harmonized dataset. We utilized a gene symbol dictionary based on NCBI and HGNC databases. Upon integrating the gene matrices, we identified 15,000 genes shared across the samples. We then selected 7,000 highly variable genes (flavor = ‘seurat_v3’), as recommended for integration benchmarks [41]. This selection process is suggested to improve the performance of data integration methods by balancing the removal of batch effects against the preservation of biological variation. We harmonized the metadata and retained the same obs columns.

#### Pre-integration annotation (Snapseed)

Datasets were annotated prior to integration using Snapseed (https://github.com/devsystemslab/snapseed), which assigns labels hierarchically from marker genes across five levels. We used a modified version of the marker-gene list from He *et al.* 2024 (available on GitHub: https://github.com/devsystemslab/HNOCA-tools). Snapseed takes Leiden clusters and a normalised matrix (the *log_norm* layer) as input. It was applied to all datasets including the fetal reference, and the resulting labels were compared against each dataset’s original labels for validation.

#### Integration (scPoli)

Datasets were integrated with scPoli [39], a semi-supervised generative model combining a conditional variational autoencoder backbone with a prototype-based cell-type-supervised component, implemented in scArches (https://github.com/theislab/scPoli_reproduce)[39]. The condition key was the dataset-level batch label, sample ID, and assay. Cell-type supervision used the first three Snapseed annotation levels as label keys. The conditional embedding dimension was set to 5. Latent dimension (10), dropout rate (0.05), reconstruction loss (negative binomial), layer normalisation and the hidden layer architecture were left at the scArches defaults. The model was trained for 7 epochs, of which the first 5 were pretraining without the prototype loss, with eta 10 and a learning rate of 1e-3. Unlabelled prototype training was disabled. An early stopping criterion on the validation prototype loss was configured with a patience of 20 epochs; the run completed all 7 epochs, so the criterion was not reached.

Latent representations were taken as the posterior mean. A neighbourhood graph was computed on the scPoli embedding with the default of 15 neighbours, and cells were clustered with the Leiden algorithm at the resolution of 1.1. The scPoli latent space was used for all downstream UMAP visualisation, trajectory inference and pseudotime computation. Merged hierarchical annotations (Snapseed levels 1 to 5 combined into a unified column) were used for cell-type-resolved analyses including S-LDSC.

#### Reference-based label transfer

To validate Snapseed annotations, fetal-reference cell-type and brain-region labels [27] were projected onto the remaining datasets using the scArches query-mapping framework with scVI and scANVI (scvi-tools v1.4.1; [66]). The reference model was trained on the first-trimester fetal dataset alone, over the 7,000 highly variable genes selected during integration, using raw counts. Architecture followed the scArches recommendation for query mapping, with two hidden layers, layer normalisation in both encoder and decoder, batch normalisation, covariate encoding enabled and a dropout rate of 0.2. Latent dimension and hidden layer width were left at the scvi-tools defaults of 10 and 128. The reference model was trained for 100 epochs. Query datasets were then mapped with weight decay set to zero, and trained for 200 epochs.

Two independent scANVI models were fitted on top of the scVI reference, one using the Braun CellClass annotation as the label key and one using the Braun Region annotation, each with an “Unknown” unlabelled category. Both were trained for 20 epochs on the reference with 100 cells sampled per label, then for 100 epochs on the query with weight decay set to zero. Cell-type and brain-region assignments for every query cell were obtained from the scANVI classifier head.

Marker-based and transferred annotations were compared at Snapseed level 1 against the Braun CellClass labels, as a confusion matrix normalised within predicted class. Cell-type agreement was 81.6% overall and ranged from 74.0% to 96.4% across the in vitro datasets (median 82.9%), and brain-region labels agreed for 95.2% of scoreable cells (479,358 of 503,292), as reported in **Results**.

#### Integration benchmarking

Before selecting a final integration method, scANVI [67], scPoli [39], harmony [68], scVI [40], Scanorama [69], ComBat [70] and Seurat reciprocal PCA [71] were each run on the same 7,000 highly variable gene object using batch key ‘batch’ and, for label-aware methods, cell-type labels from the first three Snapseed annotation levels. Integration quality was assessed with the scIB framework [41]; scib-metrics v0.6.1 computing ASW, cLISI, kBET and ARI on a 300K test subset of the merged datasets. scPoli achieved the highest overall score and was selected for the final integration (**Supplementary Fig. 1e**). As an unsupervised control, a scVI model trained on the same data without label supervision recovered the same lineage-dominated organisation as the label-aware embedding **(Supplementary Fig. 1f)**. Cross-study mixing was visualised on per-dataset UMAPs, and principal component analysis was performed on batch-level mean expression profiles to confirm a continuous distribution with no isolated outliers.

#### Transcriptomic similarity and global expression analysis

Mean expression profiles were computed per dataset across all cells for each gene. Pairwise Pearson correlations were calculated to build a correlation matrix (min–max scaled for visualisation), and PCA was performed on the pseudobulked dataset-level mean matrix (top 7,000 HVGs; scikit-learn v1.9) to assess global structure and residual batch effects. To compare cell-type composition between *in vitro* models and the fetal reference, we computed a compositional match score over shared Level 1 cell types: per cell type, the absolute difference in proportion between *in vitro* and fetal datasets was summed across cell types, subtracted from 1, and multiplied by 100 (0% = no overlap, 100% = identical). Unmatched for culture duration, 2D cultures matched the fetal reference at 80.9% and 3D at 90.7%.

Transcriptomic fidelity to the fetal brain was quantified at the level of the biological sample rather than the dataset or the batch. Counts were pseudobulked per SampleID and correlated with the first-trimester fetal reference by Pearson correlation over the 7,000 highly variable genes of the atlas and, as alternatives, the 2,000 or 5,000 genes most variable within the fetal reference alone. Correlations were computed on both log-normalised and corrected counts. The equivalence margin shown in Fig. 1h (±0.0196) was fixed before the analysis as one tenth of the gap between the first-trimester and later-gestation references. Two one-sided tests against this margin did not establish equivalence (P = 0.42). The difference between formats was estimated with a linear mixed model including constituent dataset as a random effect, and a 95% confidence interval was obtained by cluster bootstrap, resampling datasets and then samples within the dataset (**Fig. 1h; per cell class, Supplementary Fig. 8a).**

#### Time-matched comparison of cell type composition

To disentangle culture format from culture duration, each organoid sample was pseudobulked and correlated by Pearson correlation against both the first-trimester reference [27] and the second and third trimester reference [28], over 7,000 HVG. Each sample was assigned to whichever reference it matched more closely, and the samples assigned to the first trimester were retained, 146 of the 258 with at least 200 cells. These corresponded to organoids cultured for 80 days or fewer, so the 80-day figure is an outcome of the matching rather than an imposed threshold. Per-sample correlations against both references, with culture day, are shown in **Supplementary Fig. 8f**.

Cell type composition differences between culture systems were then tested on the time-matched subset. Cell-type proportions were computed per sample over the Level 1 classes present in both formats, and samples with fewer than 100 cells were excluded. Differential abundance was tested with *propeller* (speckle v1.8.0, R 4.5.2) using an arcsine square root transform, with culture format as the variable of interest and Benjamini-Hochberg correction across classes. Because no constituent dataset contributes samples to both formats, samples within a dataset are not independent. *Propeller* was therefore run both without and with constituent dataset as a random block, and both results are reported. Confidence intervals on the difference in mean proportion were obtained by cluster bootstrap, resampling datasets and then samples within dataset over 2,000 resamples, and the effective sample size implied by the intra-dataset correlation is reported alongside **(Supplementary Fig. 8b, c)**.

As a confirmatory analysis, differential abundance was also tested with scCODA (v0.1.9; 20,000 Hamiltonian Monte Carlo draws, target FDR 0.05, seed 0), a Bayesian compositional model. Neural progenitors were selected as the reference class by scCODA’s automatic reference selection, and independently showed the lowest coefficient of variation across samples (0.607, against 0.811 and 2.029), so all effects are expressed relative to that class. Models were fitted twice, treating individual samples as replicates and treating constituent datasets as replicates (counts summed within each dataset or protocol).

#### Mapping to fetal developmental time

Each *in vitro* cell was compared with first trimester fetal cells [27] of the same class and region: progenitors with fetal progenitors, neurons with fetal neurons, cortical cultures with forebrain cells, and floor-plate cultures with midbrain cells. Up to 2,000 fetal cells were sampled per age, region and class. Expression of the 6,588 genes shared by the atlas and the complete NGN2 dataset was normalised to counts per 10,000, log-transformed and scaled with the fetal mean and standard deviation. A principal component analysis (30 components) was fitted on the fetal cells only, and in vitro cells were projected into it without integration. Each in vitro cell was given the median age of its 20 nearest fetal cells, and each sample, cell class and culture day was summarised by the median over its cells (**Fig. 2b; Supplementary Fig. 3a)**. Accuracy was estimated by mapping each fetal donor after removing it from the reference (mean absolute error 3.8–7.0 days, depending on the reference; **Supplementary Fig. 3b**). Progression was tested with a linear mixed model of mapped age on culture day and cell class, with dataset as a random intercept, and, for the single-dataset floor-plate lineage, with ordinary least squares and standard errors clustered by sample. Significance was also checked by shuffling culture days among samples within each dataset (1,000 permutations). Neurons and progenitors were compared within samples with a mixed model including dataset × culture day as fixed effects and sample as a random intercept. An earlier correlation-based mapping of pseudobulk profiles to fetal ages (Pearson correlation with 18 fetal age profiles) is shown for comparison in **Supplementary Fig. 3f, and the same correlation against matched and whole-tissue references in Supplementary Fig. 3c.**

#### Trajectory inference and pseudotime

For the cortical excitatory lineage, cells were selected by annotation and by dataset. Cells of the cortical excitatory lineage were taken from the 2D cortical datasets (Sundaresh et al., the newly generated pooled lines, the three NGN2 datasets, and NPC): outer radial glia (oRG), telencephalic NPC, late intermediate progenitor cells (IPC_late) and excitatory neurons, removing excitatory neurons annotated as non-telencephalic. This gave 66,500 cells: 54,840 oRG, 3,547 telencephalic NPC, 2,655 IPC_late and 5,458 telencephalic excitatory neurons, so the lineage is dominated by the progenitor compartment and its early portion represents a broad radial glial pool rather than a narrow starting state. A neighbourhood graph was built on the scPoli latent representation (50 neighbours, 10 components; Scanpy 1.11.5, seed 0), and pseudotime was computed with the root set to the cell with the highest TOP2A count (CTTCAATCATGACAAA_Day_20_Pool1, a day-20 oRG cell from the Sundaresh et al. dataset; TOP2A = 307, a unique maximum).

For the midbrain dopaminergic lineage, cell types for the dopaminergic dataset were taken from the per-cell annotation of Puigdevall et al. [37], matched to the atlas on cell barcode and sample identifier. The lineage comprised proliferating floor-plate progenitors, floor-plate progenitors, neuroblasts and dopaminergic neurons. Diffusion maps were computed on principal components of this dataset (15 components, 50 neighbours; Scanpy 1.12.1, seed 0), because the scPoli latent space separated the neuronal population from the progenitors more than it ordered them. Pseudotime was defined as the rank-normalised first diffusion component, oriented from progenitors to neurons; DPT rooted on the same graph ordered the cell types poorly (Spearman 0.37 with cell-type order, against 0.92). Cells were divided into 20 bins of equal size **(Supplementary Fig. 7a–f)**.

As for the pseudotime for heritability and meta-module analyses, in the 2D cortex (**Fig. 4c)**, pseudotime was computed on all 109,160 cells of the 2D cortical datasets, without the lineage filter used above, and divided into 20 bins of equal cell number (5,458 cells each). For the meta-module comparison **(Supplementary Fig. 6)**, pseudotime was computed separately for the 2D cortical cells (109,160) and the 3D cortical organoid cells (127,272) and each divided into 20 bins of equal cell number. Pseudotime-resolved S-LDSC of 3D midbrain organoids and of 2D neural progenitor cultures is shown in **Supplementary Fig. 11b**, and that of the 2D midbrain lineage in Supplementary Fig. 15b. Single-cell disease-relevance scoring along pseudotime (**Fig. 4c; Supplementary Fig. 13**) used the same 20 bins.

Projection onto a fetal corticogenesis reference **(Supplementary Fig. 5)**. The 20 pseudotime bins of the cortical excitatory lineage (labelled 00–19 in **Supplementary Fig. 5**), and bins of its neuronal and progenitor cells, were projected onto the fetal corticogenesis reference graph of NeuRoDev [49], and each bin was labelled by the subclasses of the fetal neighbourhoods it mapped to.

Meta-module scoring **(Supplementary Fig. 6)**. Meta-modules of the developing human neocortex [50] with at least 10 genes in the atlas were scored per cell with scanpy score_genes and averaged within each of the 20 pseudotime bins of the 2D cortical cells and of the 3D cortical organoid cells (see above); the profile of a biological process was the median of its meta-modules. 2D and 3D profiles were compared across bins with Spearman correlation and Benjamini–Hochberg correction across meta-modules.

#### Dynamically regulated genes (tradeSeq)

Genes dynamically regulated along each trajectory were identified with tradeSeq 1.22.0 [44] in R 4.5.2 (mgcv 1.9-3). GAMs were fitted with six knots on a single lineage, without conditions (seed 0). For the cortical lineage, 3,000 cells were sampled in proportion to cell type (minimum 50 per type) from a random 30,000 of the 66,500 lineage cells, and the genes among the 3,000 most variable genes of the lineage that were detected in at least 20 of these cells were tested (2,444 genes). For the midbrain lineage, 6,055 cells were sampled in proportion to cell type (minimum 200 per type) from the deposited raw counts, and the 2,000 most variable genes (mitochondrial and ribosomal genes excluded) plus seven marker genes, all detected in at least 20 cells, were tested (2,007 genes). Smoothed expression trends shown in the figures are the fitted GAM predictions.

**Supplementary Fig. 4d** shows the 30 genes with the highest associationTest Wald statistic. Because this statistic scales with expression level (Spearman correlation 0.791 with mean expression, n = 2,444), **Supplementary Data 2** contains results for both tests for every gene of the cortical lineage; **Supplementary Data 3** contains results for the start-versus-end test for the midbrain lineage (log fold change end − start), and **Supplementary Fig. 7g** shows the midbrain genes with the largest start-to-end change.

Because the GAMs were fitted on highly variable genes, genes outside those sets were not tested. Progenitor dynamics are described with *VIM, NES and TOP2A*, all of which are within the fitted set. In the cortical lineage, progenitor genes were progressively downregulated and late-pseudotime genes (*NEUROD2, TBR1, NEUROD6*) upregulated. In the midbrain lineage, proliferation genes (*TOP2A, MKI67, PLK1, CDC20, AURKB*) were downregulated and neuronal maturation genes (*NEFM, CAMK2B, SCN3B, BDNF, STMN2, DCX, SNAP25*) upregulated.

#### Differential expression between 2D and 3D

Differential expression between culture formats was tested on pseudobulk profiles: raw counts were summed per sample (SampleID) within a cell type, keeping profiles with at least 20 cells. For the cortex, telencephalic excitatory neurons of 2D cultures were compared with those of 3D cortical organoids (**Fig. 2e–g**). For this comparison, counts were summed per sample and pseudotime bin (the ten bins described below), keeping profiles with at least 50 cells, and the bin was included as a covariate (design ∼ bin + format). For stage-resolved results, profiles were summed within early, intermediate and late stages. For the cortical lineage, diffusion pseudotime was computed on the telencephalic excitatory neurons alone and divided into ten bins of equal cell number; bins 1–3, 4–6 and 7–10 formed the early, intermediate and late stages. Stage profiles were summed from bins with at least 50 cells; five, four and five of the six 2D samples (days 40 and 70) contributed to the early, intermediate and late stages, and organoid samples (46, 44 and 65 profiles) spanned days 28 to 180 (median 105). For the midbrain, the 2D dopaminergic lineage (Jerber et al. labels, raw counts) was compared with midbrain-tegmentum organoid cells (Fiorenzano et al. 2021) [72]of 80 days or fewer, over the genes present in both: neurons (68 2D and 16 3D profiles, design ∼ stage + format) and the whole lineage per stage (2D 38, 32 and 40 profiles; 3D 2, 12 and 5). Testing used edgeR 4.6.2 (R 4.5.2) with filterByExpr, TMM normalisation, estimateDisp and the quasi-likelihood F test (glmQLFit, glmQLFTest); positive log fold change indicates higher expression in 3D. Genes were called significant at FDR < 0.01 and |log2 fold change| ≥ 1 for the cortical comparison (**Fig. 2f; Supplementary Fig. 4b**) and at FDR < 0.05 and |log2 fold change| ≥ 1 for the stage-resolved and midbrain comparisons. Cortical results are in **Fig. 2f, g** and **Supplementary Fig. 4b, c**, and midbrain results in **Supplementary Fig. 2.**

#### Pathway and gene-set enrichment

Genes higher in 2D and genes higher in 3D were tested separately for over-representation, with all genes tested for differential expression as the background. Gene Ontology biological processes were tested with clusterProfiler 4.16.0 (enrichGO, org.Hs.eg.db 3.21.0, Benjamini–Hochberg, q < 0.05) and MSigDB Hallmark gene sets (50 sets) with clusterProfiler enricher (gene sets of 10–500 genes, Benjamini–Hochberg). Full tables, including non-significant sets, are provided as **Supplementary Data 4**; the enrichments are shown in **Fig. 2g** and **Supplementary Figs 2a, 2c and 4c**.

#### Module and regional-identity scoring

Gene modules were compiled from published single-cell atlases and marker studies of the developing human and mouse brain and peripheral nervous system **(Supplementary Data 5).** Genes absent from the 7,000 highly variable genes were not scored, and every module kept at least five genes. Counts were normalised to 10,000 per cell and log-transformed. Module scores were computed as in scanpy score_genes (v1.12.1; 50 control genes per expression bin, 25 bins, random seed 0), with expression bins defined on the mean of five equally weighted gene-mean profiles (fetal reference and each protocol), so that fetal and *in vitro* cells were scored with the same control genes. Each module was first tested on 123,936 fetal reference cells (at most 3,000 per annotated cell type; for region groups, the cell label had to match the dissected region). A module was kept if the matching fetal region or cell class had the highest mean score and an AUROC of at least 0.70 against the other groups; a hypothalamic module failed in two versions and was not used (**Supplementary Fig. 9a, b)**. A cell was called positive for a module when its score exceeded the 95th percentile of the scores of non-matching fetal cells **(Supplementary Fig. 9c).** For regional identity, each cell was assigned, among the region modules it was positive for, the one with the highest fetal-scaled score, (score − median of the non-matching fetal groups) / (mean of the matching fetal group − that median); cells positive for no region module were left unassigned, and the sensory and autonomic modules were merged as peripheral nervous system **(Supplementary Fig. 9d).**

Protocol maps and distances (**Fig. 3a)**. Raw counts were summed per protocol, pseudotime bin, pool and donor, keeping pseudobulks with at least 30 cells (3,194 pseudobulks), and converted to log2 counts per million over the 7,000 genes. Regional genes were the 53 genes of the eight region modules (PRPH and GBX2 each belong to two) and maturation genes the 23 genes of the immature neuron, mature neuron and synaptic modules **(Supplementary Data 5).** Each gene was z-scored across all pseudobulks. For the maps, principal components were computed on the 12 mean profiles (four protocols × three bins), so that each protocol and bin had equal weight, and the pseudobulks were projected onto them. The distance between two protocols in a bin was the Euclidean distance between their mean profiles divided by the square root of the number of genes. Intervals are the 2.5th and 97.5th percentiles of 1,000 bootstrap resamples of pseudobulks within each protocol and bin. As a null, 1,000 random gene sets of the same size were drawn, each gene matched to a set gene by decile of mean expression, and the change in distance from the early to the late bin was compared with the null distribution (one-sided empirical P).

Variance partition (**Fig. 3c)**. For each sample (pool × donor × culture day with at least 30 cells), the fraction of cells with the main identity of the protocol was logit-transformed with a pseudocount of 0.5 cells. Pools are the multiplexed cultures of the source datasets, in which cells of several donors were differentiated together and assigned to donors by genotype. Variance components were estimated by restricted maximum likelihood with crossed random intercepts (statsmodels MixedLM, v0.14.6): cell line, pool, culture day and dataset for the Shi protocol (79 samples, 23 lines, 17 pools) and donor, pool and culture day for the Kriks protocol (1,827 samples, 217 donors, 115 pools). Shares are each component divided by the sum of all components and the residual variance. Neaverson cultures come from a single donor; in NGN2 cultures line, source and culture day are confounded, so they were not modelled.

Pathway scores and mapped regions (**Fig. 3b).** Five developmental pathways (WNT, SHH, BMP, FGF and retinoic acid) and three neuronal features (axon guidance, synapse and ion channels), each represented by a curated KEGG list of ligands, receptors and canonical target genes, were scored per cell with scanpy score_genes and averaged within early, mid and late pseudotime bins of each protocol; scores were z-scored within each protocol across its three bins (gene lists in the code repository; see **Code availability**). Regional identity per cell is the best-matching fetal-validated module.

### Stratified LD score regression

#### Marker gene sets

Cell type labels were taken from the merged annotation level, with underscores and forward slashes removed from label strings. Cell types represented by fewer than 900 cells were excluded. Marker genes were identified per cell type with *sc.tl.rank_genes_groups* in Scanpy v1.12.1, using the Wilcoxon rank-sum test with each cell type tested against all remaining cell types on log-normalised expression (*use_raw=False*). Genes with a Benjamini-Hochberg adjusted P value below 0.05 were retained and ranked by descending log fold change, and the leading fraction of that ranked list taken as the marker set. The fraction is of the significant genes for that cell type rather than a fixed gene count, so marker set sizes differ between cell types.

Three fractions were evaluated, the top 10%, 30% and 50% of the same ranked list, so the three marker sets are nested. At 10% the enrichment pattern was reproducible across cell types but weakly enriched. At 50% the marker sets were diluted by non-specific genes and the enrichment signal was lost. The top 30% gave the strongest and most stable enrichment and was used for all primary analyses.

#### Genomic annotations

Annotations were built with make_annot.py from S-LDSC. Each marker gene was extended by 100 kb on either side of the gene body using the Gene2Pos_mod coordinate file on GRCh37 coordinates, and intersected with the 1000 Genomes Phase 3 European PLINK reference to give a binary annotation per chromosome. The control annotation was built the same way from the full set of genes present in the expression matrix, so enrichment is measured relative to the expressed transcriptome rather than to the genome.

S-LDSC used the merged Snapseed annotation (levels 1–3). Per cell type, differentially expressed genes were identified with Scanpy rank_genes_groups (Wilcoxon rank-sum test as above), filtered to adjusted P < 0.05 and ranked by log2 fold change; the top 30% of marker genes were used to build annotations. Binary annotation files were generated by extending each gene by 100 kb upstream and downstream on assembly GRCh37.p13 (GCA_000001405.14). S-LDSC (v1.0.1) was run on top of the baseline model v1.1, 1000 Genomes Phase 3 European LD scores, HapMap3 regression weights excluding the HLA region and allele frequencies from 1000 Genomes (mac5eur), for 29 GWAS traits and four non-brain negative controls (**Supplementary Table 3**). Traits were kept if their SNP heritability, estimated with S-LDSC had z ≥ 4; dementia with Lewy bodies (z = 2.2) was not analysed. Alzheimer’s disease was analysed with the 2026 GWAS without 23andMe participants [73]. Height, coronary artery disease, inflammatory bowel disease and heel bone mineral density (h2 z 14.5–18.7) served as non-brain negative controls, and 285 housekeeping genes [74] as a further scDRS control. Regression coefficients were tested one-sided, P values were corrected with the Benjamini–Hochberg method within each trait and system, and groups with q < 0.05 and a positive coefficient were called significant (**Fig. 4a–c).**

For pseudotime-resolved S-LDSC, cells along each trajectory were divided into 20 bins of equal cell number; within each bin, marker genes were identified as above and the top-ranked genes used for annotation construction (**Fig. 4c; Supplementary Figs 11b, 13, 15**). The cortex trajectory uses all 109,160 cortical cells, 20 bins of equal cell number and all 29 traits. To assess the effect of annotation resolution, S-LDSC was repeated using high-level reference-transferred labels versus the merged hierarchical annotation.

As a sensitivity analysis, the 2D cortical bin gene sets were rebuilt from up-regulated genes only (125–237 genes in bins 17–20, against about 1,300 in the published sets) and S-LDSC was repeated (**Supplementary Fig. 17a**).

For the 2D midbrain cultures of Jerber *et al.* [36], S-LDSC was run on two groupings: the 12 cell types of the source study’s annotation, leaving out cells without a published label, and the 378,937 cells of the dopaminergic lineage (proliferating floor-plate progenitors, floor-plate progenitors, neuroblasts and dopaminergic neurons) divided into 20 bins of equal size along diffusion pseudotime, numbered 1–20 from the start to the end of the trajectory. Marker gene sets were built as for the other panels: up to 10,000 cells per group were sampled, each group was tested against the other groups of its grouping (Wilcoxon rank-sum test), genes with adjusted P < 0.05 and a positive log fold change were ranked by log fold change and the top 30% kept, with the 7,000 atlas genes as background. Annotations, LD scores and regressions followed the other panels.

#### scDRS

Single-cell disease-relevance scores were computed with scDRS v1.0.2 [21]. For each trait, gene-level association was computed with MAGMA v1.10 [61] from the same summary statistics used for S-LDSC, with SNPs assigned to genes (NCBI37.3) within 10 kb on each side and the 1000 Genomes European reference; the 1,000 genes with the highest MAGMA z-score formed the gene set, weighted by z-score. Cells were scored on raw counts of a 12,395-gene version of the atlas (the genes present in every source dataset of the integrated atlas, rather than the 7,000 integration genes) in four panels: 2D cortical cultures (109,160 cells), cortical organoids up to day 80 (64,273 cells), 2D midbrain cultures (828,592 cells) and first-trimester fetal brain (1,658,580 cells). Covariates were log(1 + number of detected genes) and a batch term (dataset for 2D cortical cultures, protocol for organoids, 10x chemistry for fetal cells; none for the midbrain panel, a single dataset in which each sample is one culture day). Each cell was scored against 1,000 control gene sets matched on mean expression, expression variance and gene length (six bins from < 20 kb to > 500 kb); without length matching, every trait including height peaked in the same early 2D bins. Group association was tested by cell type and pseudotime bin, and for fetal cells also by class, region and age, with P from the Monte Carlo z-score and Benjamini–Hochberg correction within each trait and panel; groups with q < 0.05 and a positive score were called significant. Agreement with S-LDSC was the Spearman correlation between scDRS and S-LDSC z-scores over the groups shared by both analyses (**Supplementary Fig. 19**). Rare-variant gene sets (SFARI score 1, 245 genes [75] SFARI Gene, https://gene.sfari.org, accessed 16 November 2026; Fu *et al.* 2022 autism genes [76], 185; Kaplanis *et al.* 2020 developmental-disorder genes [77], 285; DDG2P neurodevelopmental genes [78] Gene2Phenotype, https://www.ebi.ac.uk/gene2phenotype, DDG2P release 2026-10-28, definitive or strong genes with a developmental delay, intellectual disability or seizure phenotype, 859; SCHEMA schizophrenia genes [79], 32) were scored with equal weights. As sensitivity analyses for schizophrenia, bipolar disorder, Parkinson’s disease, and height, four alternative analyses were performed using the following gene sets: (i) top 500 genes, (ii) top 2,000 genes, (iii) top 1,000 genes after removing genes in the MHC (chr6:25–34 Mb) and the 17q21.31 inversion (chr17:43.4–44.9 Mb), and (iv) control gene sets not matched on gene length; and for the midbrain panel, control genes matched on the 378,937 dopaminergic-lineage cells only. Midbrain bins 16–20 were also tested as one pooled group in versions i–iii and with lineage cells only. An analysis was considered to support a result only if height had no significant result using the same panel (**Supplementary Fig. 17b, c**).

Sensitivity analyses. Because the bin gene sets were ranked by fold change, later sets also contained genes ranked lower within their bin. With up-regulated genes only, schizophrenia, bipolar disorder and major depression remained significant in the late bins, while PTSD and substance abuse were no longer significant (**Supplementary Fig. 17a**). In the five scDRS variants, each with height as control, schizophrenia was significant in 2D and 3D telencephalic excitatory neurons once MHC and 17q21.31 genes were removed (q < 0.001 and q = 0.016), and the pooled dopaminergic bins 16–20 were enriched for Parkinson’s disease in all four variants that tested them as one group (P = 0.0003–0.033), with height not significant (**Supplementary Fig. 17b, c**).

#### MAGMA gene prioritisation

Schizophrenia risk genes were prioritised with MAGMA [61] (v1.10): SNPs were annotated to genes within a ±10 kb window using Ensembl coordinates, gene-level P-values computed with European 1000 Genomes LD, and the top 10% of genes (and those at FDR < 0.05) retained. Expression of 50 of these genes along the cortical excitatory lineage was summarised in 20 bins of equal cell number, using the 30,000-cell subsample of the lineage and its 3,000 most variable genes; 49 of the 50 genes were among them, and expression was z-scored per gene across bins (**Supplementary Fig. 14c**).

#### Developmental disorder gene enrichment analysis

To test whether rare, high-impact developmental disorder (DD) genes were enriched in specific cell types, we used the developmental disorder panel of Gene2Phenotype (DDG2P; https://www.ebi.ac.uk/gene2phenotype), restricted to the “definitive” confidence set (n = 607 genes). For each cell type, genes with mean expression above 0.1 in that cell type were taken as expressed, and over-representation of DD genes among them was tested with a one-sided Fisher’s exact test against the 7,000 atlas genes (607 DD genes; background fraction 8.7%). P-values were corrected across cell types with the Benjamini–Hochberg procedure (FDR < 0.05; **Supplementary Fig. 14a**). As a more stringent test of constraint, the analysis was repeated on a subset of loss-of-function–intolerant DD genes (LOEUF < 0.3, gnomAD v4.1, n = 64; background fraction 0.9%; **Supplementary Fig. 14b**).

## Software and versions

Preprocessing and integration used Python 3.13.2 (Scanpy 1.10.4). Analyses after integration used Python 3.12.13 (Scanpy 1.12.1, anndata 0.12.18, NumPy 2.4.6, SciPy 1.18.0, pandas 2.3.3, scikit-learn 1.9.0, statsmodels 0.14.6, h5py 3.16.0, Matplotlib 3.11.0) and R 4.5.2 (edgeR 4.6.2, limma 3.64.1, tradeSeq 1.22.0, mgcv 1.9-3, speckle 1.8.0, clusterProfiler 4.16.0, org.Hs.eg.db 3.21.0); the composition analyses and the cortical trajectory used Python 3.10.19 (Scanpy 1.11.5, anndata 0.11.4, NumPy 2.2.6, SciPy 1.15.3, scikit-learn 1.7.2, statsmodels 0.14.5) with scCODA 0.1.9. Integration benchmarking used scib-metrics 0.6.1 and Seurat 5.5.1. Heritability analyses used S-LDSC 1.0.1, MAGMA 1.10 and scDRS 1.0.2.

AI-use statement: generative AI tools were used to help edit analysis code and improve the text. All analyses, results and text were checked by the authors.

## Data availability

Raw single cell RNA-sequencing data generated as part of this study will be deposited at the European Genome-phenome Archive (EGA). Counts-level data will be available at zenodo. Supplementary Data 1–8 are provided as spreadsheets with this article.

## Code availability

Integration and analysis code is available at: github.com/Kilpinen-group/neuronal-diff-atlas

## Author contributions

HK conceptualized the project together with NA and PP. NA performed and led the data analysis, with support from PP and AS. RL, ZS, and AS performed experiments and data generation. SG contributed resources. NA and HK wrote the manuscript. HK supervised the project. All authors contributed to and approved the final version of the paper.

## Acknowledgements

The authors acknowledge funding from Research Council of Finland (#338835 to H.K.), Open Targets (H.K., S.G), Sigrid Jusélius Foundation (H.K. and P.P.), Päivikki and Sakari Sohlberg Foundation (H.K.), Helsinki Institute of Life Science (H.K.), and the University of Helsinki Doctoral Programmes for Biomedicine (N.A.) and Integrative Life Science (A.S.). The authors would also like to thank the FIMM Single-Cell Analytics unit, supported by HiLIFE and Biocenter Finland, for single-cell RNA-sequencing services, and CSC – IT Center for Science, Finland, for computational resources.

