## Supplementary Figures 1 to 20 for "Single-cell transcriptomics of stem cell-derived human neurons reveals critical developmental timepoints for brain diseases"

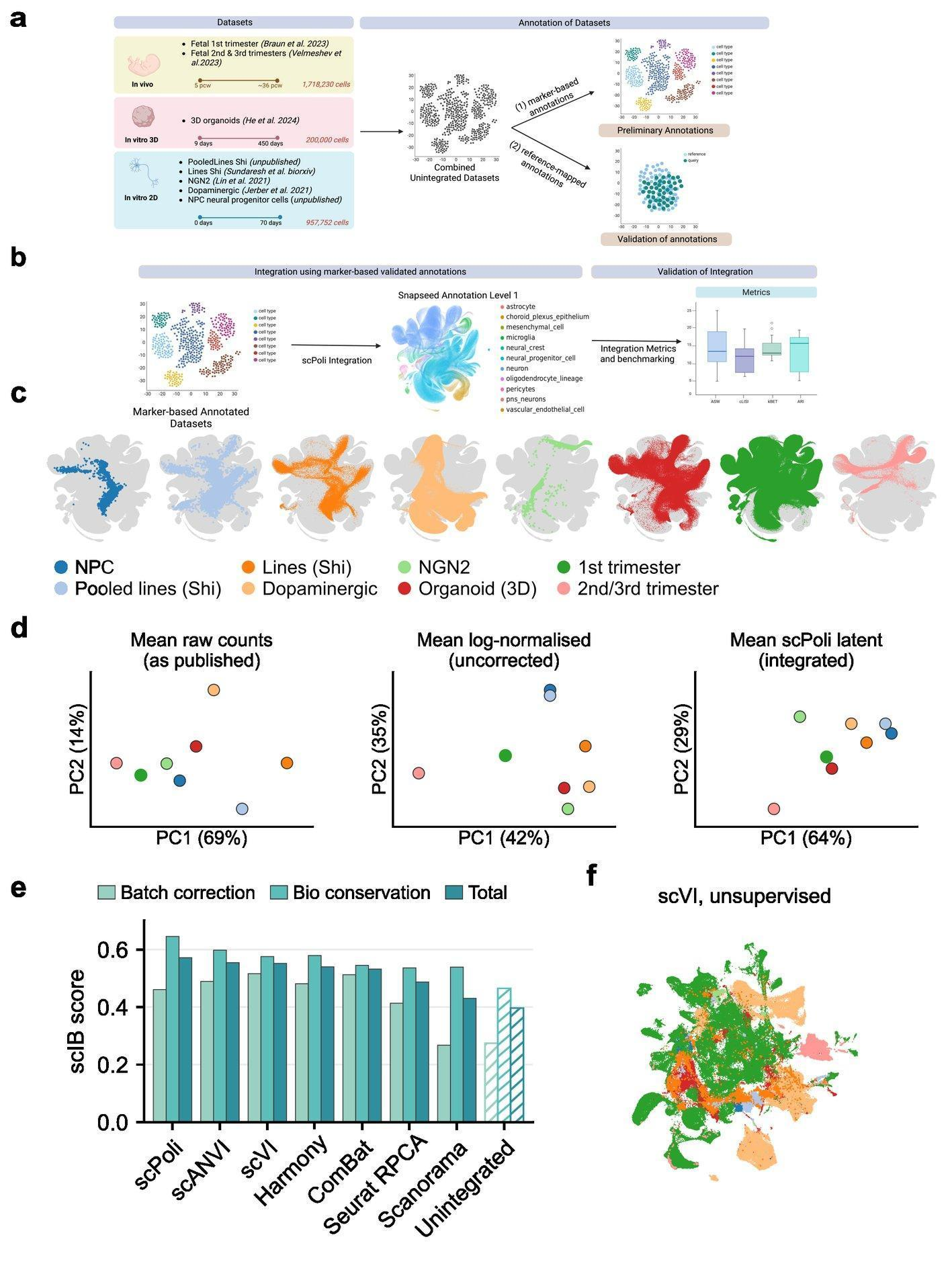

**Supplementary Fig. 1 | Annotation, integration, and benchmarking of the atlas. a,** Annotation workflow. *In vivo*, 3D and 2D datasets were merged without integration and annotated with marker-based (Snapseed) and reference-mapped labels; the marker-based labels were used for the atlas, and reference mapping to check them. **b,** Integration workflow: scPoli integration guided by the marker-based labels and by dataset, sample and assay covariates. **c,** Atlas UMAP shown separately for each dataset. **d,** Principal component analysis of mean expression per batch on raw counts, log-normalised counts and the scPoli latent space. **e,** Integration benchmark (scIB metrics): batch-correction, biological-conservation and total scores for each method. **f,** UMAP of an scVI integration trained without cell-type labels on a stratified subset of 300,000 cells, as an unsupervised control.

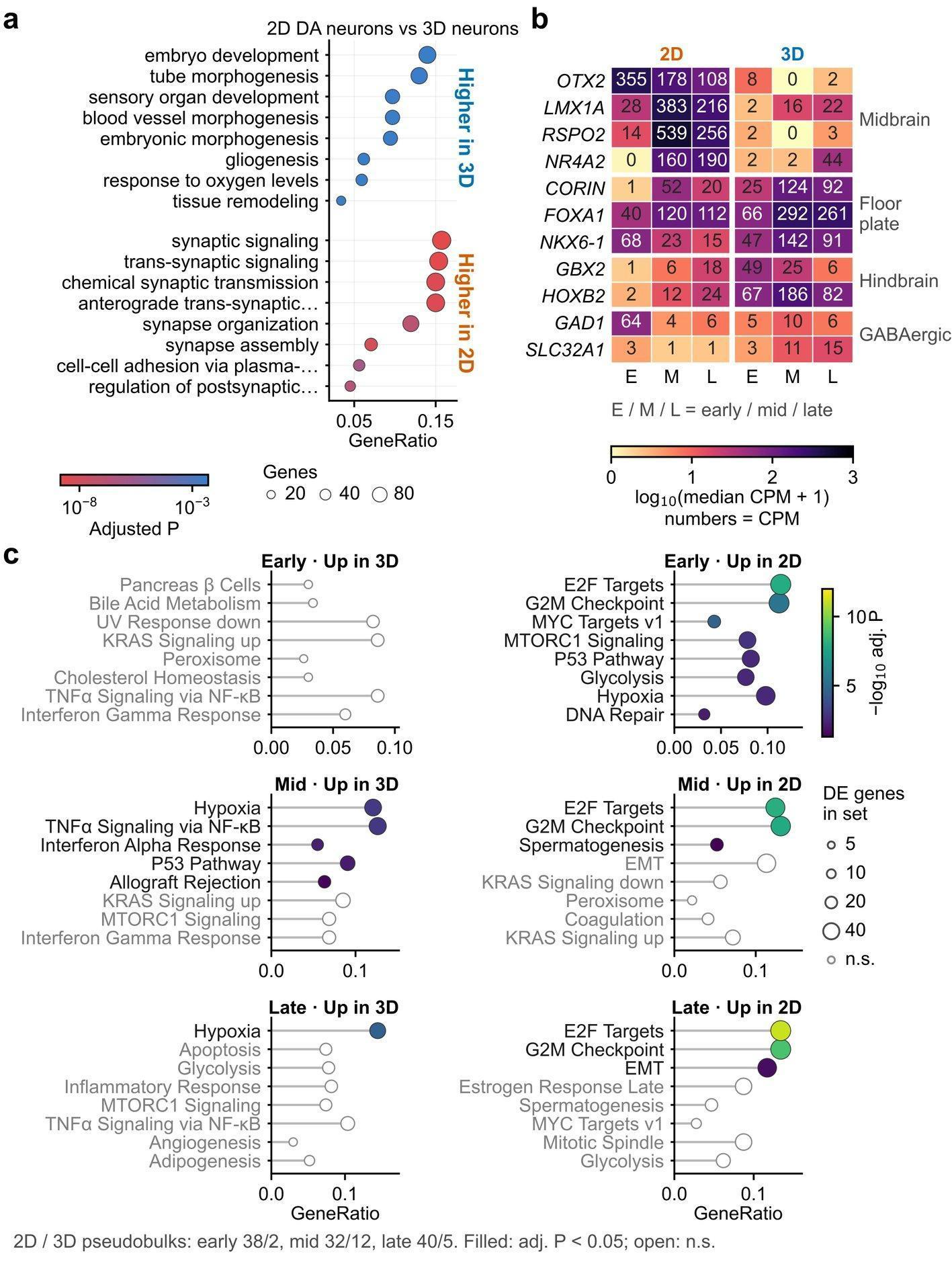

**Supplementary Fig. 2 | Comparison of gene expression in 2D and 3D midbrain cultures. a,** Gene Ontology biological processes enriched among genes higher in neurons of 3D midbrain-tegmentum organoids (Fiorenzano *et al.* 2021; top) or in 2D dopaminergic neurons (bottom) (edgeR on pseudobulks, FDR < 0.05 and |log2 fold change| ≥ 1; eight terms per direction). The organoid neurons lack dopaminergic identity (*OTX2*-negative, *HOXB2*- and *GBX2*-positive; panel b). **b,** Regional markers (median counts per million) by culture format and stage, to check the regional identity of the compared cells. **c,** Hallmark gene sets enriched among genes higher in 3D (left) or 2D (right) along the midbrain lineage at early, mid and late stages, matched on culture day (the early stage has only two organoid pseudobulks); dot size, number of genes; colour, −log10 adjusted P; open circles, not significant. The early stage is shown for completeness; the text uses the mid and late stages only.

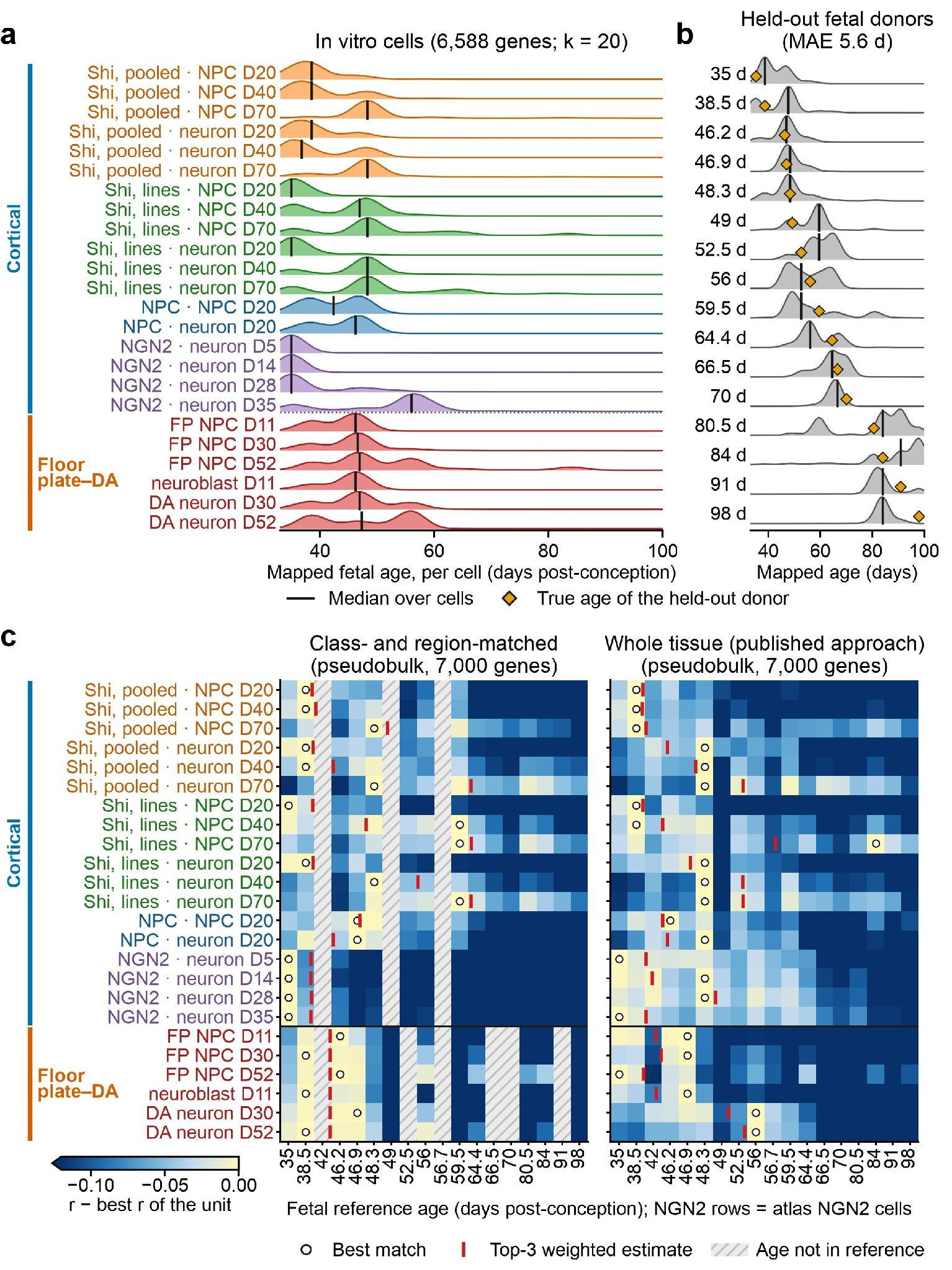

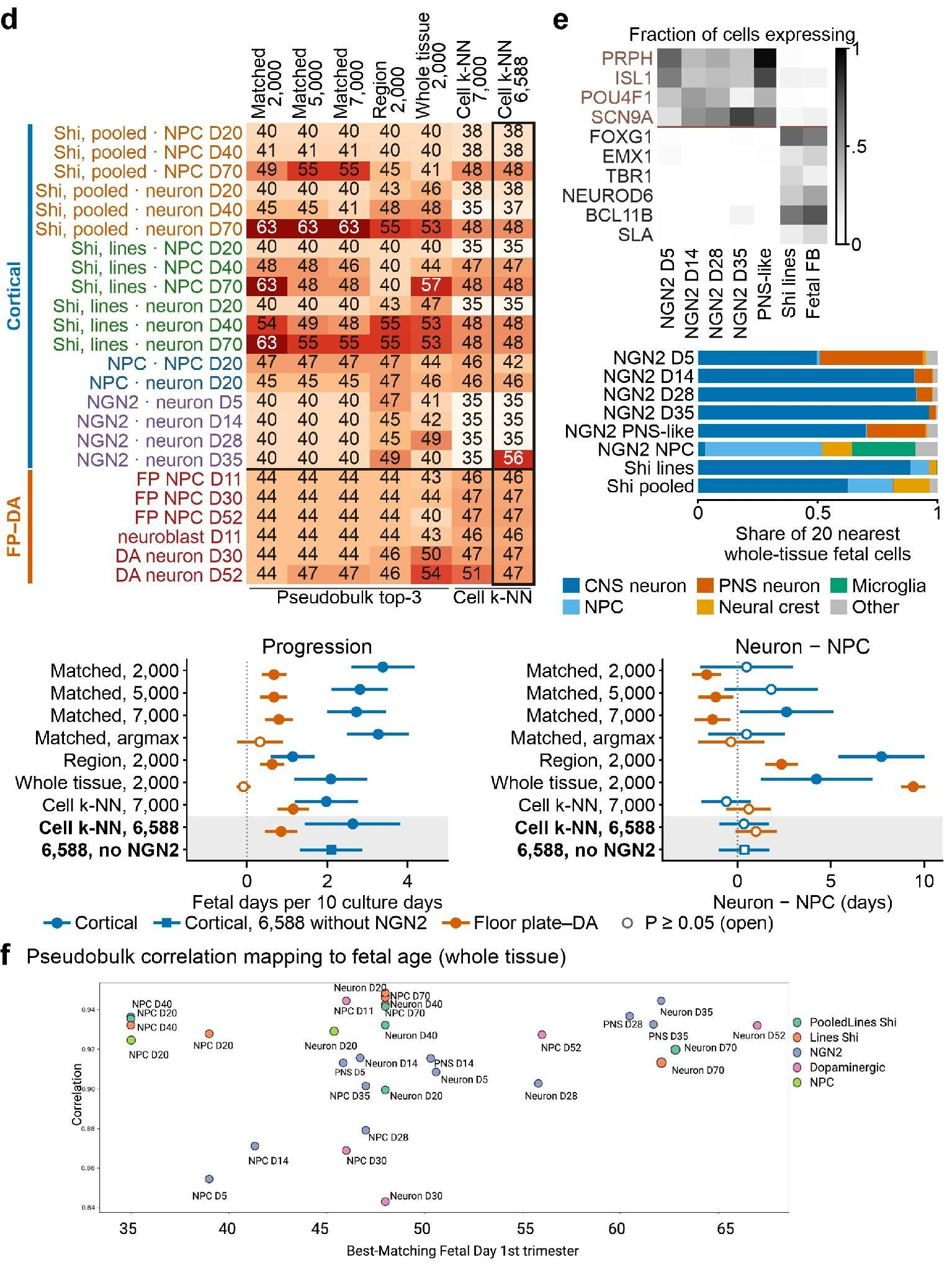

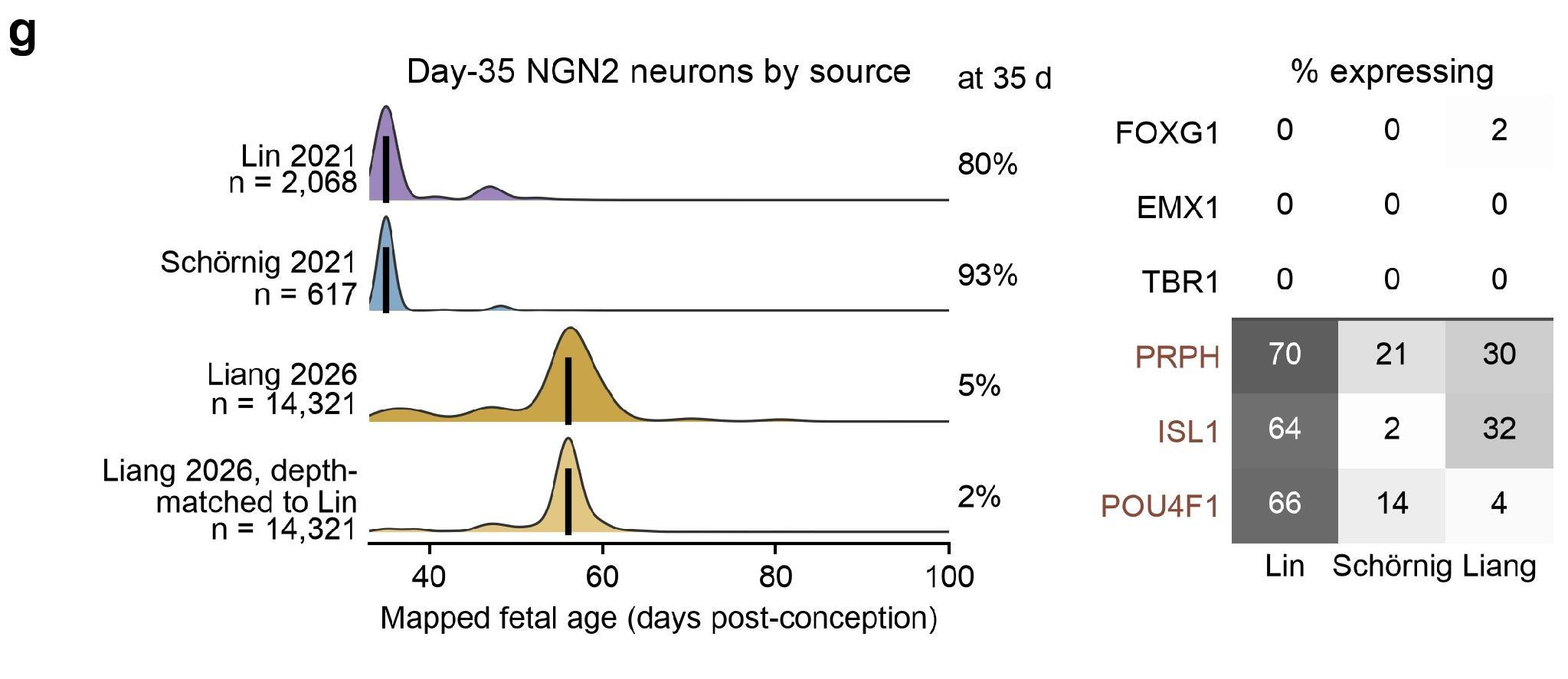

**Supplementary Fig. 3 | Mapping of 2D cultures to fetal developmental time. a,** Mapped fetal age per cell for each dataset, cell class and culture day (cell-level mapping on the 6,588 genes shared with the full NGN2 data; NGN2 neurons pooled from Lin *et al.*, Schörnig *et al.* and Liang *et al.*, as in Fig. 2b); black lines, medians. **b,** Accuracy of the mapping. Each fetal donor was mapped after removing it from the reference (leave-one-donor-out). Rows, true fetal age (16 ages; the 22 held-out donors, donors of the same age pooled); ridges, mapped age of their cells, pooled over the four references (forebrain and midbrain progenitors and neurons); black lines, medians; diamonds, true age. MAE, mean absolute error of the donor medians, averaged over the four references (5.6 days; 3.8–7.0 days for the single references). **c,** Pearson correlation of pseudobulk profiles with fetal age profiles of class-matched (left) and whole-tissue (right) fetal references (7,000 genes); colour, correlation minus the best correlation of each pseudobulk; circles, best-matching age; red ticks, weighted estimate from the three best-matching ages. **d,** Robustness of the progression estimates to the mapping variant (pseudobulk or cell level, number of neighbours, gene set, with or without NGN2), with the corresponding tests. Lower right (Neuron − NPC), difference in mapped fetal age between neurons and progenitors of the same samples: with the whole-tissue reference neurons map 4–9 days older, with the class-matched cell-level mapping used in a (shaded) they map to the same age (open symbols, P ≥ 0.05). **e,** Identity of NGN2 neurons: detection of forebrain and sensory neuron markers, and composition of their nearest whole-tissue fetal neighbours. **f,** Correlation-based mapping of pseudobulk profiles to fetal age (Pearson correlation with 18 fetal age profiles of the whole-tissue reference). **g,** Day 35 NGN2 neurons by source (Lin *et al.*, 2,068 cells; Schörnig *et al.*, 617; Liang *et al.*, 14,321, also after downsampling to the sequencing depth of Lin *et al.*): mapped fetal age per cell as in Fig. 2b (bars, medians), share of cells mapped to 35 days, and percentage of cells expressing forebrain (*FOXG1*, *EMX1*, *TBR1*) and sensory neuron (*PRPH, ISL1, POU4F1*) markers.

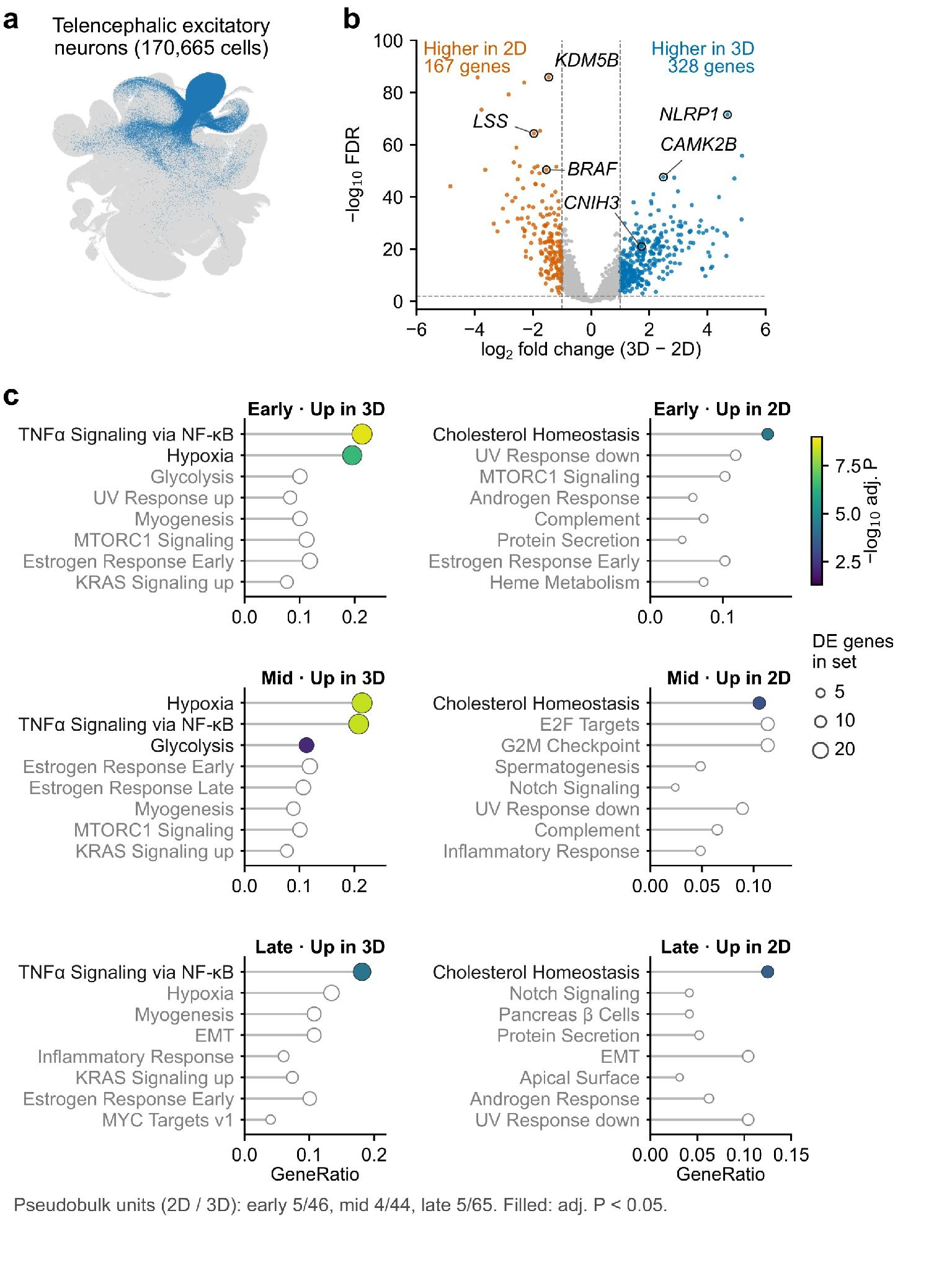

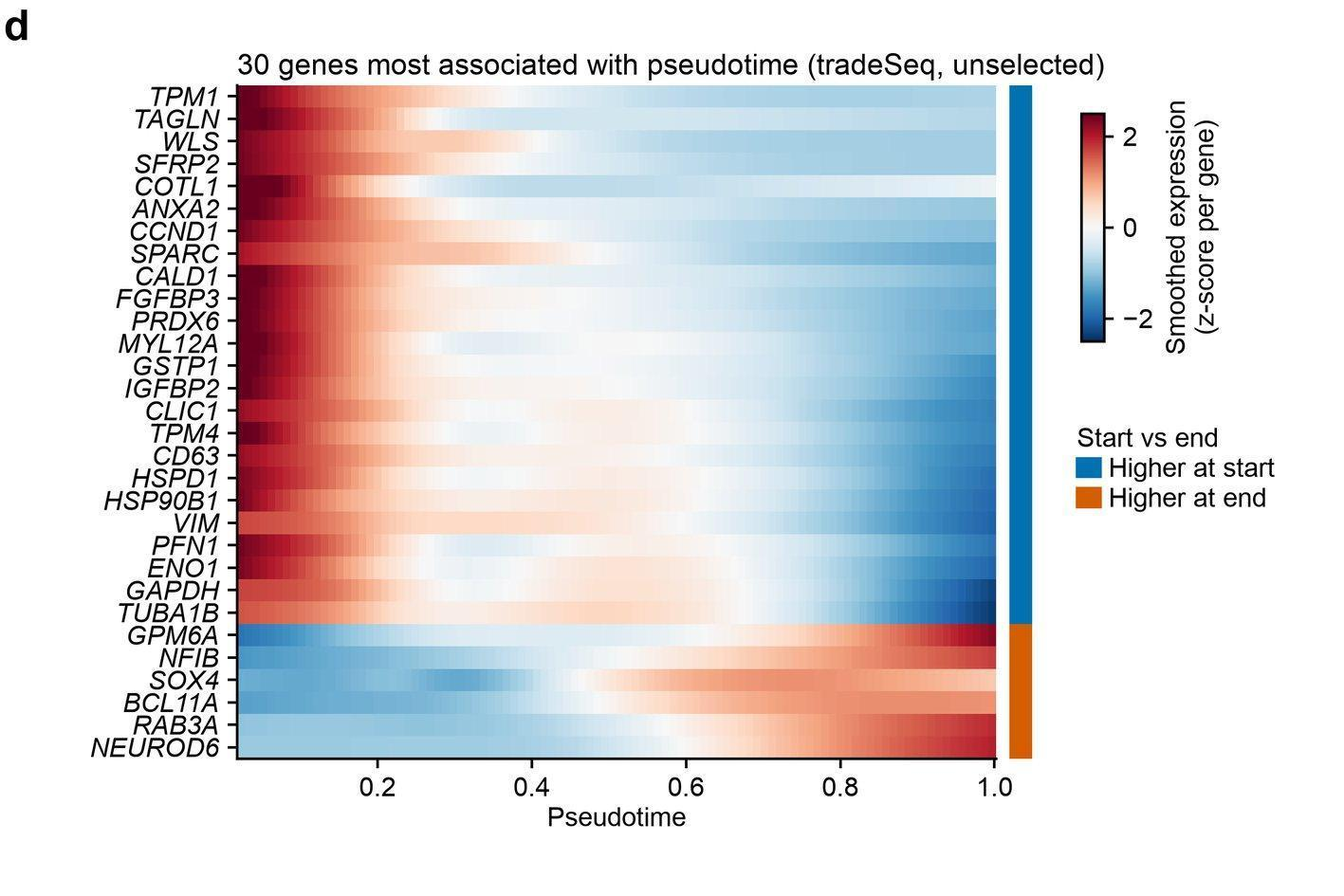

**Supplementary Fig. 4 | 2D and 3D cortical excitatory neurons and the cortical trajectory. a,** UMAP of the atlas highlighting telencephalic excitatory neurons (170,665 cells); grey, all other cells. **b,** Differential expression between 2D and 3D telencephalic excitatory neurons (pseudobulk per sample and pseudotime bin, edgeR with pseudotime bin as a covariate, as in Fig. 2f); x axis, log2 fold change (3D − 2D); 328 genes were higher in 3D and 167 higher in 2D (FDR < 0.01, |log2 fold change| ≥ 1); labelled genes are among the strongest hits. **c,** Hallmark gene sets enriched among genes higher in 3D (left) or 2D (right) at early (pseudotime bins 1–3), mid (4–6) and late (7–10) stages (FDR < 0.05, |log2 fold change| ≥ 1); x axis, gene ratio; dot size, number of genes; colour, −log10 adjusted P; filled circles, adjusted P < 0.05. **d,** The 30 genes most strongly associated with pseudotime along the 2D cortical excitatory lineage (tradeSeq association test, no manual selection); smoothed expression, z-scored per gene; genes ordered by the centre of mass of their curve; bar on the right, genes higher at the start or the end of the trajectory.

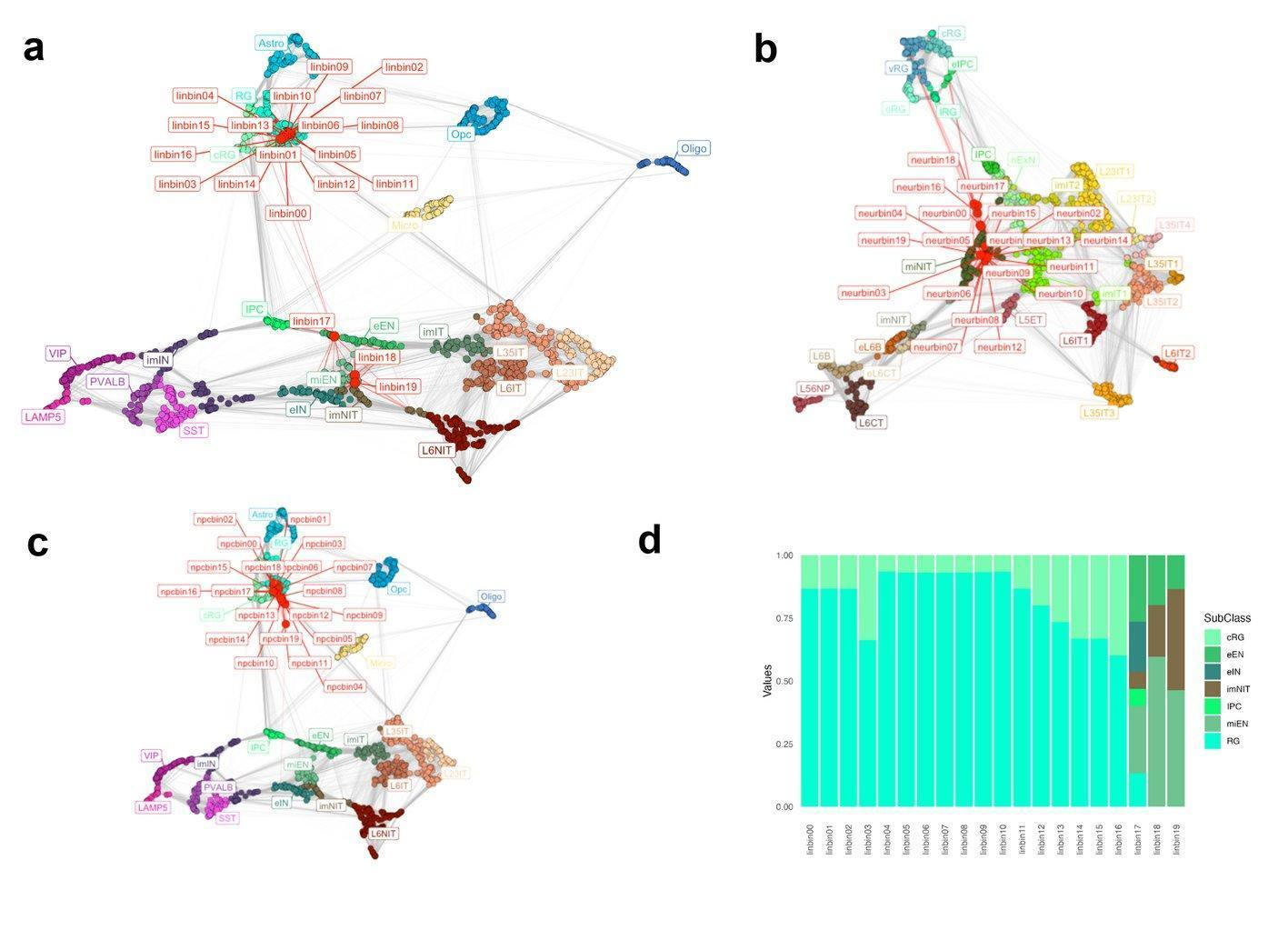

**Supplementary Fig. 5 | Projection of 2D pseudotime states onto a fetal corticogenesis reference graph. a,** Cortical excitatory lineage pseudotime bins projected onto the fetal corticogenesis reference graph of NeuRoDev (Zonca *et al.*, 2026). Nodes, fetal cortical cell-state neighbourhoods, labelled by subclass (radial glia, intermediate progenitors, interneurons, excitatory neuron subclasses and glia); red labels, projected 2D pseudotime bins. **b,** Neuronal pseudotime bins: later *in vitro* states align with layer-resolved excitatory neuron identities. **c,** Progenitor pseudotime bins: earlier *in vitro* states align with radial glia and progenitor neighbourhoods. **d,** Subclass composition of the projected bins: early bins are mainly radial glia and progenitor states, later bins increasingly intermediate progenitor and excitatory neuron subclasses. Bin labels 00–19 correspond to pseudotime bins 1–20.

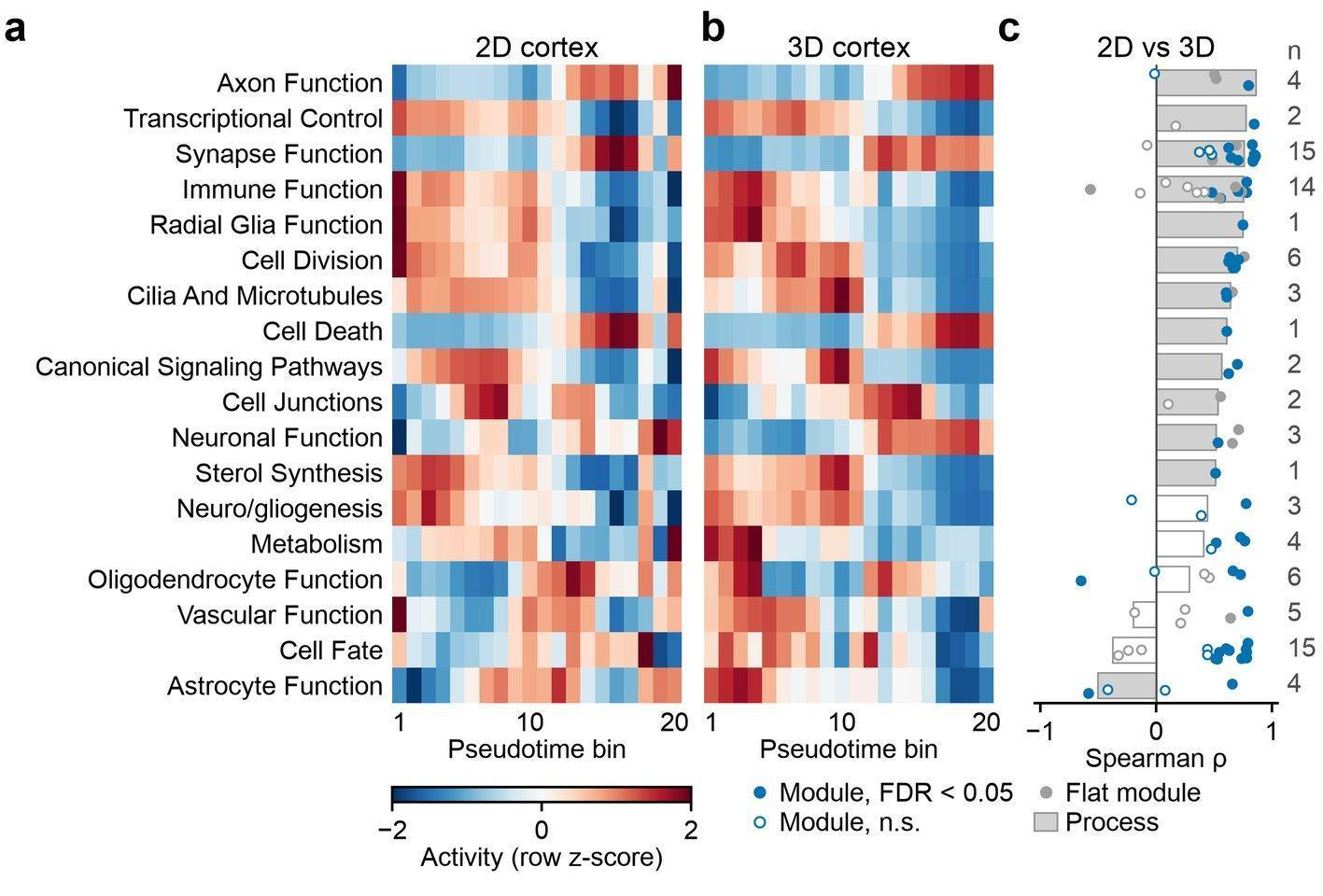

**Supplementary Fig. 6 | Gene co-expression meta-modules along pseudotime in 2D and 3D cortical cultures.** **a, b,** Relative activity (row z-score) of 18 biological processes, each the median of its gene co-expression meta-modules (Nano *et al.* 2025), across 20 pseudotime bins in 2D cortical cultures (a) and 3D cortical organoids (b). **c,** Spearman correlation between the 2D and 3D activity profiles across the 20 bins. Dots, meta-modules (n per process at right; 30 meta-modules without an assigned process are not shown); filled, FDR < 0.05 (Benjamini–Hochberg across 121 meta-modules); grey, meta-modules with a flat profile in 2D or 3D (range of bin means in the lowest third). Bars, correlation of the process profile (median of its meta-modules; filled, FDR < 0.05 across 18 processes). Pseudotime was computed separately for 2D (109,160 cells) and 3D (127,272 cells) cortical cells and divided into 20 bins of equal cell number.

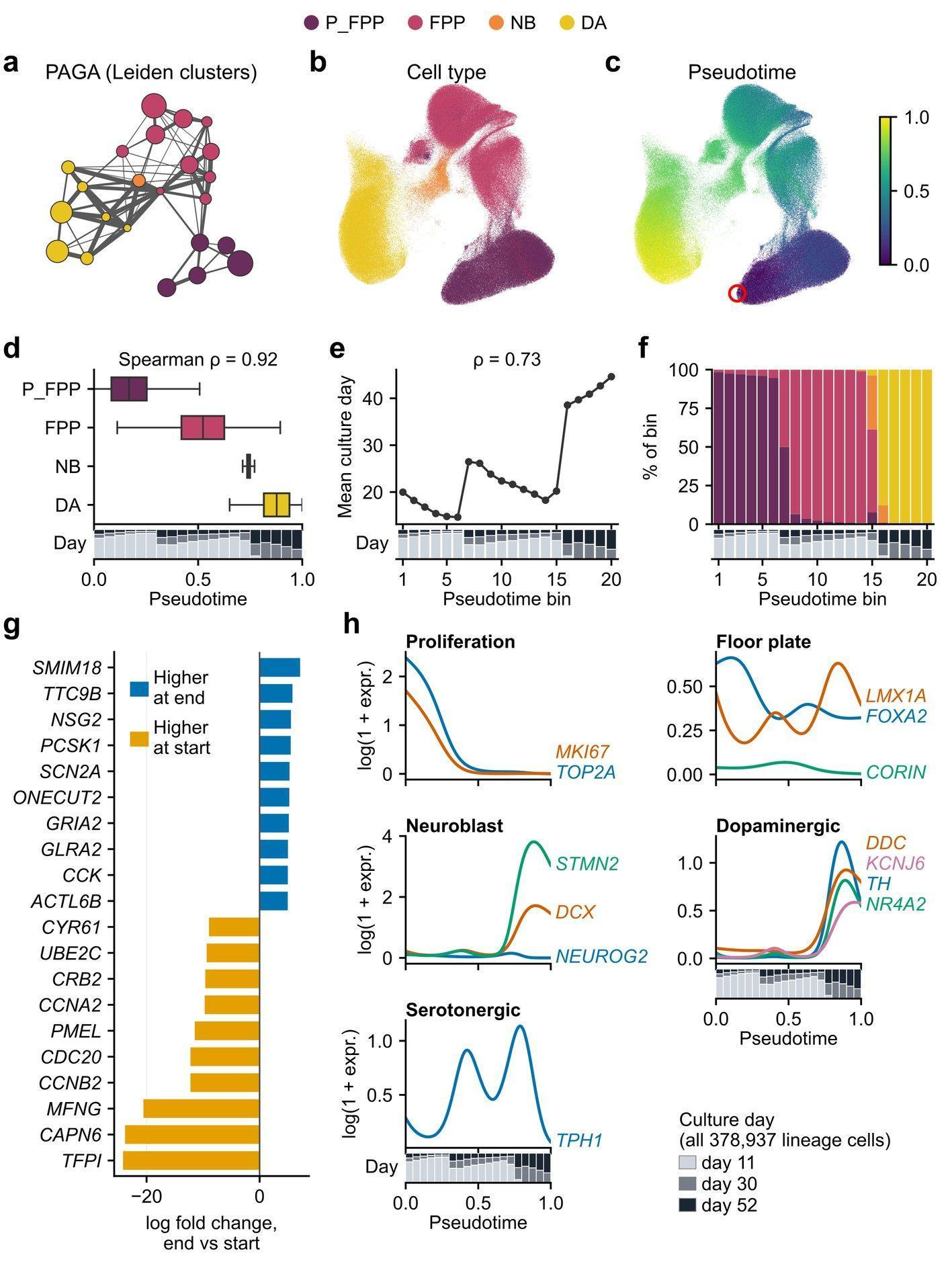

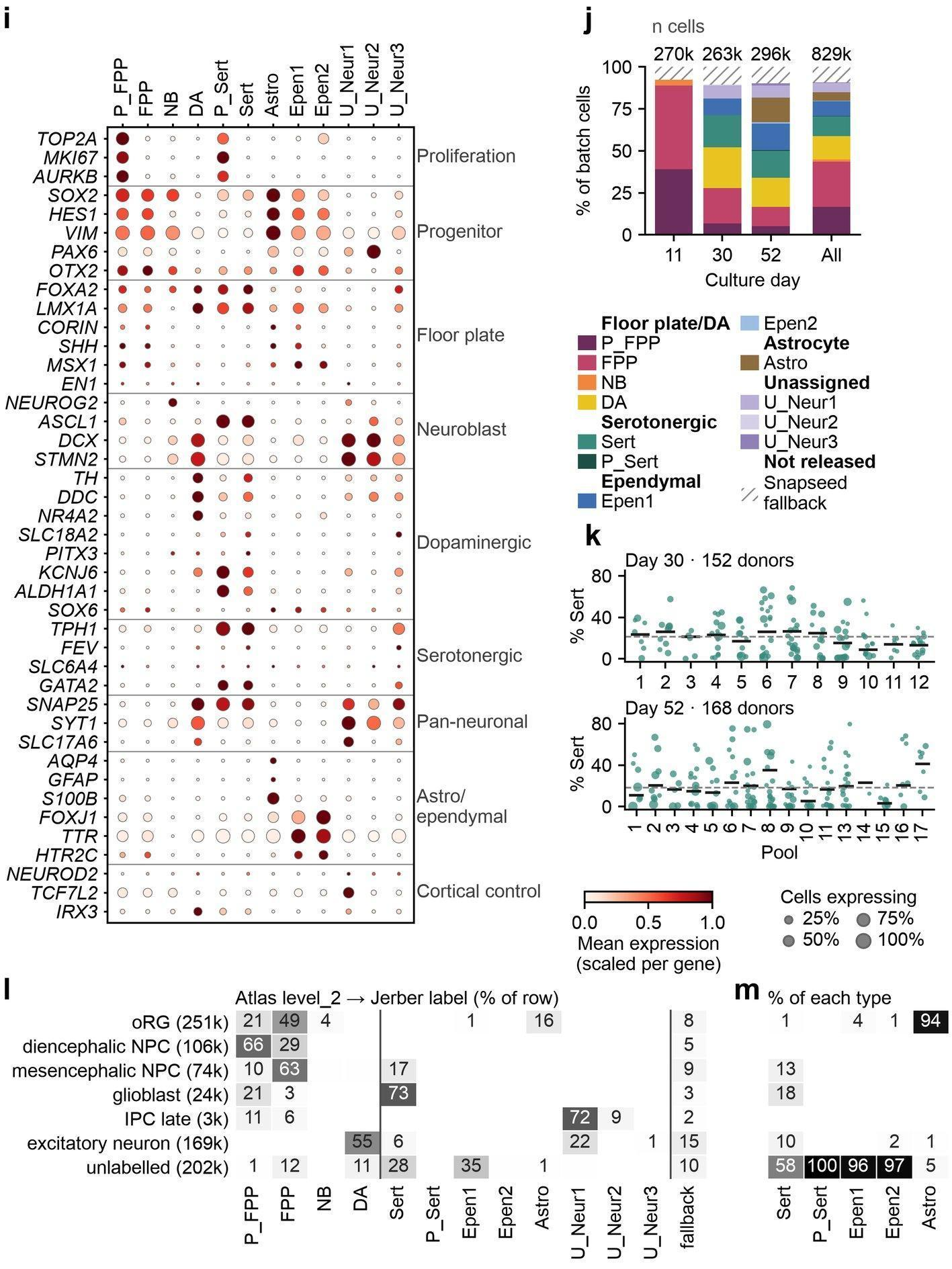

**Supplementary Fig. 7 | Midbrain dopaminergic differentiation in 2D.** Cell types are the per-cell annotation of the source study (Jerber *et al.*; Zenodo 10.5281/zenodo.4651413): proliferating floor-plate progenitors (P_FPP), floor-plate progenitors (FPP), neuroblasts (NB) and dopaminergic neurons (DA); 378,937 cells with a published label. **a,** PAGA graph of the lineage. **b,** **c,** UMAP coloured by cell type (b) and pseudotime (c; root circled). **d,** Pseudotime by cell type. **e,** Mean culture day per pseudotime bin (20 bins of equal size). **f,** Cell type composition per bin. Strips under d–f and h, culture day (days 11, 30 and 52); pseudotime separates day-11 from day-30 and day-52 cells in two steps. **g,** Ten genes with the largest decrease and ten with the largest increase from the start to the end of the trajectory (tradeSeq start-versus-end test; log fold change, end − start; genes detected in ≥ 10% of cells; all FDR < 0.05). **h,** Fitted expression along pseudotime of proliferation, floor-plate, neuroblast, dopaminergic and serotonergic markers. **i,** Marker expression across the twelve cell types of the source annotation, from the deposited full-gene matrices, because *TH* and *FOXA2* are not among the highly variable genes in the atlas. **j,** Cell type composition by culture day. **k,** Serotonergic fraction per donor at days 30 and 52, by pool. **l,** Atlas level-2 label against source annotation (% of row). **m,** Atlas labels of the cells outside the floor-plate–dopaminergic lineage (% of column); these are 26.3% of the dataset (serotonergic 12.0%, ependymal 9.1%, astrocytes 5.2%), none at day 11.

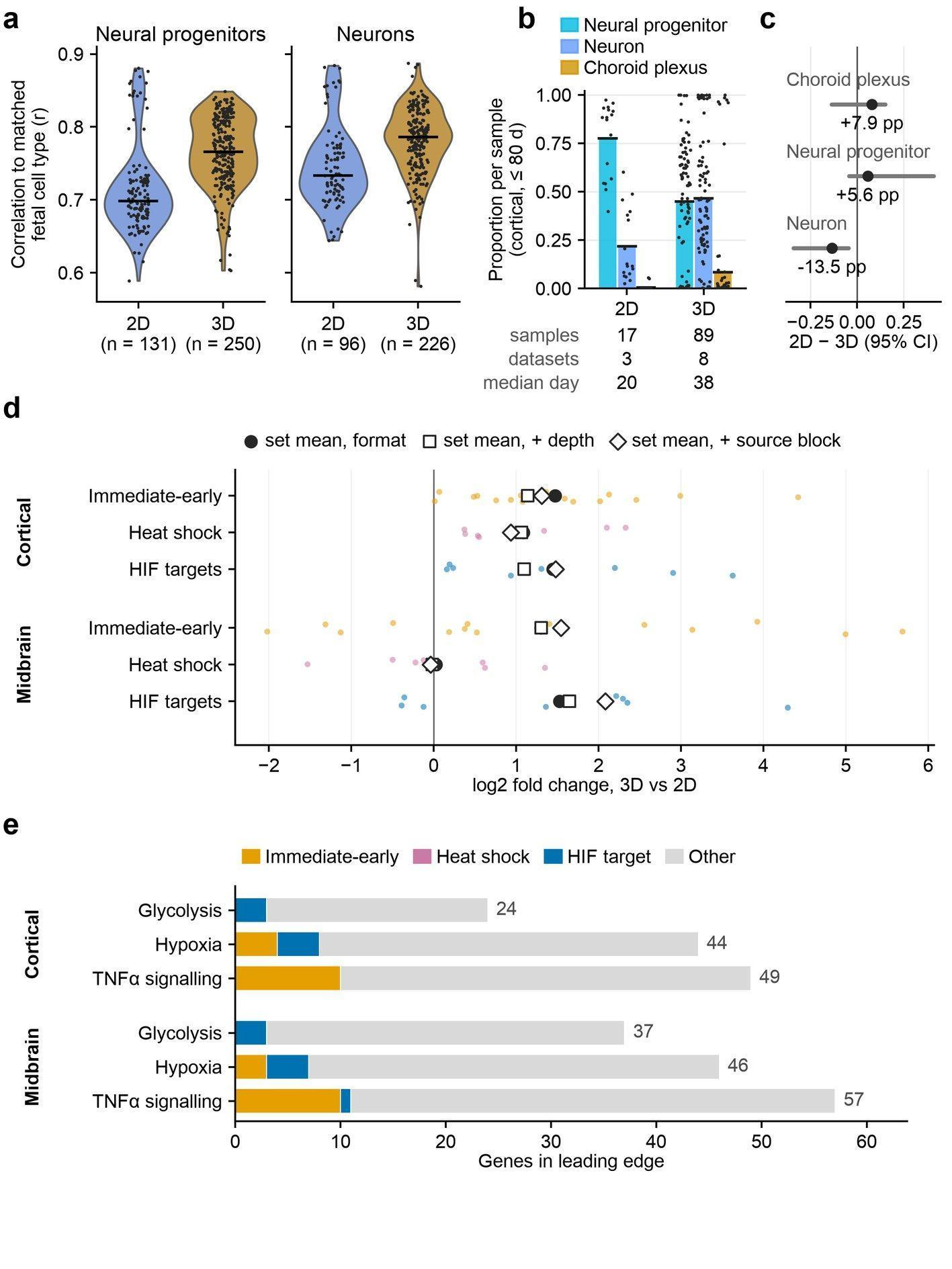

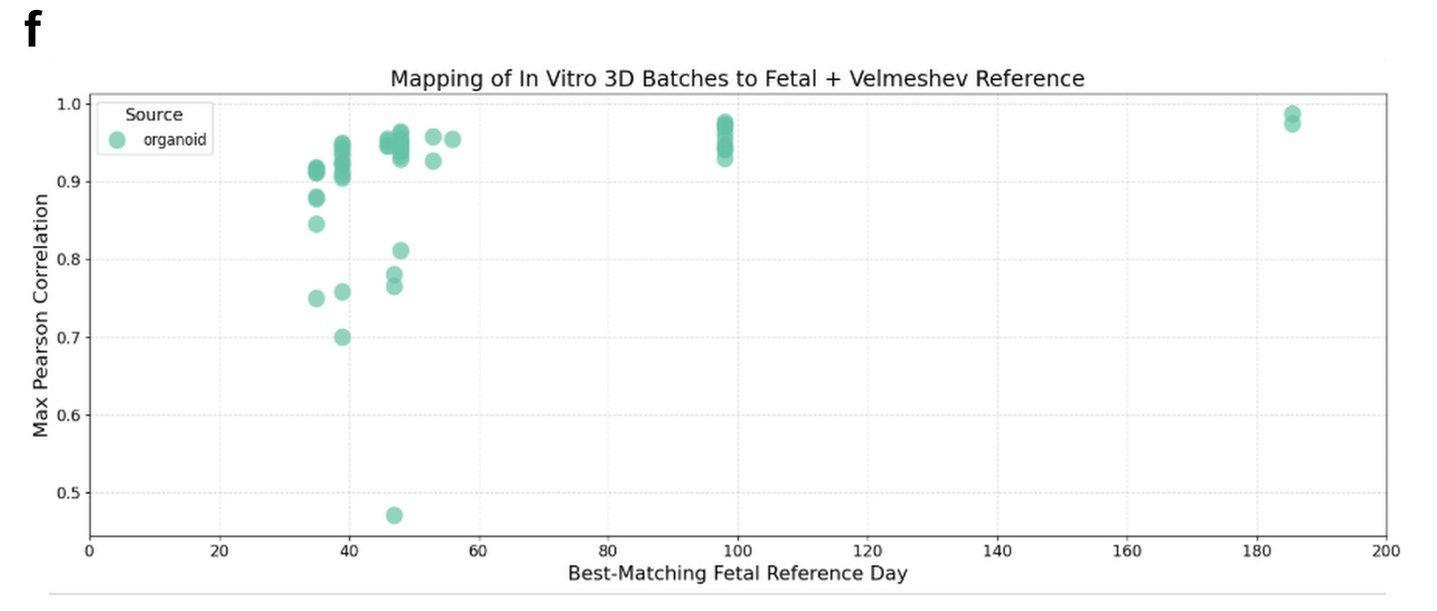

**Supplementary Fig. 8 | Comparison of 2D and 3D cultures with the fetal reference and with each other. a,** Correlation of the progenitors (left) and neurons (right) of each *in vitro* sample with the matching fetal cell type (Pearson r; samples with at least 50 cells of that type; n, samples). **b,** Time-matched cell type composition of cortical cultures (organoids of 80 days or younger): proportion of neural progenitors, neurons and choroid plexus epithelium per sample (points) and mean (bars), for the classes present in both formats; numbers of samples and datasets and median culture day below. **c,** Difference in mean proportion between 2D and 3D cultures (2D − 3D, percentage points) in the pooled time-matched comparison (132 2D and 146 3D samples), with 95% cluster-bootstrap intervals. **d,** Log2 fold change (3D versus 2D) of immediate-early, heat-shock and HIF-target genes in cortical and midbrain comparisons (points, genes); symbols, mean of each gene set with culture format only, with sequencing depth added and with dataset as a random block. **e,** Leading-edge genes of the Hallmark glycolysis, hypoxia and TNFα-signalling sets enriched in 3D, coloured by whether they are immediate-early, heat-shock or HIF-target genes; numbers, leading-edge size. **f,** Mapping of organoid pseudobulk profiles to the first-trimester (Braun *et al.* 2023) and second-trimester (Velmeshev *et al.* 2023) fetal references: best-matching fetal reference day and maximum Pearson correlation for each organoid batch.

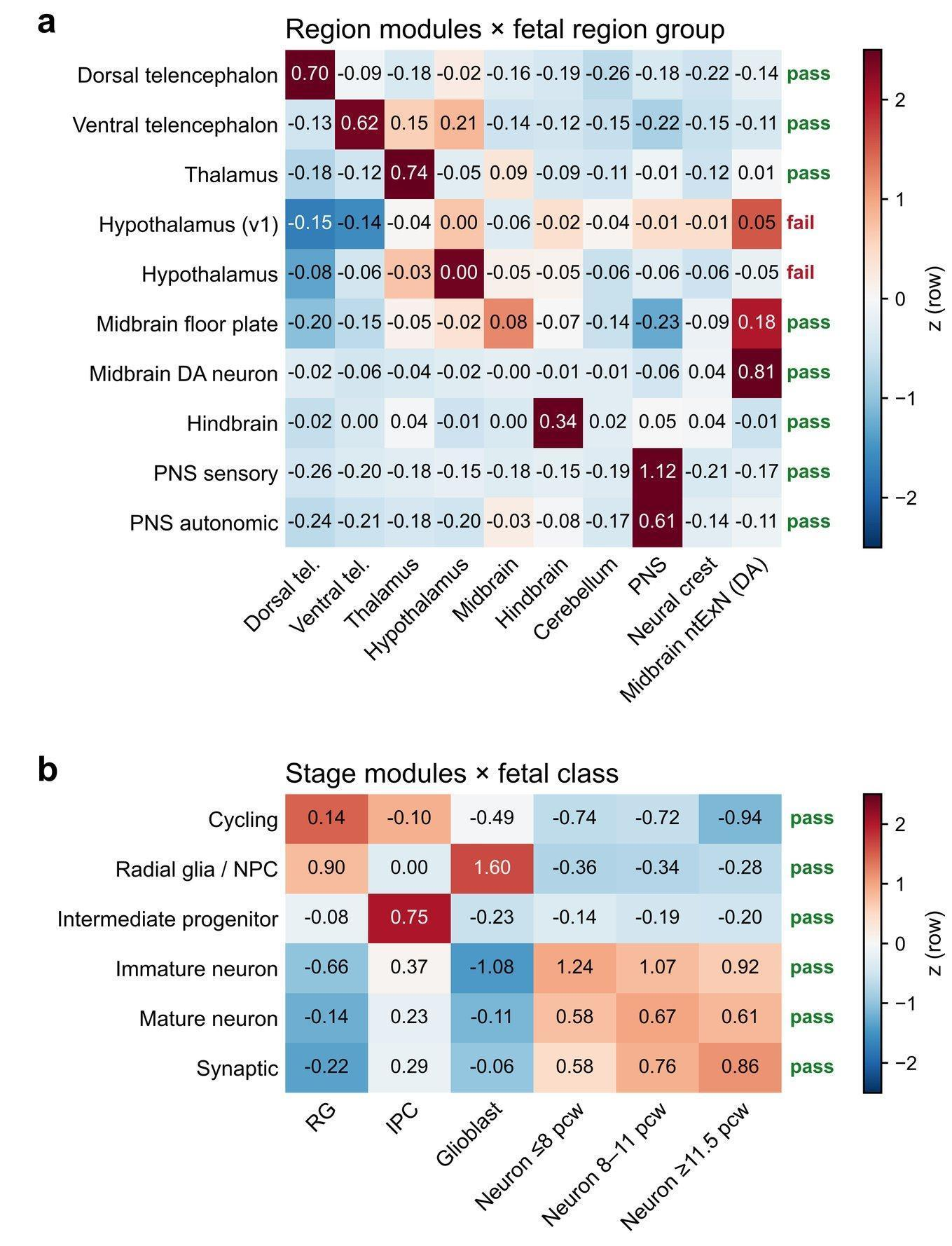

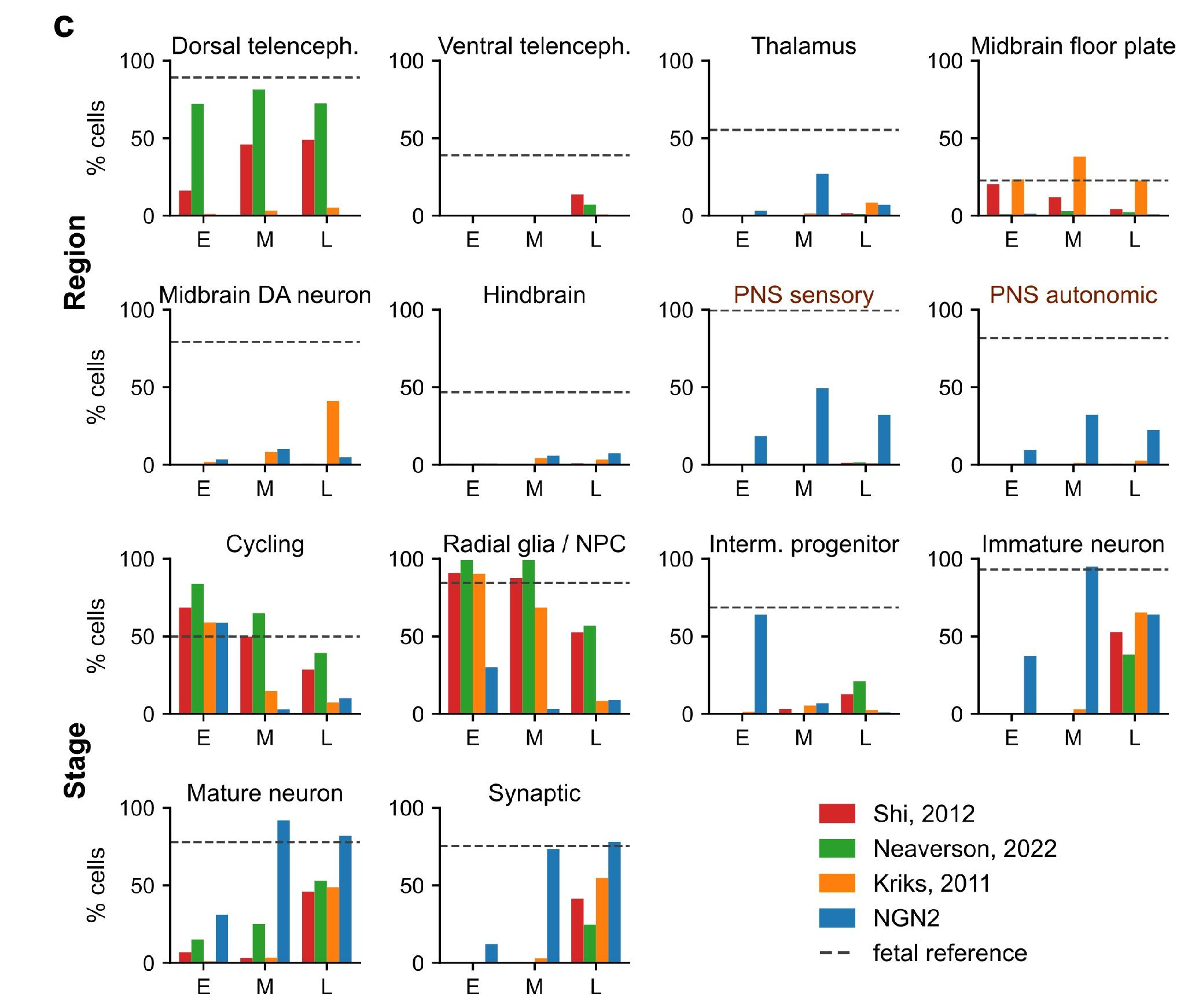

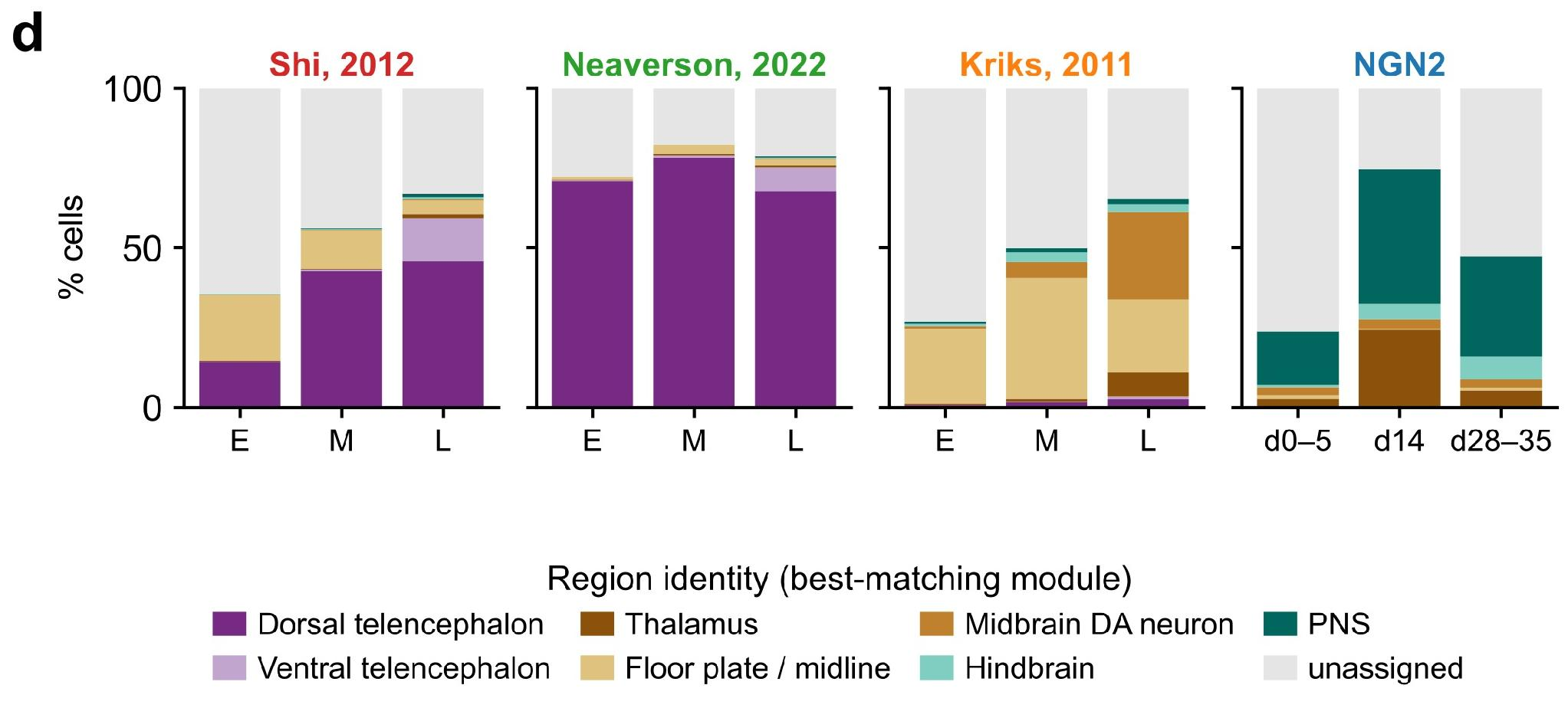

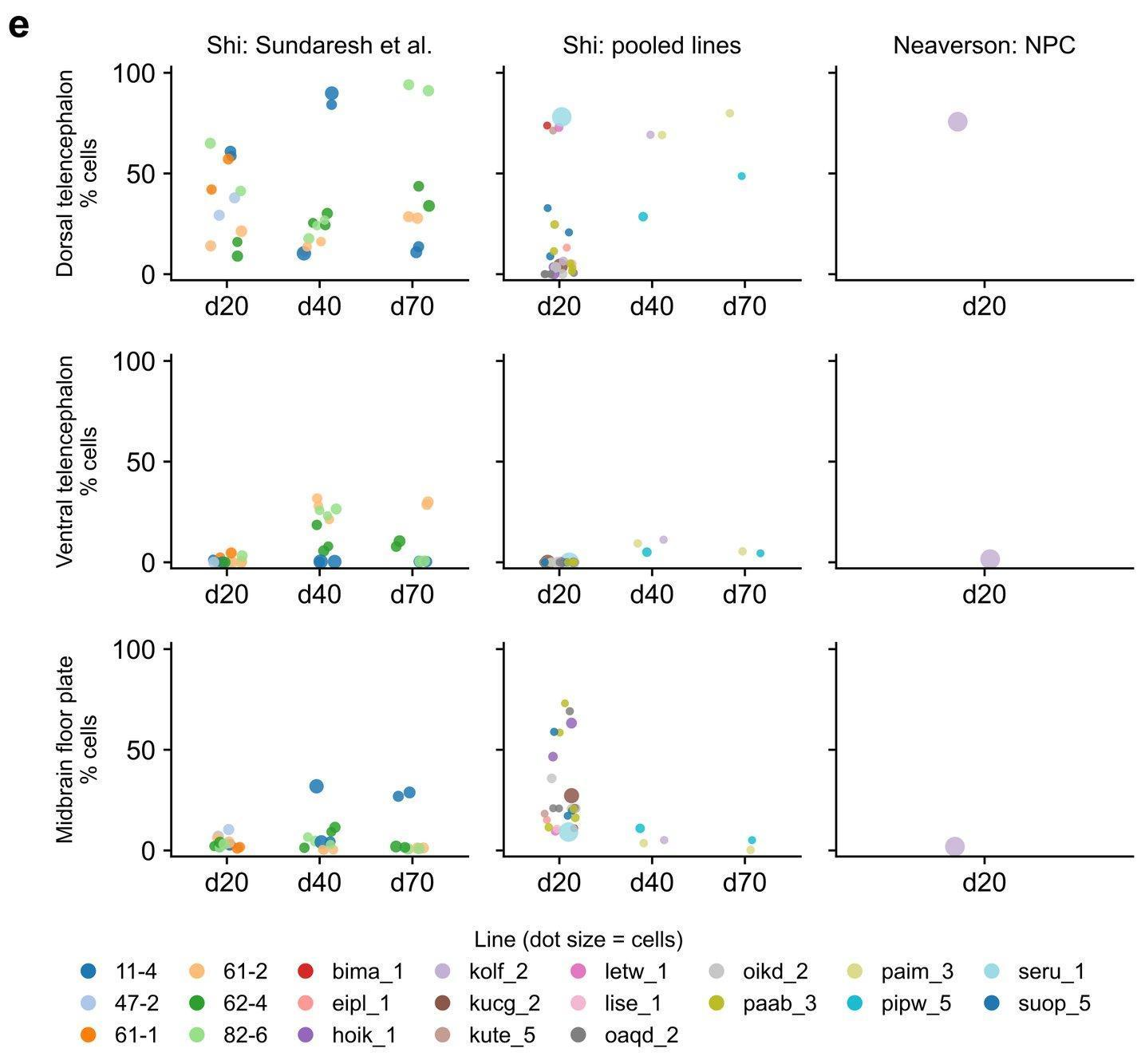

**Supplementary Fig. 9 | Gene modules for regional identity and differentiation stage. a,** **b,** Test of the gene modules (Supplementary Data 5) on first-trimester fetal reference cells: mean module score (numbers) per fetal region group (a) or cell class (b), coloured by z-score within each module. A module passed when the matching fetal region or class had the highest mean score and an AUROC of at least 0.70 against the other groups. Both versions of the hypothalamic module failed this test and were not used. The floor plate module was tested on midbrain progenitors against progenitors of other regions, and the dopaminergic neuron module on the midbrain excitatory neuron group that contains the dopaminergic neurons (5,395 cells; *PITX3* detected in 42%) against neurons of other regions. Stage modules were tested on radial glia, intermediate progenitors and neurons; glioblasts are shown but were not tested, and score high for the radial glia module because they share radial glia genes. **c,** Percentage of cells positive for each module in early (E), mid (M) and late (L) bins of each protocol (bins as in Fig. 3). NGN2 cells are from all three studies (Lin *et al.*, Schörnig *et al.* and Liang *et al.*) and are binned by culture day (days 0–5, 14 and 28–35). A cell is positive when its module score exceeds the 95th percentile of fetal cells from other regions (region modules) or of the non-matching fetal class (stage modules); dashed lines, percentage of matching fetal cells above the same threshold. **d,** Regional identity of cells in each protocol and bin: each cell was assigned the best-matching region module among those above threshold; cells above no threshold are unassigned, and the sensory and autonomic modules are merged as peripheral nervous system. Floor plate / midline is floor plate in the Kriks protocol and dorsal midline in the cortical protocols, because *FOXA2* and *SHH* were not among the scored genes. **e,** Percentage of cells positive for the dorsal telencephalon, ventral telencephalon and midbrain floor plate modules in each Shi and Neaverson sample, by culture day; colours, cell lines; point size, number of cells.

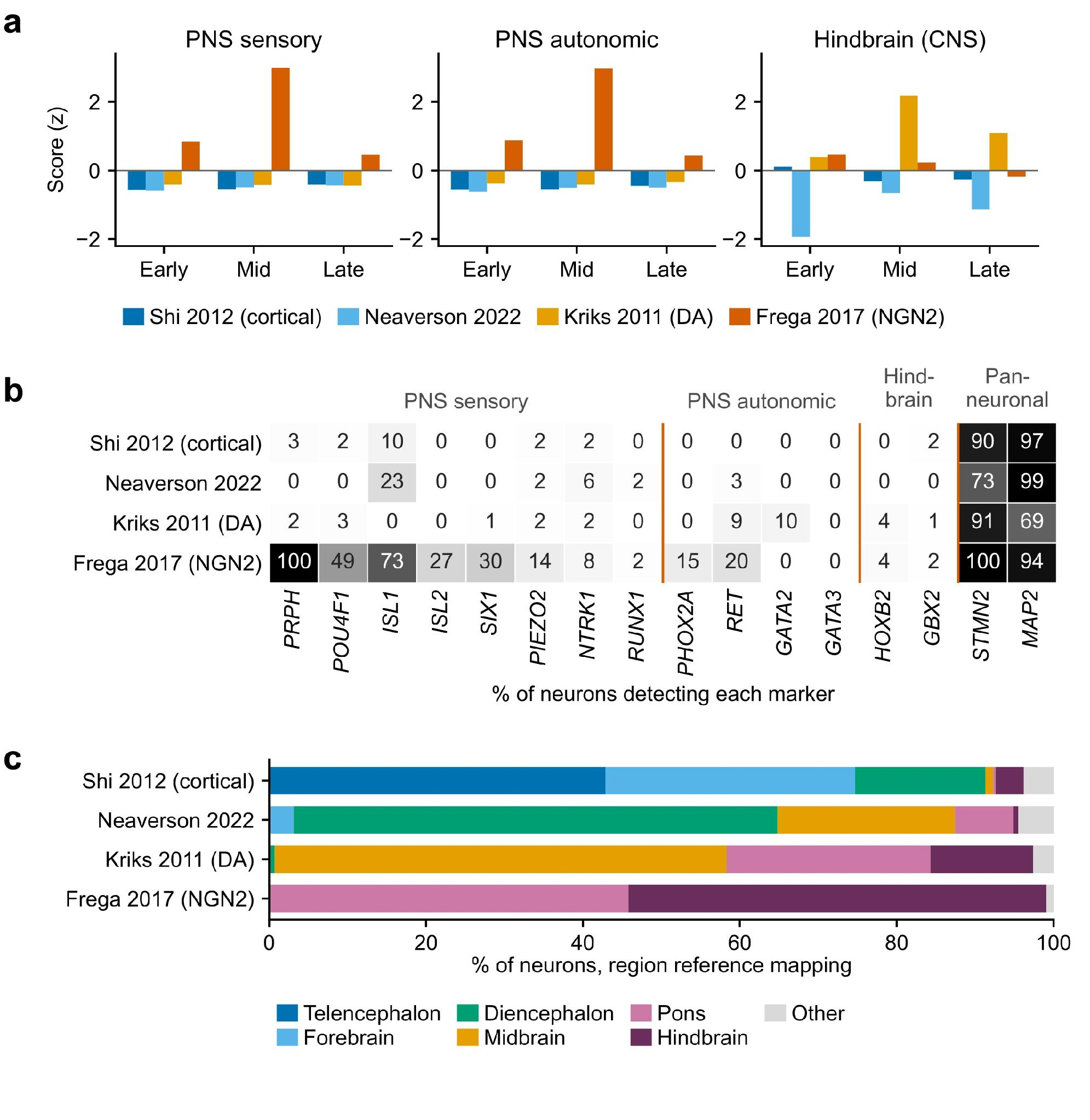

**Supplementary Fig. 10 | Peripheral identity of NGN2-induced neurons. a,** Peripheral sensory, peripheral autonomic, and hindbrain module scores per protocol at early, mid and late stages. **b,** Percentage of neurons of each protocol detecting peripheral sensory, peripheral autonomic, hindbrain and pan-neuronal markers. **c,** Brain regions assigned to the neurons of each protocol by reference mapping to the first-trimester fetal brain, which has no peripheral neurons; NGN2 neurons map to pons and hindbrain, the nearest central regions.

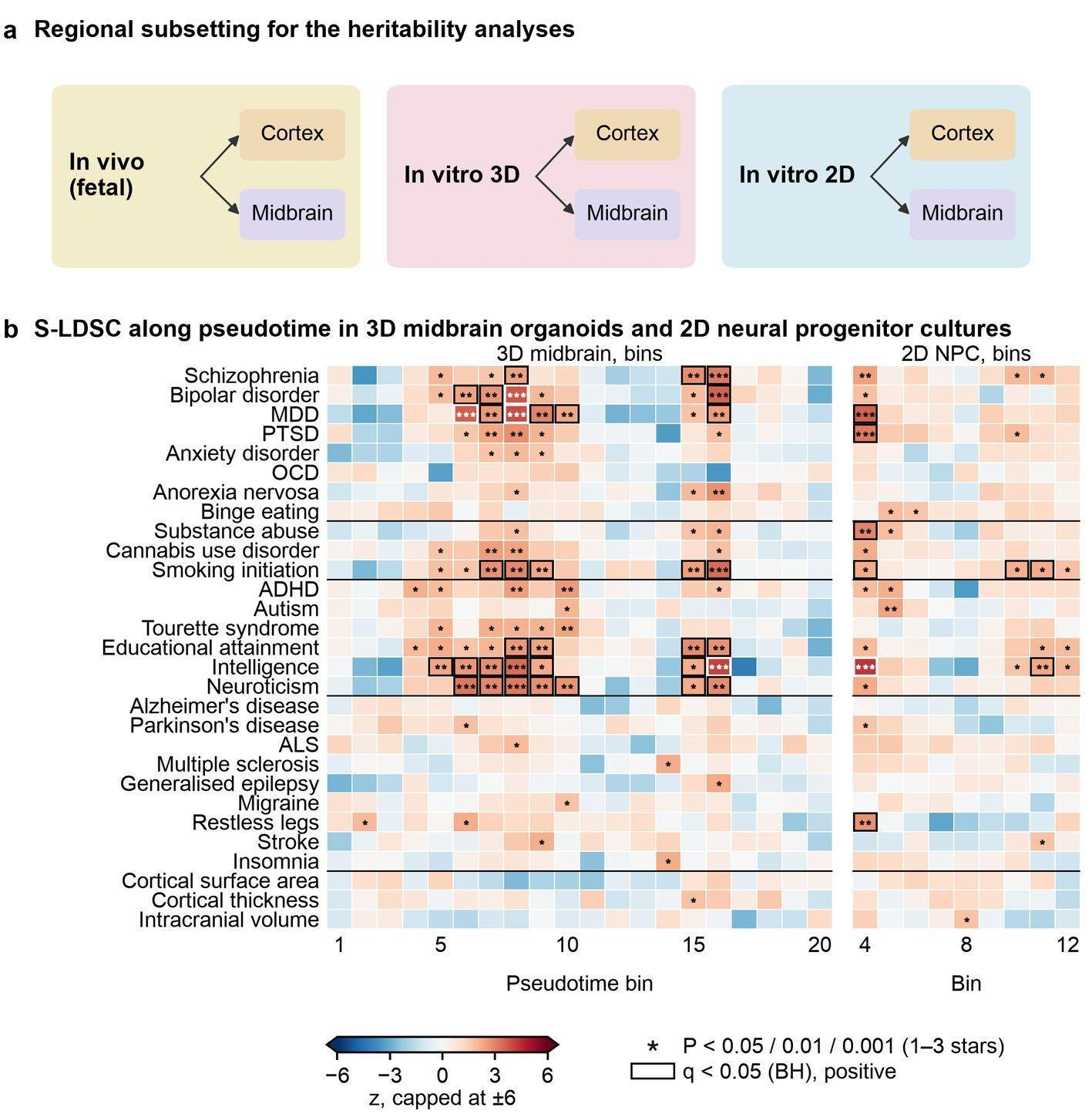

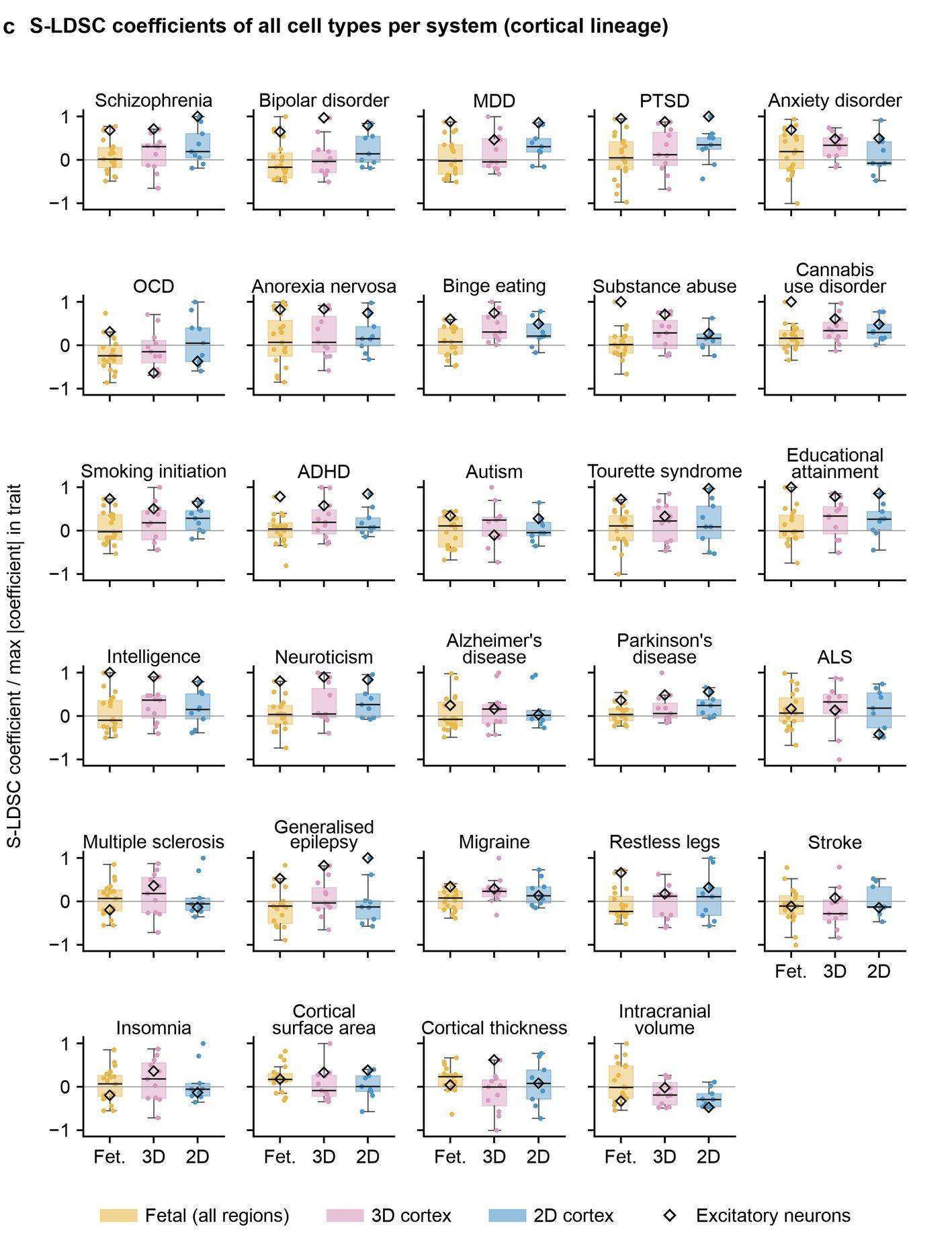

**Supplementary Fig. 11 | S-LDSC across systems: regional subsetting, other pseudotime axes, and coefficient distributions. a,** Regional subsetting for the heritability analyses: fetal tissue, 3D organoids, and 2D cultures were split into cortical and midbrain lineages before the cell type- and pseudotime-resolved analyses. **b,** S-LDSC along pseudotime in 3D midbrain organoids (20 bins) and 2D neural progenitor cultures (bins 4–12), all traits. Colour, S-LDSC coefficient z, capped at ±6; asterisks, uncorrected P < 0.05, < 0.01 and < 0.001; boxes, q < 0.05 (Benjamini–Hochberg within trait and grouping) with a positive effect (white on dark cells). **c,** S-LDSC coefficients of the cortical-lineage cell types of fetal brain (all regions), 3D cortical organoids and 2D cortical cultures for each trait, divided by the largest absolute coefficient within the trait; points, cell types; diamonds, excitatory neurons; boxes, median and interquartile range. Negative controls are not shown in c.

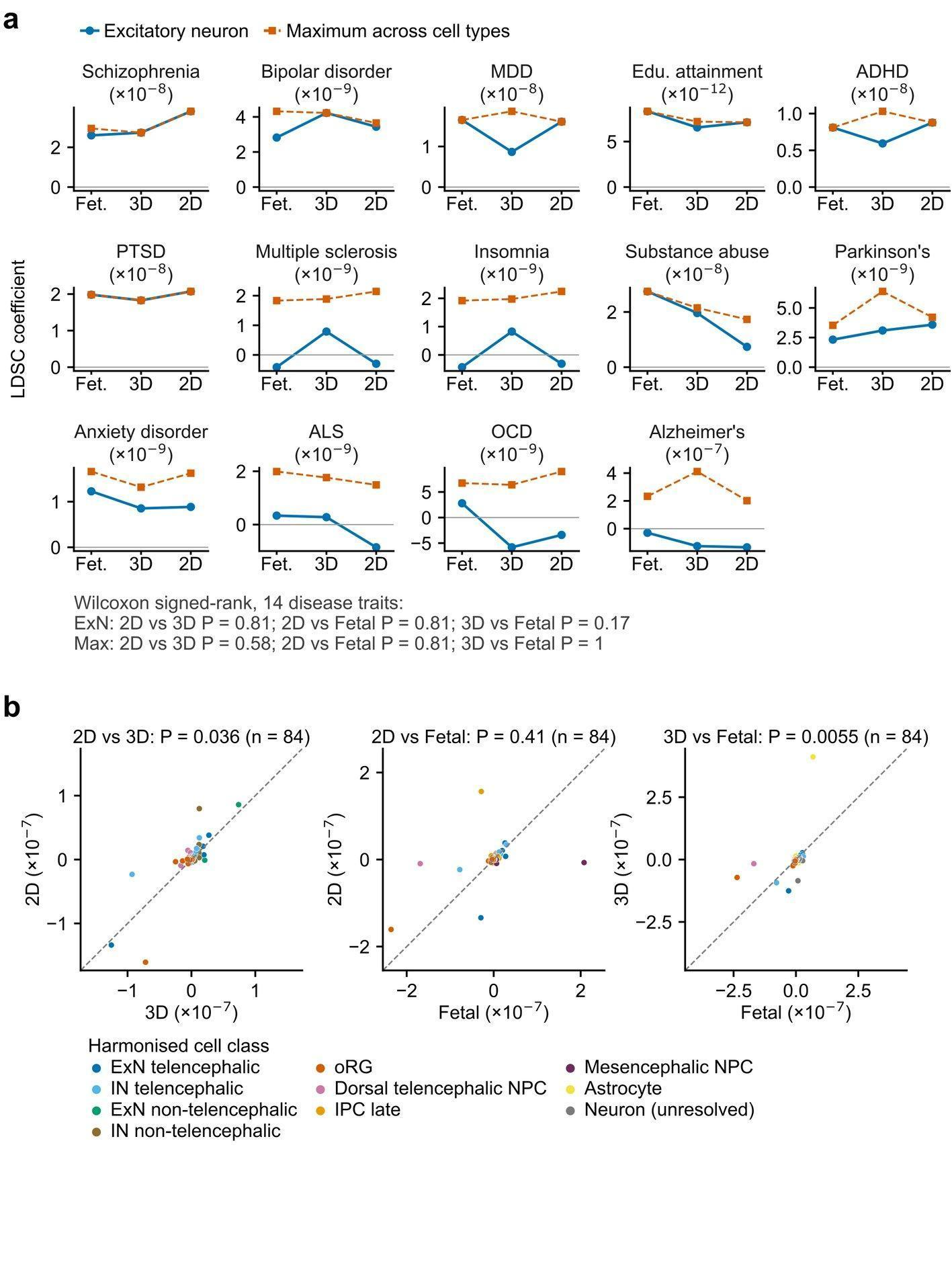

**Supplementary Fig. 12 | Heritability enrichment in 2D, 3D and fetal cells. a,** S-LDSC coefficient of excitatory neurons (blue) and the largest coefficient across cell types (orange) in fetal tissue, 3D organoids and 2D cultures, per trait. Systems were compared with Wilcoxon signed-rank tests paired by trait across the 14 disease traits (P values in the panel; paired t-tests gave the same result). **b,** S-LDSC coefficients of matched cell classes between systems (2D versus 3D, 2D versus fetal, 3D versus fetal); points, cell class × trait pairs (n = 84), coloured by harmonised cell class; P, Wilcoxon signed-rank test.

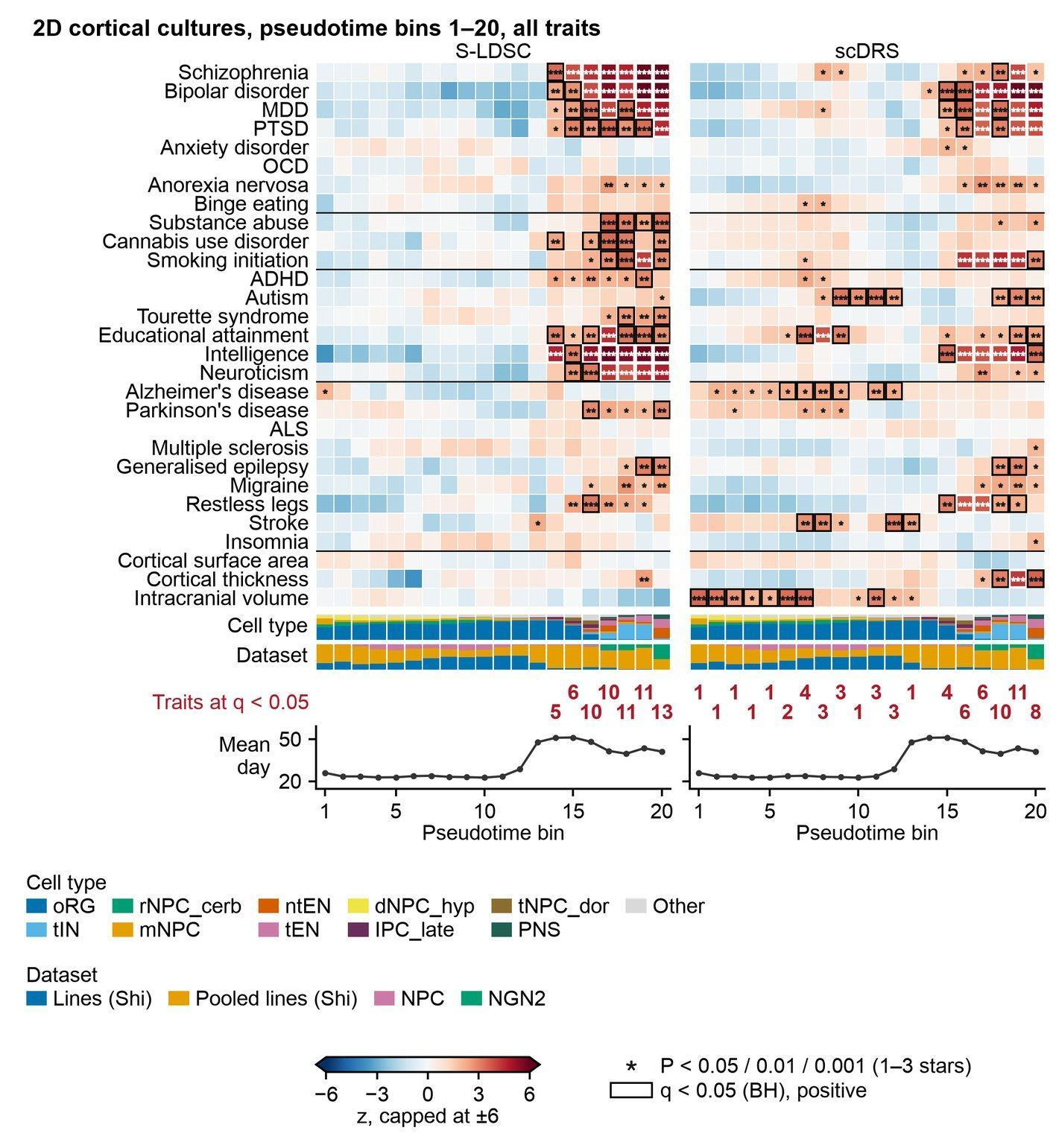

**Supplementary Fig. 13 | S-LDSC and scDRS along pseudotime in 2D cortical cultures, all traits.** 2D cortical cultures (109,160 cells), 20 pseudotime bins of equal size, all GWAS traits grouped by class as in Fig. 4; S-LDSC (left) and scDRS (right). Colour, z-score (S-LDSC coefficient z; scDRS association z), capped at ±6; asterisks, uncorrected P < 0.05, < 0.01 and < 0.001; boxes, q < 0.05 (Benjamini–Hochberg within trait and grouping) with a positive effect (white on dark cells). Below, cell type and dataset composition of each bin, number of traits with q < 0.05 per bin and mean culture day.

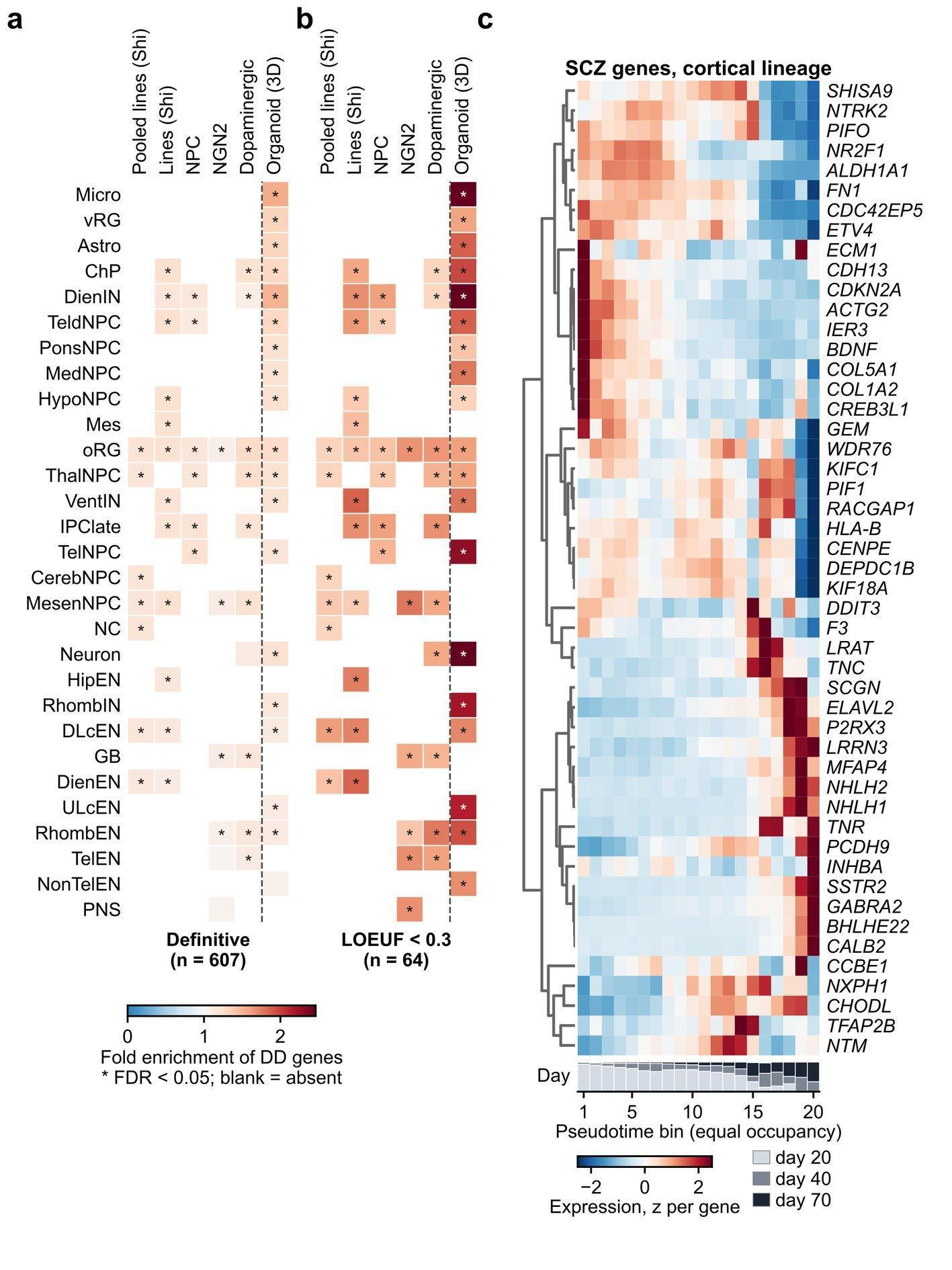

**Supplementary Fig. 14 | Developmental disorder genes and schizophrenia risk genes. a,** Enrichment of definitive Gene2Phenotype developmental disorder genes (607 of the 7,000 atlas genes) among the genes expressed by each cell type, per dataset (colour, fold enrichment; asterisks, FDR < 0.05, one-sided Fisher's exact test, Benjamini–Hochberg across cell types). **b,** As in a, for developmental disorder genes intolerant to loss of function (LOEUF < 0.3, gnomAD v4.1; n = 64). **c,** Expression of 49 MAGMA-prioritised schizophrenia genes along the 2D cortical excitatory lineage (20 bins of equal cell number), z-scored per gene and ordered by hierarchical clustering; strip below, culture day of the cells in each bin.

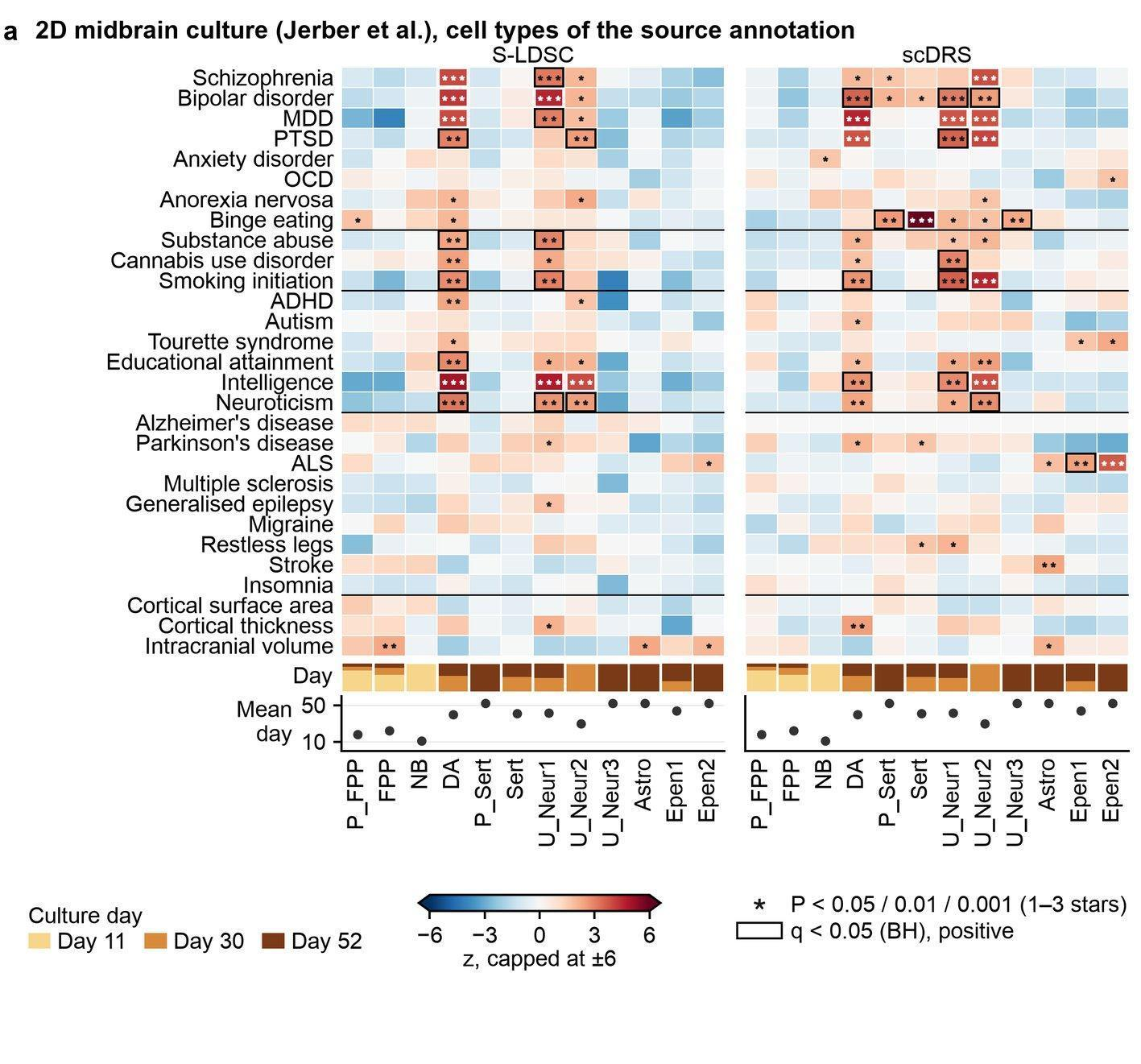

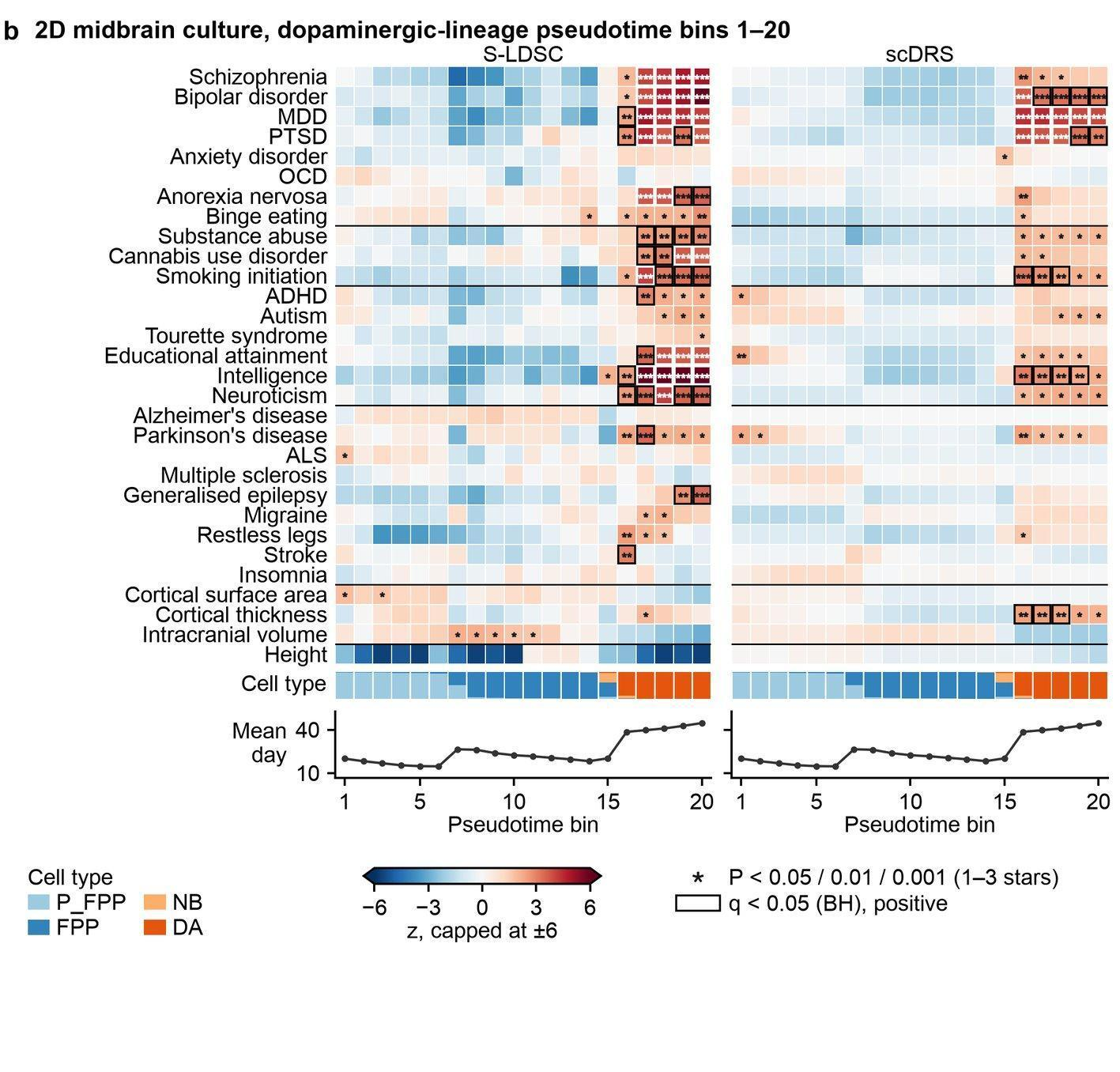

**Supplementary Fig. 15 | S-LDSC and scDRS in the 2D midbrain culture.** 2D midbrain culture of Jerber *et al.* (2021). **a,** S-LDSC and scDRS of the 12 cell types of the source annotation (cells without a published label were not tested); below, culture-day composition and mean culture day of each cell type. **b,** S-LDSC and scDRS along the dopaminergic lineage (378,937 cells: proliferating floor-plate progenitors, floor-plate progenitors, neuroblasts and dopaminergic neurons), 20 bins of equal size, with height as the negative control; below, cell type composition and mean culture day of each bin. Colour, z-score (S-LDSC coefficient z; scDRS association z), capped at ±6; asterisks, uncorrected P < 0.05, < 0.01 and < 0.001; boxes, q < 0.05 (Benjamini–Hochberg within trait and grouping) with a positive effect (white on dark cells). Abbreviations: P_FPP, proliferating floor-plate progenitor; FPP, floor-plate progenitor; NB, neuroblast; DA, dopaminergic neuron; P_Sert, proliferating serotonergic progenitor; Sert, serotonergic neuron; U_Neur1–3, unassigned neurons; Astro, astrocyte; Epen1, Epen2, ependymal cells.

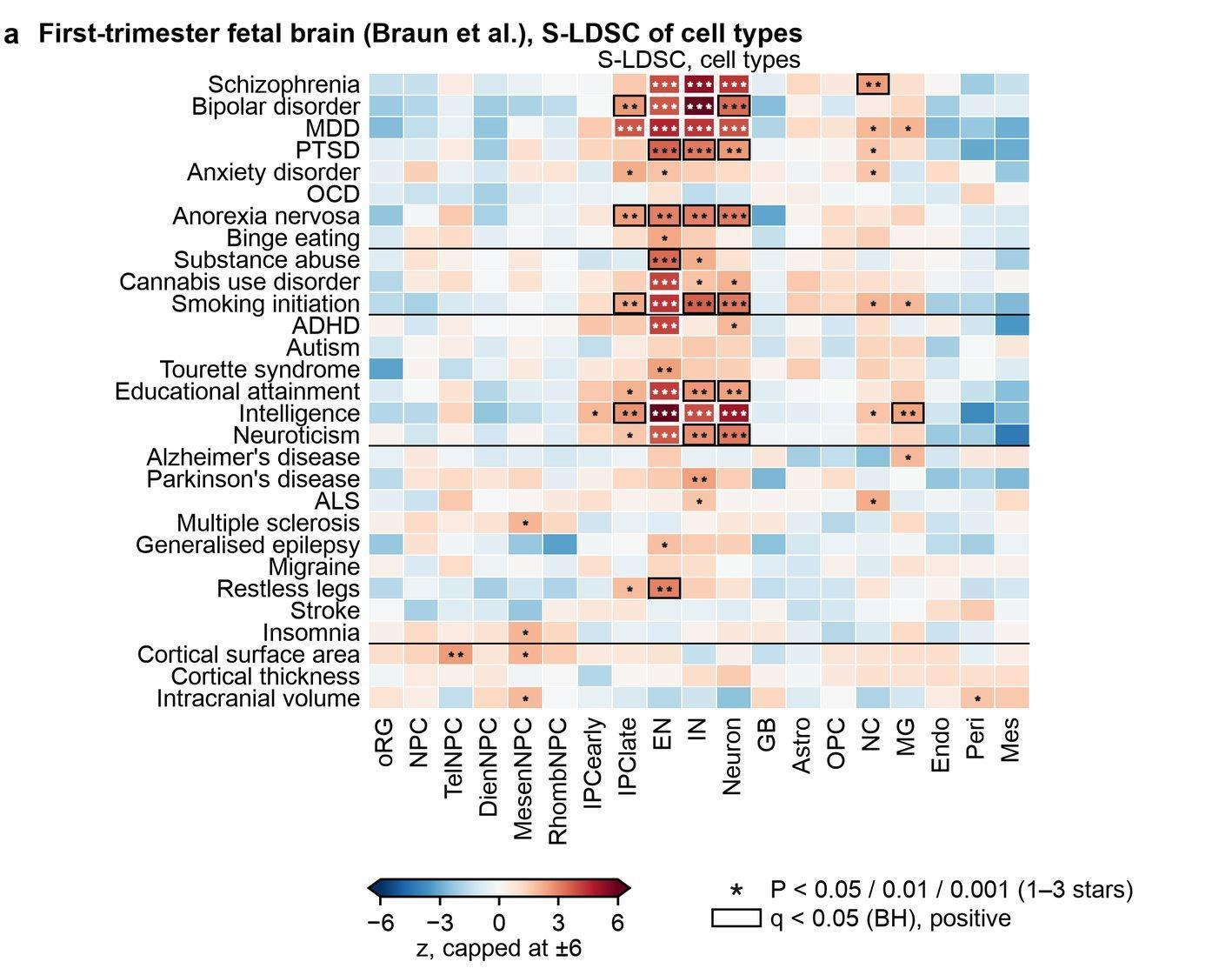

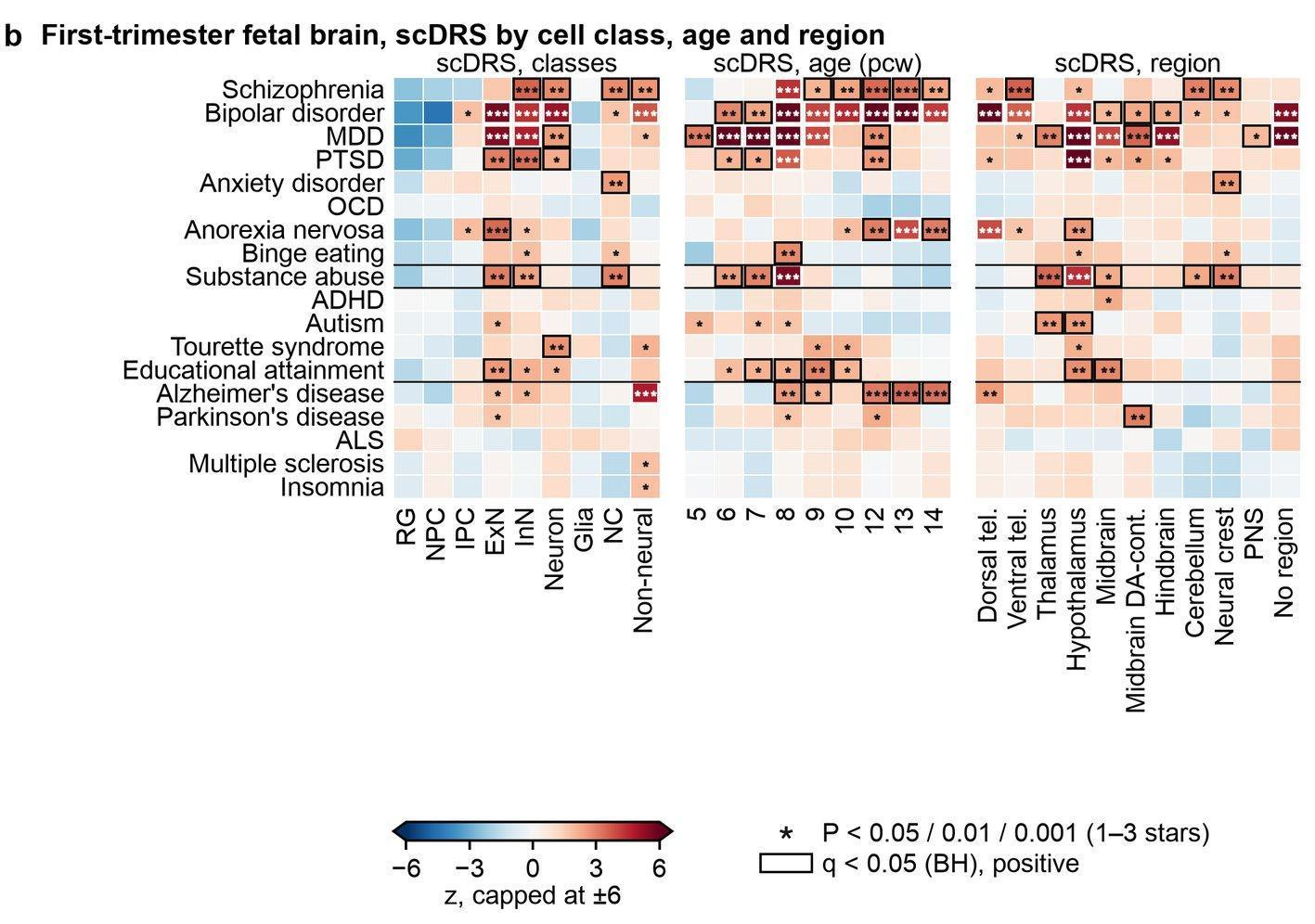

**Supplementary Fig. 16 | S-LDSC and scDRS in the first-trimester fetal brain.** First-trimester fetal brain (Braun *et al.* 2023; 1,658,580 cells). **a,** S-LDSC of fetal cell types, all traits. **b,** scDRS by cell class, age (post-conception weeks) and region, for the traits scored on the fetal reference. Colour, z-score (S-LDSC coefficient z; scDRS association z), capped at ±6; asterisks, uncorrected P < 0.05, < 0.01 and < 0.001; boxes, q < 0.05 (Benjamini–Hochberg within trait and grouping) with a positive effect (white on dark cells). 'Midbrain DA-cont.' is the group of midbrain non-telencephalic excitatory neurons that contains the dopaminergic neurons (5,395 cells, 42% *PITX3*-positive); the fetal reference has no separate dopaminergic label.

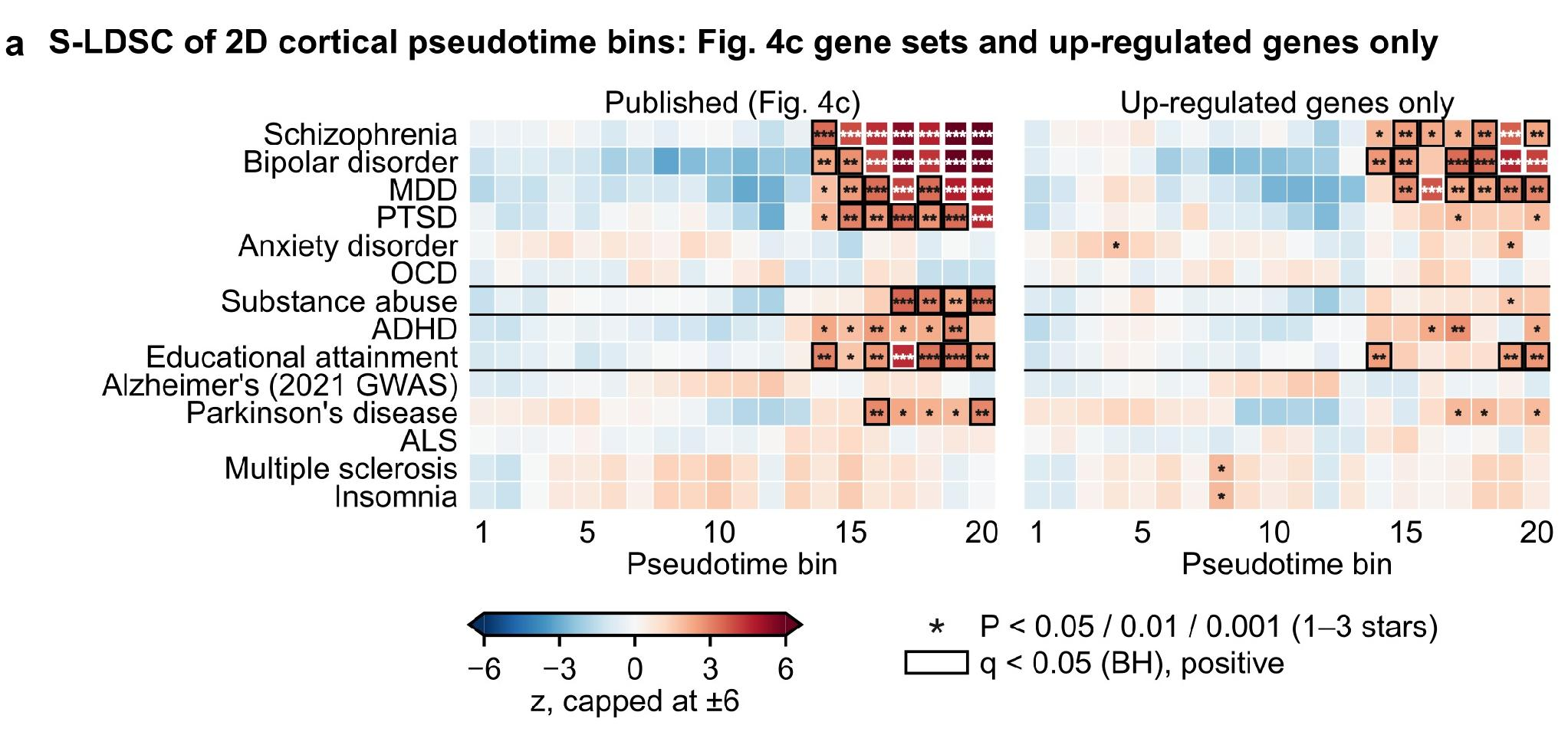

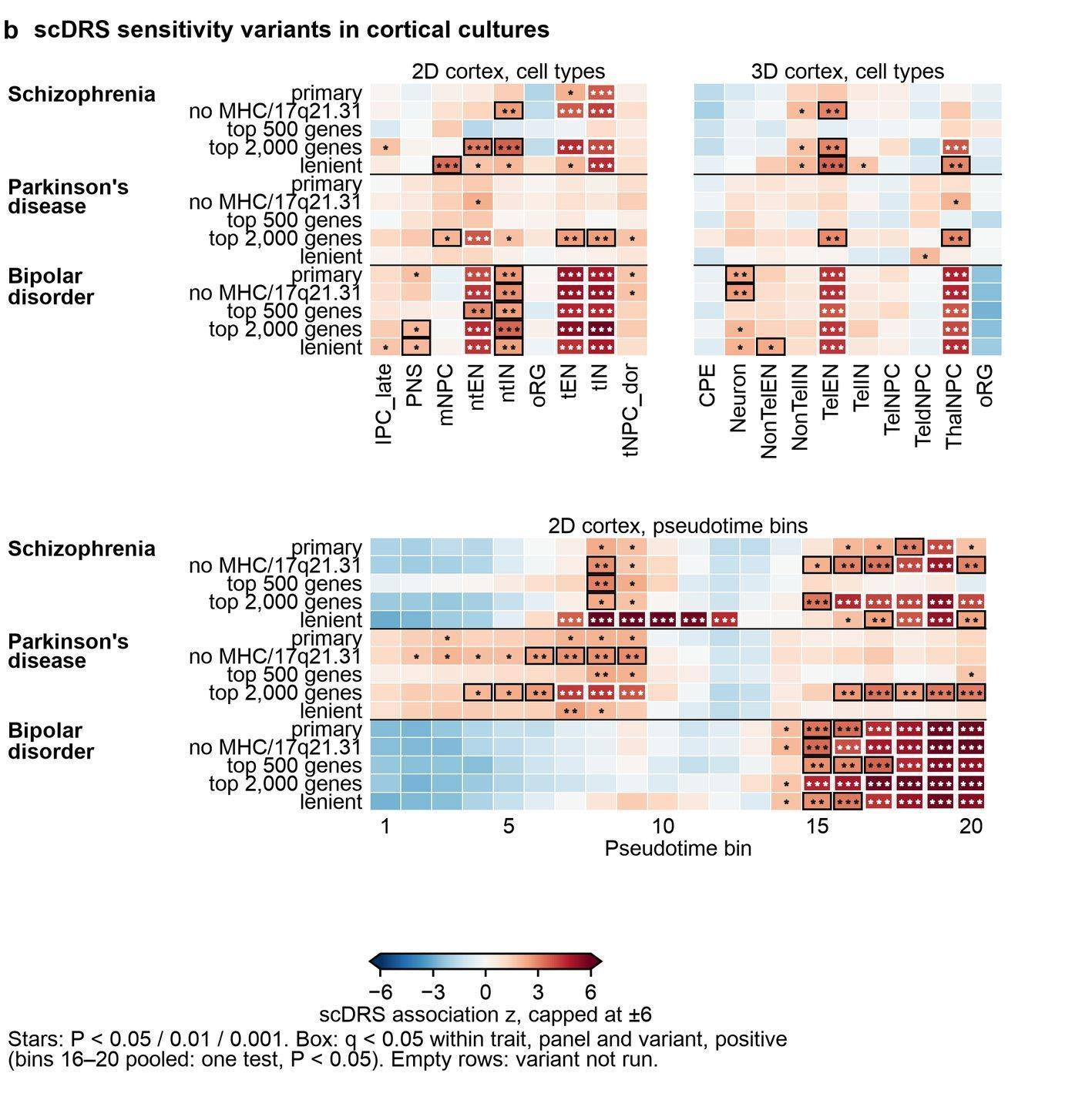

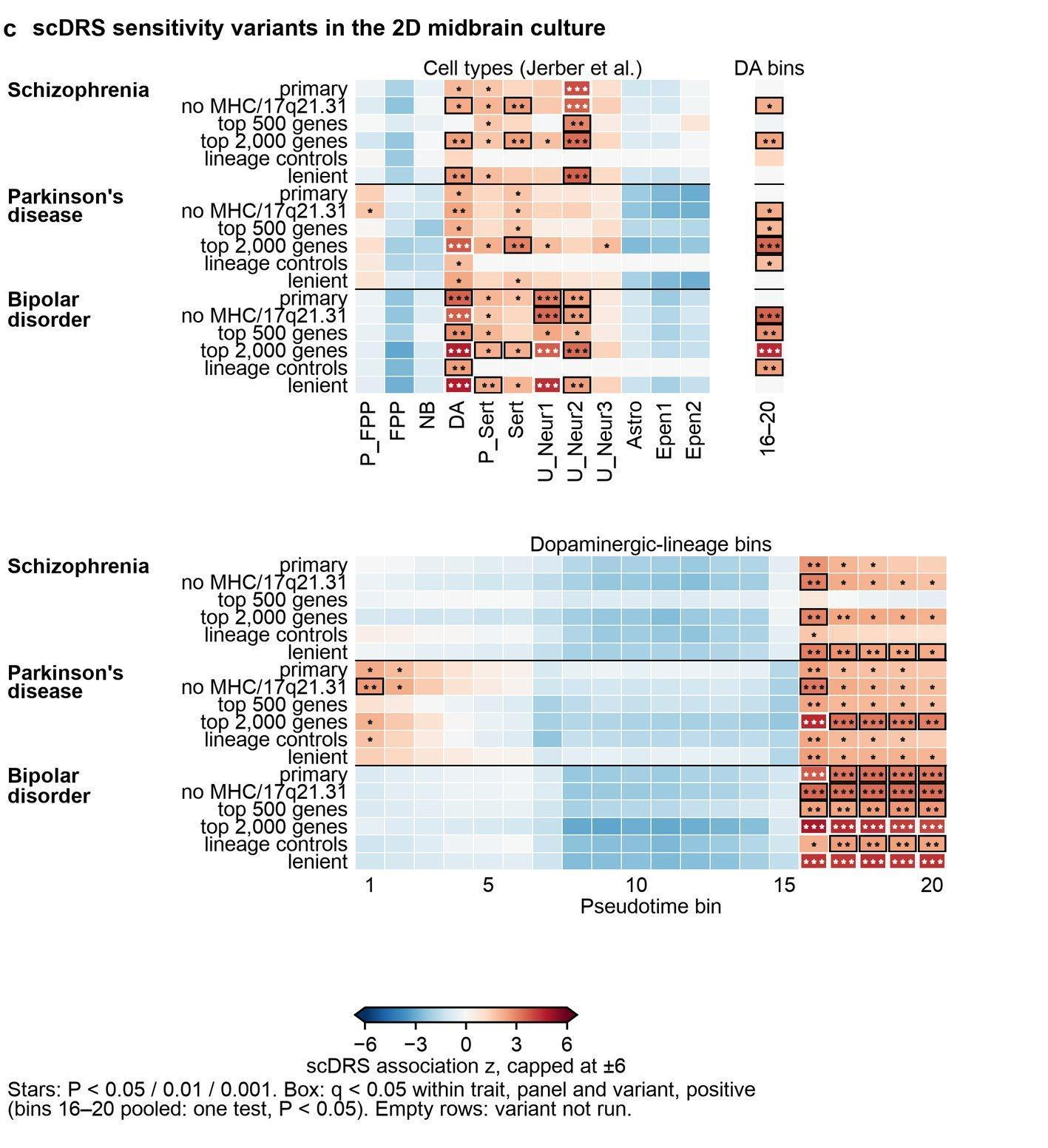

**Supplementary Fig. 17 | Robustness of the heritability results.** **a,** S-LDSC of the 2D cortical pseudotime bins with the bin gene sets of Fig. 4c (top 30% of the genes differentially expressed in each bin, ranked by fold change) and with up-regulated genes only (125–237 genes in bins 17–20, against about 1,300). **b, c,** scDRS sensitivity analyses declared before the run, for schizophrenia, Parkinson's disease and bipolar disorder, in the cortical cultures (b: 2D cell types and bins, 3D cell types) and in the 2D midbrain culture (c: cell types, dopaminergic bins and bins 16–20 pooled): primary analysis; top 1,000 genes without MHC and 17q21.31 genes; top 500 genes; top 2,000 genes; lineage cells only (midbrain); and controls not matched on gene length (lenient). Height was scored in every variant, and a variant was considered in a panel only if height had no significant group there. For the pooled bins (one test per trait), boxes mark uncorrected P < 0.05. Colour, z-score (S-LDSC coefficient z; scDRS association z), capped at ±6; asterisks, uncorrected P < 0.05, < 0.01 and < 0.001; boxes, q < 0.05 (Benjamini–Hochberg within trait and grouping) with a positive effect (white on dark cells).

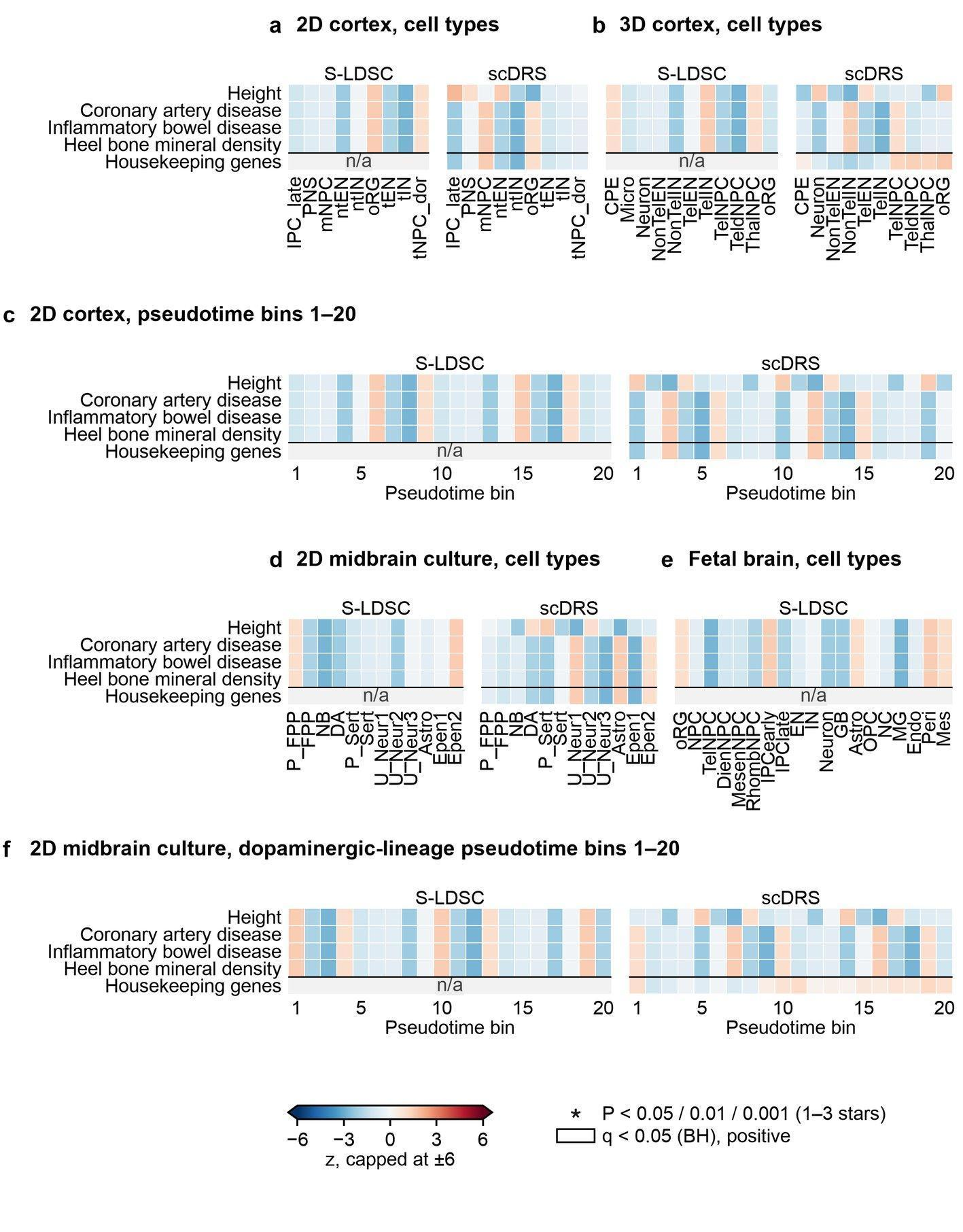

**Supplementary Fig. 18 | Negative controls.** Height, coronary artery disease, inflammatory bowel disease, and heel bone mineral density (GWAS) and 285 housekeeping genes (scDRS only; n/a for S-LDSC), S-LDSC (**left**) and scDRS (**right**) in each panel. **a,** 2D cortical cultures, cell types. **b,** Cortical organoids up to day 80, cell types. **c,** 2D cortical cultures, pseudotime bins 1–20. **d,** 2D midbrain culture, cell types. **e,** Fetal brain, cell types (S-LDSC). **f,** 2D midbrain culture, dopaminergic-lineage bins 1–20. Colour, z-score (S-LDSC coefficient z; scDRS association z), capped at ±6; asterisks, uncorrected P < 0.05, < 0.01 and < 0.001; boxes, q < 0.05 (Benjamini–Hochberg within trait and grouping) with a positive effect (white on dark cells). No negative control was significant by S-LDSC.

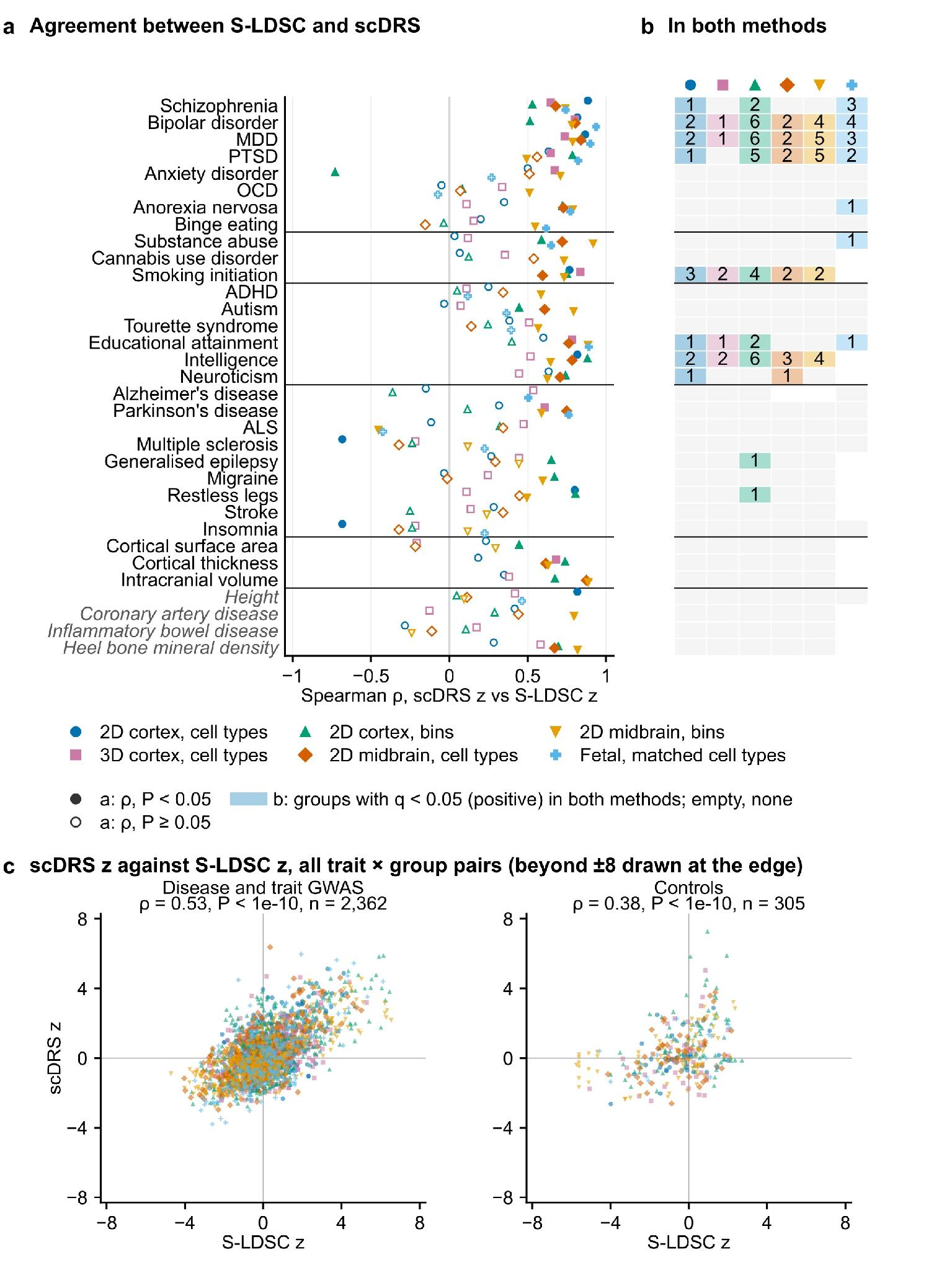

**Supplementary Fig. 19 | Agreement between S-LDSC and scDRS. a,** Spearman correlation between scDRS and S-LDSC z-scores per trait, over the groups tested by both methods, for each system and grouping. **b,** Number of groups significant in both methods (q < 0.05, positive). **c,** scDRS z-score against S-LDSC z-score for all trait × group pairs, disease traits and negative controls separately (disease traits: Spearman ρ = 0.53, 2,362 pairs); values beyond ±8 are drawn at the edge.

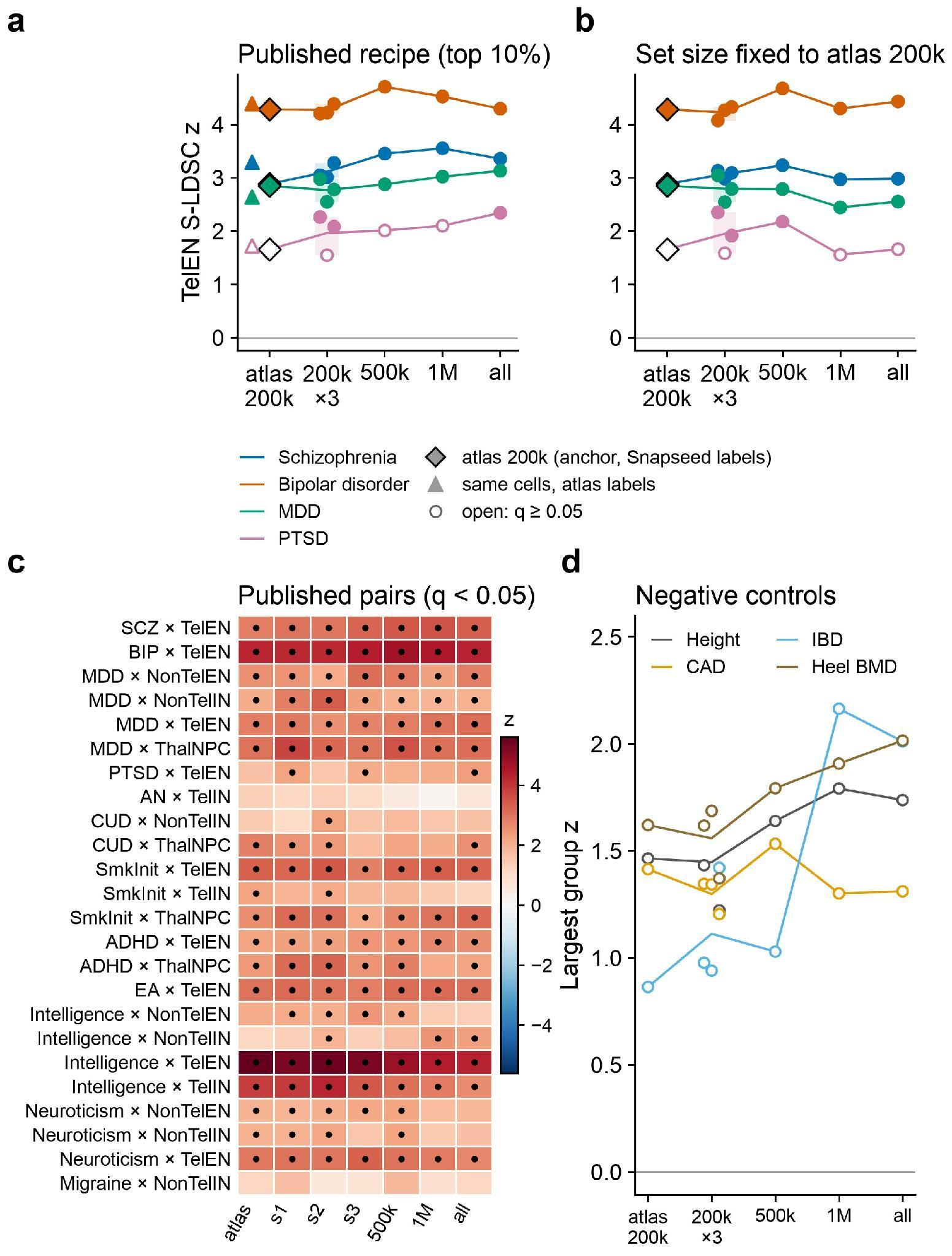

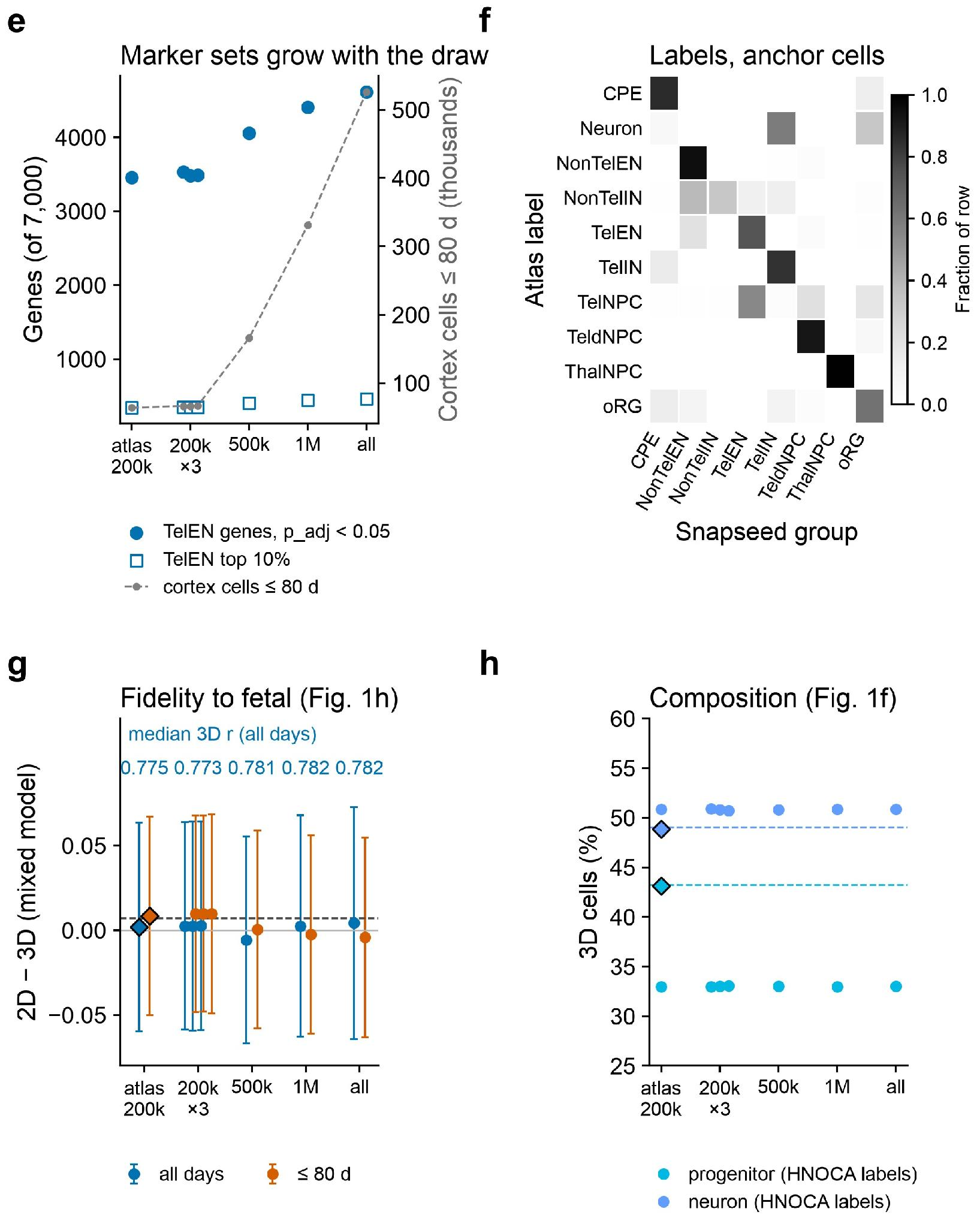

**Supplementary Fig. 20 | S-LDSC results for organoids with larger subsamples.** The 3D cortical organoid analyses use a random subsample of 200,000 cells from the HNOCA collection. New draws from the same pool (cells with integer counts) of 200,000 (three random seeds), 500,000 and 1,000,000 cells, and all 1,586,886 cells, were compared with the atlas subsample (atlas 200k; the 192,752 of its cells that are in the pool). In every draw, cells were labelled with Snapseed; a–f use the cortical cells of 80 days or younger and repeat the S-LDSC analysis of Fig. 4b, and g, h repeat Fig. 1h and Fig. 1f. **a,** S-LDSC coefficient z of telencephalic excitatory neurons (TelEN) for schizophrenia, bipolar disorder, major depressive disorder (MDD) and post-traumatic stress disorder (PTSD) by draw, with marker sets defined as in the published analysis. Diamonds, atlas subsample; triangles, the same cells with the atlas labels; shading, range of the three 200,000-cell draws; filled symbols, q < 0.05 (Benjamini–Hochberg over the 12 cell groups of each trait); open symbols, q ≥ 0.05. **b,** As in a, with the marker set of each cell group fixed to its size in the atlas subsample. **c,** S-LDSC z of the 24 trait and cell group pairs with q < 0.05 in the published analysis (Supplementary Data 6), by draw; dots, q < 0.05. **d,** Negative-control traits (height, coronary artery disease (CAD), inflammatory bowel disease (IBD) and heel bone mineral density (BMD)): largest S-LDSC z over the cell groups in each draw; open circles, q ≥ 0.05. **e,** Number of TelEN marker genes (adjusted P < 0.05, filled circles; open squares; left axis) and number of cortical cells of 80 days or younger (dashed line; right axis) in each draw. **f,** Atlas labels (rows) against Snapseed groups (columns) for the 64,273 cortical cells of the atlas subsample; colour, fraction of each row; rows with at least 100 cells. **g,** Difference in similarity to first-trimester fetal brain between formats (2D − 3D; linear mixed model with dataset as a random effect, as in Fig. 1h) in each draw, with 95% confidence intervals, for all culture days (blue) and for 3D cultures of 80 days or younger (orange); the 2D samples are the same in every draw; diamonds, atlas subsample; dashed line, published difference (0.007, Fig. 1h); grey line, zero; numbers, median Pearson r of the 3D samples (all days). **h,** Percentage of progenitors and neurons among all 3D cells of each draw (as in Fig. 1f) with HNOCA level-1 labels (circles) and, for the atlas subsample, with the atlas labels (diamonds); dashed lines, published percentages (43.3% progenitors, 49.0% neurons).
